# Wingless and Yorkie promote JNK signaling in *Drosophila* tumors with a shared transcriptional signature in human cancers

**DOI:** 10.64898/2026.12.08.772430

**Authors:** Arushi Rai, Amit Singh, Madhuri Kango-Singh

## Abstract

Oncogenic Ras activation cooperates with loss of epithelial polarity regulators to drive aggressive tumors through downstream signaling interactions. Using the Drosophila RasV12,scrib2 neoplastic model and TCGA-human transcriptomic data, we investigated how Wingless (Wg) and Yorkie (Yki) coordinate to promote the pro-tumorigenic arm of JNK signaling. RasV12,scrib2 clones formed aggressively growing tumors with disrupted junctional integrity and showed enhanced Wg-, Yki- and survival-signaling. Downregulating canonical Wg signaling (dominant-negative dTCF), or reducing the Hippo pathway effector Yki (yki/+) in RasV12,scrib2 clones suppressed aggressive tumor growth, Wg signaling, survival, and apoptosis; and reduced expression of invasion-associated JNK target MMP1. To assess synergistic interactions, we simultaneously downregulated yki and Wg signaling in RasV12,scrib2 tumor clones which resulted in reduced survival signaling, and suppression of MMP1 expression suggesting reduced pro-tumorigenic JNK activity. To test if this signaling axis is evolutionarily conserved, we filtered the TCGA dataset for RAS-driven polarity-deficient solid tumors and established a KRASHigh SCRIBLow cohort of colon (COAD) and breast (BRCA) cancer patients for further analyses. These cohorts showed significant alterations in WNT, Hippo, JNK and apoptotic pathways. Studies comparing flies and our patient cohorts identified a 50-gene concordant signature associated with increased proliferation, ECM remodeling and survival; and decreased metabolic and cell-adhesion processes. The synergistic activation of WNT-YAP signaling to switch JNK mediated pro-tumorigenic activity may occur in response to different upstream regulators suggesting a divergent-input conserved-output model. Overall, we show that RAS-driven polarity deficient cancers induce the conserved WNT-YAP signaling axis that promotes pro-tumorigenic JNK-driven proliferation-survival-invasion program to drive aggressive cancers.

**Statement of Significance:** This study reveals a conserved WNT-YAP signaling axis in RAS-driven, polarity-deficient tumors—validated across human colon (COAD) and breast (BRCA) cancer patient cohorts—that rewires JNK activity to drive proliferation, survival, and invasion, highlighting a key human therapeutic target across cancer types.

**Graphical Abstract:** 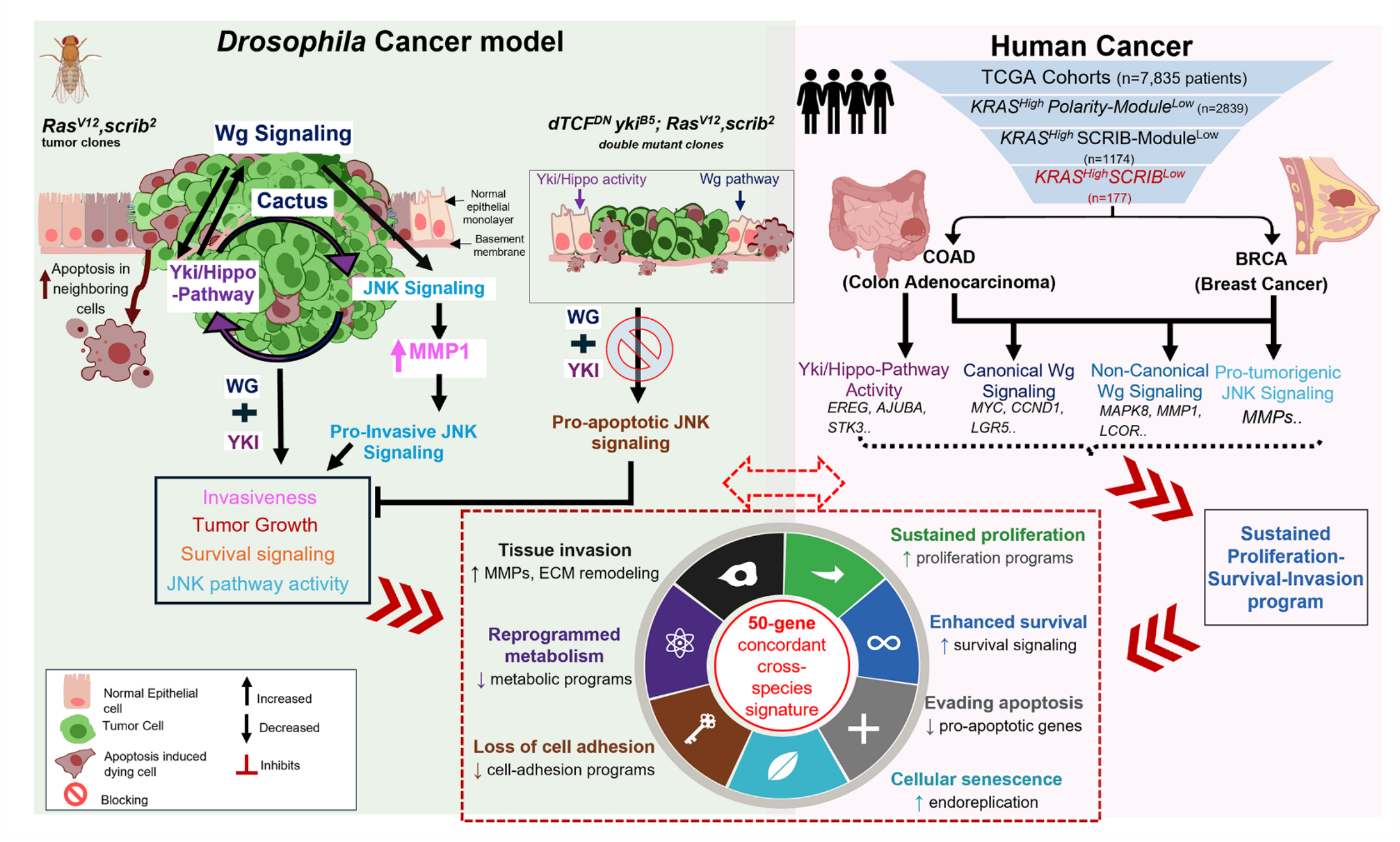

## INTRODUCTION

Cancer is a complex disease driven by genetic and epigenetic factors that enable cells to acquire hallmark capabilities^1^. Invasive and metastatic capabilities develop in rare cell subpopulations, giving rise to intratumoral heterogeneity^2,3^. Consequently, robust genetic models are essential to dissect these tumor-promoting processes. Activating mutations in the *KRAS* oncogene represent the most frequent driver alterations across human malignancies^4,5^. Among these, the *KRAS^G12V^* allele is prominently detected in lethal carcinomas including pancreatic, colorectal, and lung cancers. RAS GTPases function as molecular switches downstream of canonical receptor tyrosine kinase (RTK) pathways like RAS-MAPK, PI3K and RAC-RAL in response to growth factor signaling to drive cell proliferation through Cyclin D1^6,7^. Constitutive RAS stimulate continuous mitogenic signals due to feedback activation of parallel pathways and YAP/TAZ activation leading to DNA damage and replicative stress, loss of checkpoints like *p53* or *ARF*, and increased genomic instability to stimulate aggressive tumor growth^6,7^. Crucially, GTP-bound active RAS signals through diverse downstream effector signaling cascades and cooperates with key oncogenic factors forming interconnected signaling loops that orchestrate disease progression^6,7^. Approaches that identify actionable biomarkers and transcriptomic nodes downstream of RAS activation are essential for defining targetable oncogenic networks. In this context, *Drosophila melanogaster* is a powerful preclinical model for the study of evolutionarily conserved multi-step oncogenic signaling^8,9^.

*Drosophila* epithelial structures (e.g., imaginal discs) model human epithelial tumorigenesis, which accounts for over 80% of malignancies^9,10^. Genetic screens in the *Drosophila* visual system helped establish the core architecture of the conserved Ras/MAPK signaling cascade. Mosaic genetic tools in *Drosophila* allow precise evaluation of clonal dynamics, cell-cell interactions and microenvironment responses *in-vivo*^11^. One such model combines oncogenic *Ras* (UAS-*Ras^G12V^* abbreviated as *Ras^V^*^12^ throughout this manuscript) with loss of basolateral polarity regulating tumor suppressor gene *scribble (scrib^2^ or scrib^j7b3^* throughout this manuscript) using the Mosaic Analysis with Repressible Cell Marker (MARCM)-based mosaic models^12,13^. *Ras^V^*^12^ drives proliferation and inhibits apoptosis^14^, while loss of *scrib* disrupts apical-basal polarity and the epithelial mono-layer structure^15,16^. Further, Scrib encodes a multi-PDZ domain and leucine-rich-repeat containing basolateral protein that is localized to the epithelial septate junctions together with Discs Large (Dlg) and Lethal Giant Larva (Lgl)^16^. The *Ras^V^*^12^*, scrib^2^* MARCM mosaic clones result in aggressive neoplastic tumors that feature hallmarks of cancers including uncontrolled cell proliferation, compromised differentiation potential, degradation of basement membrane that promotes cell migration, invasion and metastasis^12,13,17^. Transcriptomic profiling of these *Drosophila* tumors reveals ectopic expression of key transcription factors like Yki, Ets21c, STAT, AP1, Ftz-F1, Tai, Mef2, and induction of systemic host responses like innate immune activation, and organ wasting (cachexia)^18,19^. The *Ras^V^*^12^*, scrib^2^* model established a core tumor-regulatory network comprising Wingless (Wg, *Drosophila* Wnt homolog), Dronc (*Drosophila* Casp-9 homolog), Jun N-terminal Kinase (JNK in flies and mammals) and Yorkie (Yki, *Drosophila* YAP1/TAZ homolog)^17^. Genetically, Wg acts upstream of Dronc, to trigger a JNK-Yki feed-forward loop that drives tumor growth. Wg is ectopically induced in *Ras^V^*^12^*, scrib^2^* clones, and its suppression significantly reduced tumor burden^17^, however, the underlying mechanisms remain to be fully elucidated.

We hypothesized that Yorkie (Yki) acts as a central regulator of this tumor-promoting network and coordinates pro-survival and invasive growth via regulation of Wg/Wnt and Hippo pathway outputs. We first inhibited canonical Wg in *Ras^V^*^12^*, scrib^2^* tumors using a dominant-negative *Drosophila* ortholog of the mammalian T-Cell Factor (dTCF)^20^. Inhibition of Wg signaling in *dTCF^DN^*; *Ras^V12^, scrib^2^* clones, suppressed overgrowth, Yki reporter activity, survival signaling and caspase activity suggesting that Wg is required for tumorigenesis (Fig. 1-3). We next tested effects of reducing Hippo pathway effector *yki* [either heterozygous (*yki^B5^*/+) or complete loss (*yki^B5^*)] in *Ras^V12^, scrib^2^* clones^21^. Reducing Yki dosage in *yki^B5^*/+; *Ras^V12^, scrib^2^* clones reduced tumor expansion, Wg accumulation, apoptosis, and survival signaling (Fig. 1-3). Next, we simultaneously reduced Wg and Yki activity in *yki^B5^*, *dTCF^DN^*; *Ras^V12^, scrib^2^* clones, and found profoundly reprogrammed tumor growth kinetics, reduced survival (Fig. 4), and impaired invasion as seen by lack of MMP1 induction suggesting pathway interdependency (Fig. 5). Our genetic interaction studies show that Wg and Yki form a positive feedforward signal amplifying loop that promotes tumor growth by accumulation of Wg, Yki and their downstream targets, and the Wg-Yki loop induces pro-tumorigenic JNK signaling through induction of the JNK target gene MMP1. We also assessed the relevance of the WNT-YAP-JNK axis to human cancer by analyzing The Cancer Genome Atlas (TCGA) cohorts^22^ with elevated KRAS and reduced expression of polarity complexes (CRUMBS, PAR or SCRIB) – by comparing *KRAS^High^ Polarity-module^Low^*, or *KRAS^High^ SCRIB-module^Low^* or *KRAS^High^ scrib^Low^* cohorts in solid tumors. The patient tumors showed coordinated upregulation of key pathways including the WNT-YAP-JNK axes. The patient tumors (COAD and BRCA) show increased expression of canonical and non-canonical WNT ligands and downstream transcriptional targets supporting upregulated WNT signaling. In addition, these tumors show increased YAP signaling and higher YAP-responsive transcription together with increased survival signaling and elevated expression of pro-invasive tumor-promoting JNK target genes. Taken together, our findings identify an evolutionarily conserved module where Yki/YAP and Wg/WNT cooperatively drive tumorigenesis through JNK signaling. Our findings expand the current framework of oncogenic programs that may be of interest for exploring combinatorial therapeutic vulnerabilities in RAS-driven human cancers.

**Figure 1:**
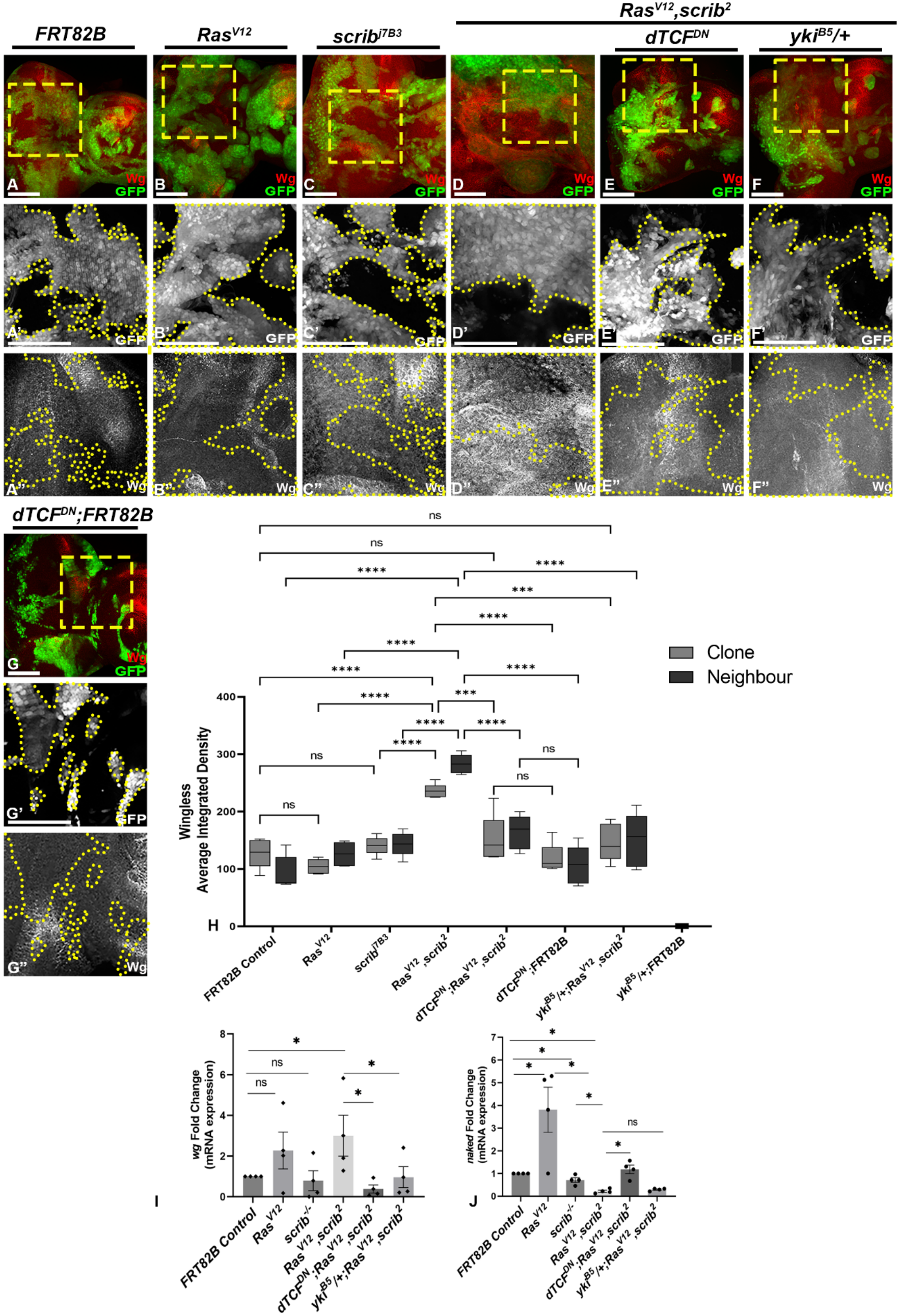
**Wg and Yki regulate Wingless during tumorigenesis**. Confocal scans of representative example of Wg expression (red in A-G, gray in A”-G”) in MARCM clones (GFP, green in A’-G’) from third-instar eye-antennal imaginal discs of (A) *FRT82B* control (Wild-type), (B) *UASRas^V12^*, (C) *FRT82B scrib^j7B3^*, (D) *UASRas^V12^,scrib^2^*, (E) *UASdTCF^DN^; UASRas^V12^,scrib^2^*, (F) *FRT42D yki^B5^/+; UASRas^V12^,scrib^2^* and (G) *UASdTCF^DN^*; *FRT82B*. The yellow box represents the area magnified in the bottom panel. The yellow dotted line in (A’-G’, A”-G”) shows the tumor clone boundary. Scale bar=25µm. (H) Graph shows quantification of average integrated density for Wg measured inside the GFP-domain marked as ‘clone’ and 10 pixels away from the clone boundary marked as ‘neighbor’. For all samples n=5 which indicates five individual discs from which all measurements were done. (I-J) Graphs show qRT-PCR-based quantification of (I) *wingless* mRNA and (J) *naked* mRNA expression for all indicated genotypes (n=4). Asterisks indicate levels of statistical significance: ∗=*p*<0.05, ∗∗=*p*<0.01, and ∗∗∗=*p*<0.001.

**Figure 2:**
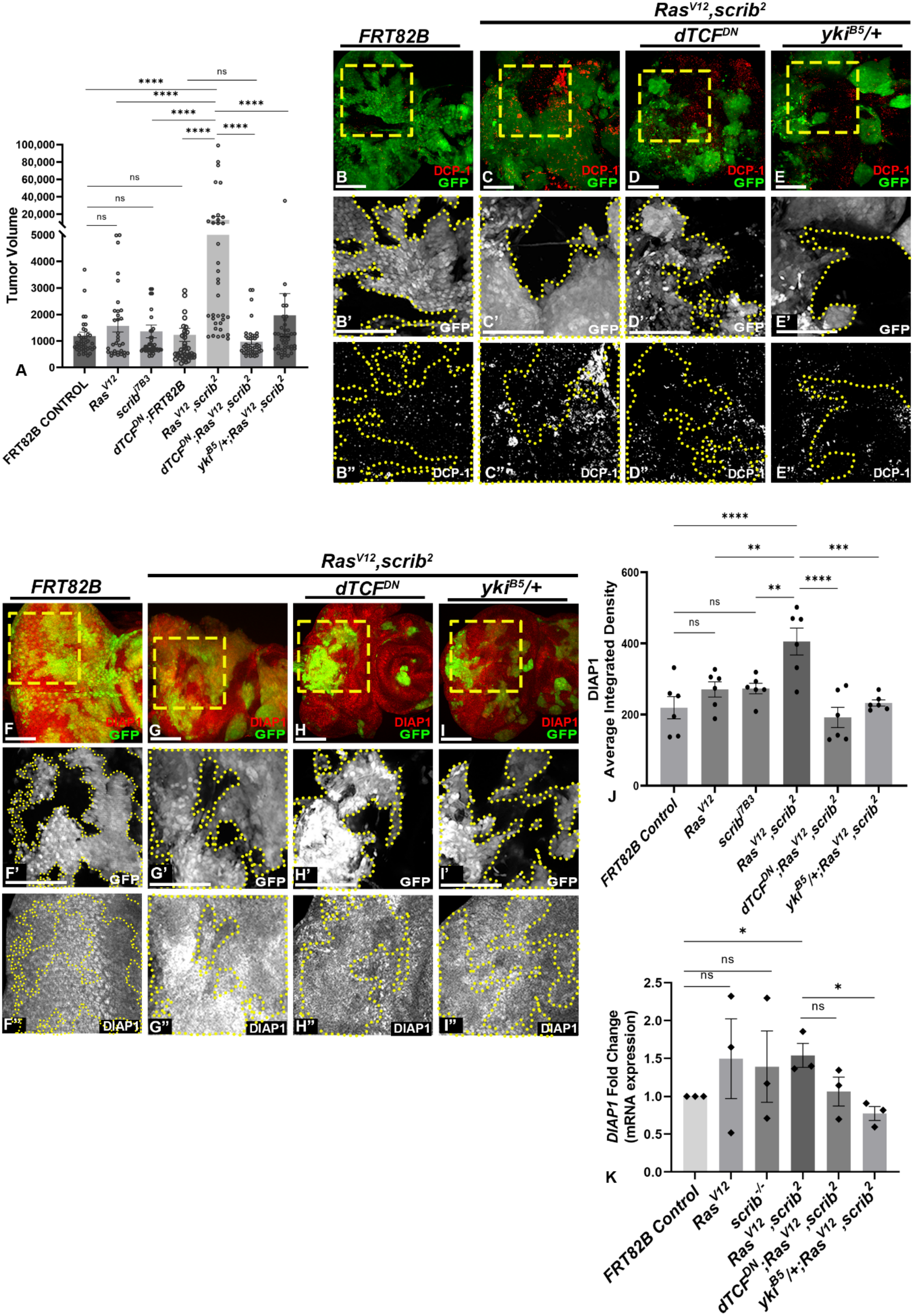
**Survival Signaling is a key driver of tumor growth**. (A) Graph shows quantification of tumor volume comparing all indicated genotypes (n=42). (B-E”) Panels show representative example of DCP-1 expression (red in B-E, gray in B”-E”) in MARCM clones (GFP, green in B’-E’) from third-instar eye-antennal imaginal discs from (B) *FRT82B* control (Wild-type), (C) *UASRas^V12^,scrib^2^*, (D) *UASdTCF^DN^; UASRas^V12^,scrib^2^*, (E) *FRT42D yki^B5^/+; UASRas^V12^,scrib^2^* larvae. (F-I”) Panels show representative example of DIAP1 expression (red in F-I, gray in F”-I”) in MARCM clones (GFP, green in F’-I’) from third-instar eye-antennal imaginal discs dissected from (F) *FRT82B* control (Wild-type), (G) *UASRas^V12^,scrib^2^*, (H) *UASdTCF^DN^; UASRas^V12^,scrib^2^*, and (I) *FRT42D yki^B5^/+; UASRas^V12^,scrib^2^* larvae. Yellow box in (B-E, F-I) represents the area magnified in the bottom panel. The yellow dotted line in (B’-E”, F’-I”) shows the tumor clone boundary. Scale bar=25µm. (J) Graph shows quantification of average integrated density comparing DIAP1 expression in all genotypes (n=5). (K) Graph shows quantification of qRT-PCR based *diap1* m-RNA expression in all genotypes (n=3). Asterisks indicate levels of statistical significance: ∗=*p*<0.05, ∗∗=*p*<0.01, and ∗∗∗=*p*<0.001.

**Figure 3:**
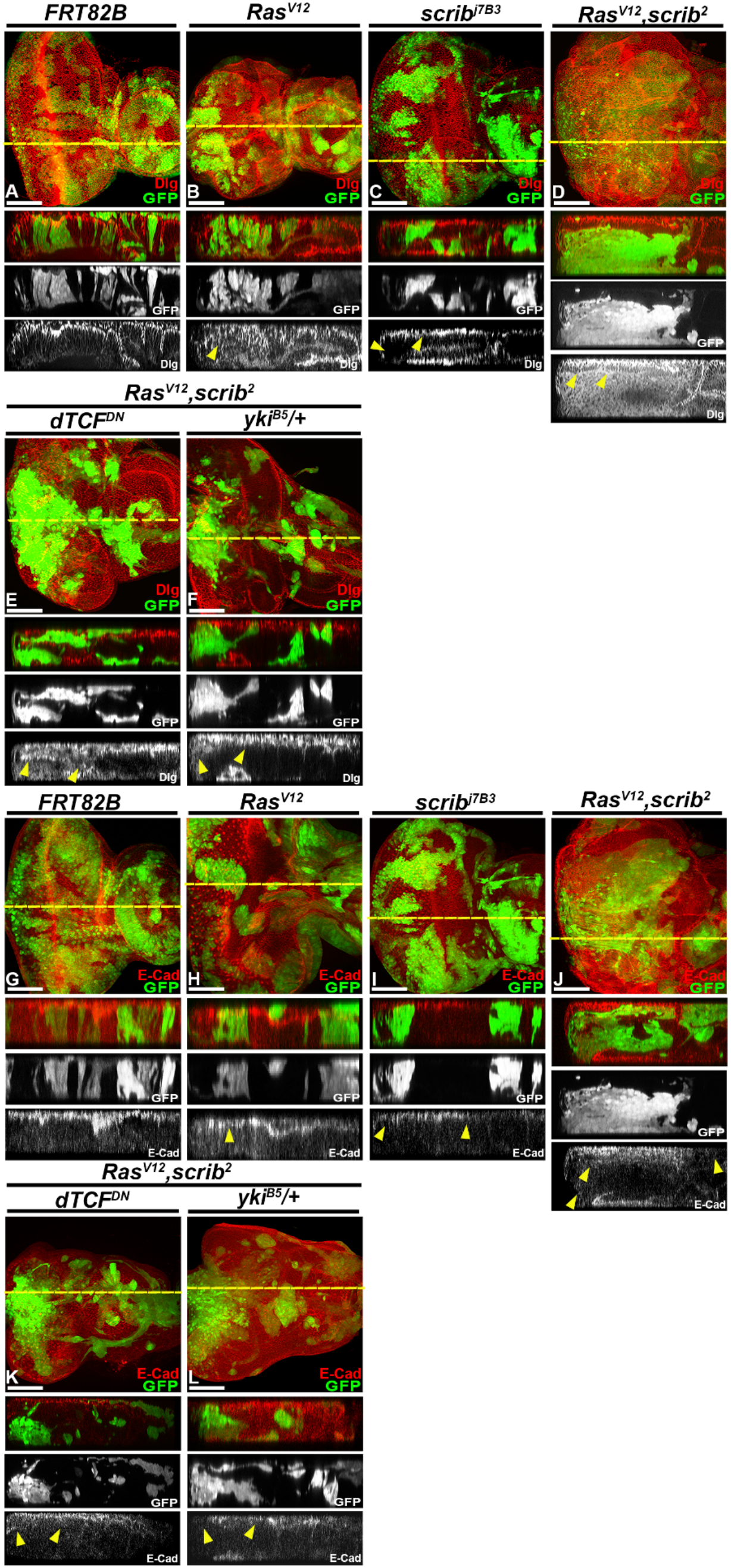
**Loss of Junctional integrity drives Tumor Growth**. Panels show representative example of Dlg expression (red in A-F) to mark basolateral junctions in MARCM clones (GFP, green in A-F) from third-instar eye-antennal imaginal discs of the following genotypes: (A) *FRT82B* control (Wild-type), (B) *UASRas^V12^*, (C) *FRT82B scrib^j7B3^*, (D) *UASRas^V12^,scrib^2^*, (E) *UASdTCF^DN^; UASRas^V12^,scrib^2^*, and (F) *FRT42D yki^B5^/+; UASRas^V12^,scrib^2^*. (G-L) Panels show representative example of E-Cad expression (red in G-L) in MARCM clones (GFP, green in G-L) from third-instar eye-antennal imaginal discs of (G) *FRT82B* control (Wild-type), (H) *UASRas^V12^*, (I) *FRT82B scrib^j7B3^*, (J) *UASRas^V12^,scrib^2^*, (K) *UASdTCF^DN^; UASRas^V12^,scrib^2^*, and (L) *FRT42D yki^B5^/+; UASRas^V12^,scrib^2^*. The yellow dashed line in A-F, G-L shows the area of X-Z projection of the disc shown in the bottom panels (magnified). Scale bar=25µm. Asterisks indicate levels of statistical significance: ∗=*p*<0.05, ∗∗=*p*<0.01, and ∗∗∗=*p*<0.001.

**Figure 4:**
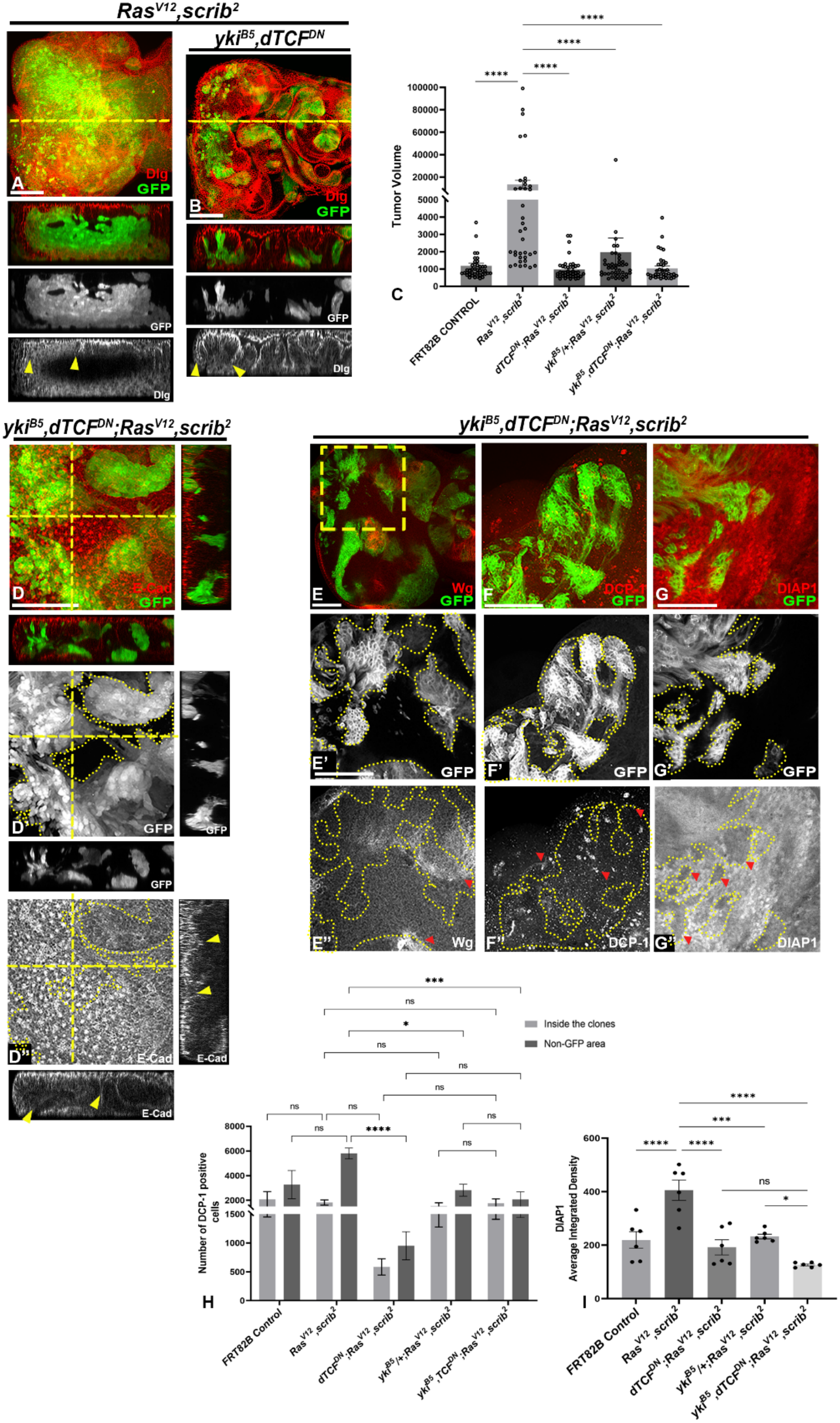
**Simultaneous blockade of Wg and *yki* reprograms tumor growth kinetics**. Panels show representative example of MARCM clones (GFP, green in A-B, gray in A’, B’) in third-instar eye-antennal imaginal discs stained for Dlg expression (red in A, B) from (A) *UASRas^V12^,scrib^2^* and (B) *FRT42D yki^B5^*, *UASdTCF^DN^*; *UASRas^V12^,scrib^2^*. (C) Graph shows quantification of tumor volume comparing the growth of all the genotypes (n= 42). (D-G) Panels show third-instar eye-antennal imaginal discs with *FRT42D yki^B5^*, *UASdTCF^DN^*; *UASRas^V12^,scrib^2^* MARCM clones (GFP, green in D’-F’) showing expression of E-Cad (red in D, gray in D”), Wg (red in E, gray in E”), DCP-1 (red in F, gray in F”), and DIAP1 (red in G, gray in G”). The yellow dotted line in (D’-G’, D”-G”) shows the tumor clone boundary. Yellow box in (E) represents the area magnified in the bottom panel. Scale bar=25µm. (H-I) Graphs shows quantification of (H) number of DCP-1 positive cells and (I) average integrated density of DIAP1 expression in all genotypes. n=5, which represents five individual imaginal discs used for quantifying the number of DCP-1 positive cells or DIAP1 expression. Asterisks indicate levels of statistical significance: ∗=*p*<0.05, ∗∗=*p*<0.01, and ∗∗∗=*p*<0.001.

**Figure 5:**
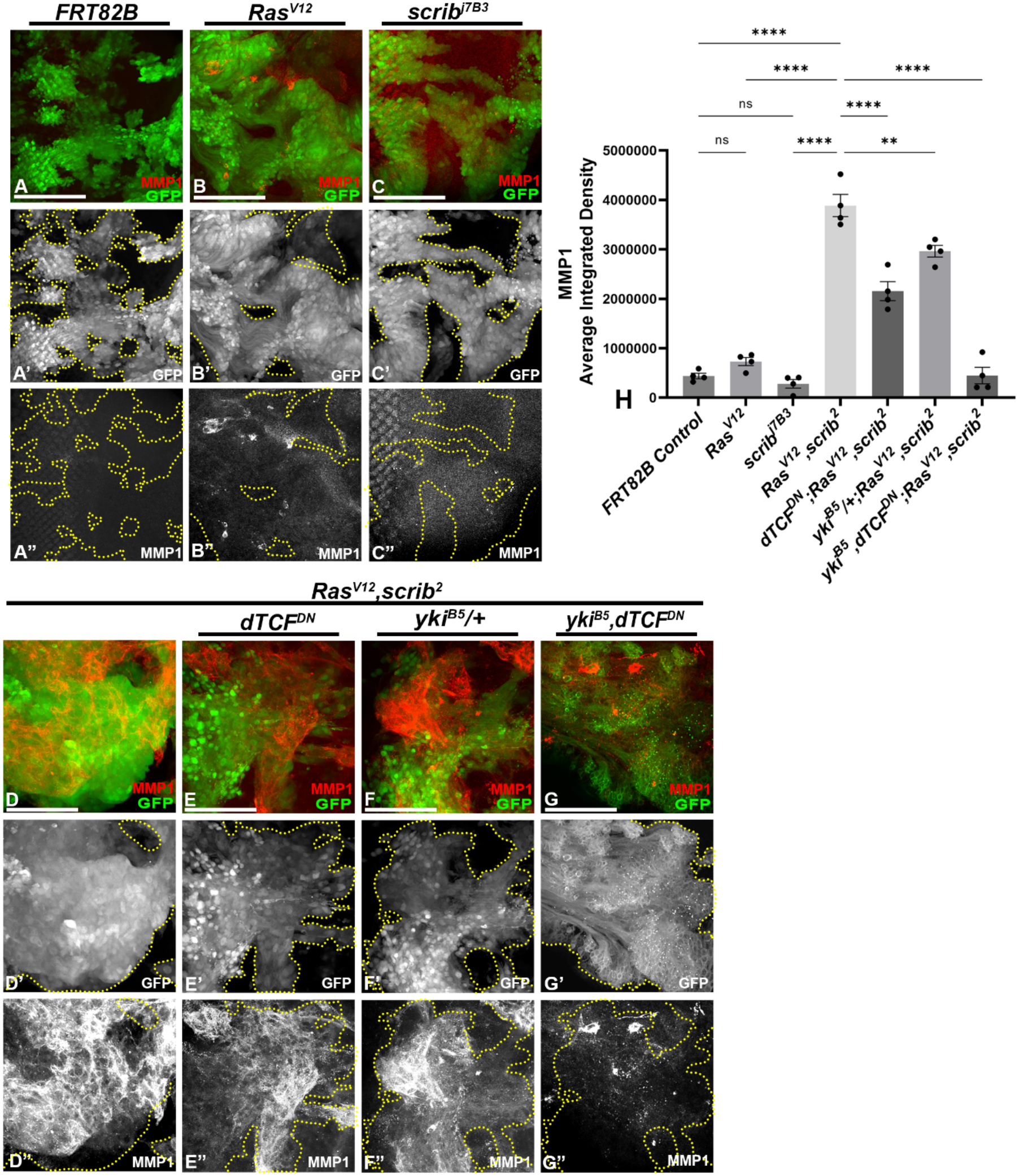
**Simultaneous loss of Wg and *yki* significantly suppress JNK signaling activity**. Panels show representative images of third-instar eye-antennal imaginal discs showing MMP1 expression (red in A-G, gray in A”-G”) in MARCM clones (GFP, green in A’-G’) from (A) *FRT82B* control (Wild-type), (B) *UASRas^V12^*, (C) *FRT82B scrib^j7B3^*, (D) *UASRas^V12^,scrib^2^*, (E) *UASdTCF^DN^; UASRas^V12^,scrib^2^* (F) *yki^B5^/+; UASRas^V12^,scrib^2^*, and (G) *FRT42D yki^B5^*, *UASdTCF^DN^*; *UASRas^V12^,scrib^2^* larvae. The yellow dotted line in (A’-G’, A”-G”) shows the tumor clone boundary. Yellow dashed line shows the area of Y-Z projection of disc shown in the adjacent panel (magnified). Scale bar=25µm. (H) Graph shows quantification of average integrated density of MMP1 expression in all genotypes. Asterisks indicate levels of statistical significance: ∗=*p*<0.05, ∗∗=*p*<0.01, and ∗∗∗=*p*<0.001.

## Results

### Wg and Yki act cooperatively to promote tumor growth

First, we expressed dominant-negative TCF (*UAS-panTCF^DN^*) in *Ras^V12^, scrib^2^* MARCM clones (GFP-positive) to test effects of blocking canonical Wg pathway, and evaluated Wg expression levels (Fig. 1). Since Wg is a secreted ligand, we quantified its non-cell autonomous spread into neighboring cells (marked ‘neighbor’ in Fig. 1H). Compared to wild-type (Fig. 1A, A”), Wg expression is not significantly altered in *Ras^V12^* (Fig. 1B, B”) or *scrib^j7B3^* clones (Fig. 1C, C”), and is strongly induced in *Ras^V12^, scrib^2^* clones (Fig. 1D, D”, quantified as ‘clone’ in H). Expression of *dTCF^DN^* in wild-type clones *(dTCF^DN^; FRT82B)* suppressed endogenous Wg expression (Fig. 1G, G”). In *dTCF^DN^, Ras^V12^, scrib^2^* clones, ectopic Wg expression is significantly reduced inside (Fig. 1E, E”, H), and around the clones (Fig. 1H). Since *wg* is a target of the Hippo pathway^17,23^, we tested if Wg and Yki act cooperatively by reducing one copy of *yki in Ras^V12^, scrib^2^* (*yki^B5^/+; Ras^V12^, scrib^2^*) clones. *yki^B5^/+* heterozygosity significantly reduced ectopic Wg levels inside and around the *yki^B5^/+; Ras^V12^, scrib^2^* clones (Fig. 1F, F”, H). Taken together, these data suggest that blocking the Wg pathway (Fig. 1E) or heterozygosity of *yki* (Fig. 1F) cause significant reduction in ectopic induction of Wg in *Ras^V12^, scrib^2^* clones. Consistently, in *Ras^V12^, scrib^2^* mRNA levels of Wg pathway targets like *wg* were upregulated 3-fold (Fig. 1I), whereas, expression of *naked (nkd)*, a negative regulator of Wg pathway was significantly downregulated (Fig. 1J). Expression of *dTCF^DN^* (Fig. 1I) or *yki^B5^/+* heterozygosity (Fig. 1I) in *Ras^V12^, scrib^2^* reduced expression of *wg* to wild-type levels, whereas *nkd* expression is induced significantly when *dTCF^DN^* is expressed in *Ras^V12^, scrib^2^* clones (Fig. 1J). Taken together, these data demonstrate that Yki is required for the elevated *wg* expression and Wg mediated signaling, suggesting that Yki and Wg act cooperatively. Next, comparison of 3-D clone volume from controls and experimental samples (quantified in Fig. 2A) confirmed that *dTCF^DN^, Ras^V12^, scrib^2^* or *yki^B5^/+; Ras^V12^, scrib^2^* clones showed significant reduction in overall tumor volume compared to the aggressive overgrowth of *Ras^V12^, scrib^2^* clones (Fig. 2A). Overall, these data demonstrate that both downregulation of Wg and heterozygosity for Yki reduce *wg* expression, and it correlates with reduced tumor volume.

### Survival signaling is a key driver of tumor growth

The reduction in tumor volume could be due to differences in apoptosis, intrinsic proliferative heterogeneity or survival in clonal populations. Cell death analyses using *Drosophila* Caspase 1 (DCP1) (Fig. 2B-E), showed that compared to wild-type (Fig. 2B) or *Ras^V12^* (Fig. S1A), or *scrib^j7b3^* (Fig. S1B) controls, elevated apoptosis occurs around the *Ras^V12^, scrib^2^* clones (Fig. 2C, quantified in S1C). The expression of *dTCF^DN^* (Fig. 2D, S1C) or *yki^B5^/+* heterozygosity (Fig. 2E, S1C) in *Ras^V12^, scrib^2^* reduced apoptosis both inside and around the clones (Fig. S1C), suggesting that the reduced tumor volume was not simply due to increased cell death upon Wg or Yki inhibition. We monitored mitotic activity using phospho-histone H3 (PH3) expression to test if the *dTCF^DN^, Ras^V12^, scrib^2^* or *yki^B5^/+; Ras^V12^, scrib^2^* tumor clones are slow-growing (Fig. S2). Mitotic counts inside the clone i.e., cell-autonomous and around the clone i.e., non-autonomous were measured (Fig. S2G). Compared to wild-type (Fig. S2A, A”, S2G), mitotic counts are significantly increased in *Ras^V12^* (Fig. S2B, B”; S2G), and significantly decreased in *scrib^j7B3^* (Fig. S2C, C”; S2G). *Ras^V12^, scrib^2^* mutant clones show reduced mitotic counts (Fig. S2D, D”; S2G). This is likely due to polyploid giant cells generated by endoreplication^24,25^. Mitotic counts are significantly reduced below the wild-type controls (Fig. S2A, S2G) inside *dTCF^DN^, Ras^V12^, scrib^2^* (Fig. S2E, E” S2G) and *yki^B5^/+; Ras^V12^, scrib^2^* clones (Fig. S2F, F”, S2G) and are comparable to *Ras^V12^, scrib^2^* (Fig. S2G). Overall, these data suggest that Wg and Yki regulate changes in tumor proliferation.

Next, we monitored survival signaling by comparing the expression of *Drosophila* Inhibitor of Apoptosis Protein 1 (DIAP1), a central gatekeeper for cell survival which binds to caspases and prevents their inappropriate activation^26–28^. Compared to wild-type (Fig. 2F, F”, 2J), *Ras^V12^* (Fig. S1D, D”, Fig. 2J), and *scrib^j7B3^* clones (Fig. S1E, E”, 2J), DIAP1 levels are significantly elevated in *Ras^V12^, scrib^2^* clones (Fig 2G, 2G”, 2J) suggesting increased survival signaling. However, DIAP1 levels were significantly reduced in *dTCF^DN^, Ras^V12^, scrib^2^* (Fig 2H, H”, 2J), and *yki^B5^/+; Ras^V12^, scrib^2^* clones (Fig 2I, 2I”, 2J). These data suggest that DIAP1 protects tumor clones from elimination and promotes their survival and growth. Given that *diap1* is also a transcriptional target of the Hippo pathway^21^, we tested *diap1* expression using qRT-PCR (Fig. 2K). qRT-PCR confirmed that compared to wild-type controls, *Ras^V12^* or *scrib^-^*, *diap1* transcription is significantly induced in *Ras^V12^*, *scrib^2^* (Fig. 2K) but reduced close to wild-type levels in *dTCF^DN^, Ras^V12^, scrib^2^* (Fig. 2K). Interestingly, *diap1* expression is also significantly downregulated in *yki^B5^/+; Ras^V12^, scrib^2^* (Fig. 2K). Thus, reduction in *diap1* levels coincides with increased apoptosis and reduced mitotic counts suggesting that survival signaling is a key driver of tumor growth. Taken together, these results suggest that Wg signaling and Yki cooperate to maintain elevated DIAP1 in tumors, and that attenuation of either pathway individually limits tumor expansion.

### Loss of junctional integrity is driven by Scribble, independent of Wg or Yki

In *Drosophila* imaginal discs, the apical adherence junctions and basal septate junctions are responsible for maintaining the disc epithelial organization^29,30^. We evaluated epithelial architecture and integrity of septate junctions using anti-Discs large (Dlg) antibody^31^ and comparing orthogonal X-Z and Y-Z sections of GFP-labelled clones (Fig. 3, Fig. S3). Wild-type (Fig. 3A, Fig. S3A), *Ras^V^*^12^ (Fig. 3B, Fig. S3B), and *scrib^j7B3^* (Fig. 3C, Fig. S3C) clones are small and within the disc epithelial monolayer and Dlg expression is restricted to basolateral membrane (Fig. 3A-C). However, *Ras^V12^, scrib^2^* clones exhibited Dlg mislocalization together with apical extrusion, neoplastic transformation and multi-layering (Fig. 3D, Fig. S3D). The *dTCF^DN^, Ras^V12^, scrib^2^* (Fig. 3E, Fig. S3E) or *yki^B5^/+; Ras^V12^, scrib^2^* (Fig. 3F, Fig. S3F) clones show Dlg mislocalization in the reduced tumor clones. Taken together, downregulation of Wg or Yki signaling significantly affects tumor growth, but not the junctional disruption of *Ras^V12^ scrib^2^* tumors.

To assess apical adherens junctions, we performed E-Cadherin (E-Cad) and Armadillo (β-catenin) immunostaining (Fig. 3, S4). Compared to apical adherens junction-specific expression in wild-type (Fig. 3G) or *Ras^V12^* (Fig. 3H), E-Cad is mislocalized in *scrib^j7b3^* clones (Fig. 3I) due to loss of adherens junction integrity. *Ras^V12^, scrib^2^* (Fig. 3J), *dTCF^DN^, Ras^V12^, scrib^2^* (Fig. 3K) and *yki^B5^/+; Ras^V12^, scrib^2^* clones (Fig. 3L) show mislocalization and downregulation of E-Cad suggesting that Wg or *yki* inhibition in *Ras^V12^, scrib^2^* clones lead to loss of E-Cad despite their growth profiles. Assessment of Armadillo (β-catenin, Fig. S4), another adherens junction component, which functions as the primary effector of the Wg pathway^20^ confirmed the loss of adherence junction integrity in all *Ras^V12^ scrib^2^* genotypes irrespective of Wg or Yki inhibition (Fig. S4). These data confirm that loss of junctional integrity is a critical factor for tumor growth, and is driven by the polarity regulating gene *scrib*.

### Combined blockade of Wg and *yki* reprograms *Ras^V12^, scrib^2^* growth kinetics impairing invasive phenotypes

To define functional interdependence, we generated *Ras^V12^, scrib^2^* MARCM clones with Wg inhibition (Fig. 4E) and complete loss of *yki* (Fig. S5A-B) and *scrib* (Fig. S5C-D). We characterized these double mutant clones *(yki^B5^*, *dTCF^DN^*; *Ras^V12^, scrib^2^,* Fig. 4, S5), and found that compared to multi-layered neoplastic *Ras^V12^, scrib^2^* clones (Fig. 4A-B), the double mutant clones are significantly smaller (Fig. 4B, quantified in Fig. 4C), and not multilayered (X-Z or Y-Z sections in Fig. 4B, D). However, these clones show loss of junctional integrity as Dlg (Fig. 4B), E-Cad (Fig. 4D-D”) or Arm (Fig. S5I-I”, J-J”) are mislocalized. Next, we assessed Wg, DCP-1, and DIAP1 expression (Fig. 4E-G) and found that in double mutant clones, ectopic Wg expression is strongly suppressed (Fig. 4E-E”, quantified in S5A), the cell death marker DCP-1 (Fig. 4F-F”) showed fewer cells dying around the clones (Fig. 4H), while DIAP1 (Fig. 4G-G”) levels are significantly depleted to below wild-type (Fig. 4I). Furthermore, the double mutant clones show increased mitotic counts (Fig. S5G) which are comparable to the wild-type clones (Fig. S5F). Thus, the double mutant data supports a model where combined Wg and Yki inhibition reverses the abnormal cell cycle program, and reprograms the invasive growth kinetics of *Ras^V12^, scrib^2^* clones.

### Wg-Yki impinge on JNK signaling for tumor progression

JNK signaling drives invasion by promoting MMP1 mediated ECM degradation, EMT and metastasis in cancer^32,33^; and we previously delineated a Wg-Yki-JNK signaling module that promotes tumor growth^17,34^. We tested JNK activation in our tumor models by quantifying MMP1 and pJNK expression (Fig. 5, S6). Compared to controls (Fig. 5A-C, H), MMP1 is strongly induced in *Ras^V12^, scrib^2^* (Fig. 5D-D”, 5H). MMP1 is weakly induced in *dTCF^DN^; Ras^V12^, scrib^2^* clones (Fig. 5E-E”, 5H) and in *yki^B5^/+; Ras^V12^, scrib^2^* tumor clones (Fig. 5F-F”, 5H); and fully suppressed in the *yki^B5^, dTCF^DN^; Ras^V12^, scrib^2^* double mutant clones (Fig. 5G-G”, H). These data suggest that individual blockade of Wg or *yki* allows activation of pro-tumorigenic JNK signaling, but simultaneous blocking of both does not. To confirm this observation, we tested activated pJNK (Fig. S6), and found that compared to controls (Fig. S6A-C, H), pJNK is significantly induced in *Ras^V12^, scrib^2^* clones (Fig. S6D, H)^17^, and on individual downregulation of Wg (Fig. S6E, H) or heterozygosity of *yki* (Fig. S6F, H). However, the double mutants show strong suppression of pJNK (Fig. S6G, H). Together, these data demonstrate that Wg and Yki drive tumorigenesis by amplifying tumor-promoting pro-invasive JNK signal, and blocking Wg and Yki mediated inputs reverts JNK to its pro-apoptotic stress regulating outputs.

### A role for YAP and WNT mediated oncogenic signaling in human cancers

To evaluate human relevance, using the TCGA pan-cancer database we selected 18 (out of 33) cohorts of TCGA cancer types for which transcriptome data for normal samples (n = 5) was available^22^. We first delineated a cohort for oncogenic KRAS activating mutations and high KRAS expression (*KRAS^High^* group, n = 2839 patients) (Fig. 6A, S7A). From this, a *KRAS^High^ Polarity-Module^Low^* cohort (n = 1475) was filtered where patients show *KRAS^High^* with at least two genes expressed below normal ((Normal) − 1 SD (i.e. z < −1) from Scribble, Crumbs or Par polarity complexes (Fig. 6A-C). Lung, uterine, rectal, breast and colon cancer are enriched in this cohort (Fig. 6B), with frequent loss of at least one polarity module (Fig. 6C), or all downregulation of all three polarity modules (n = 798) (Fig. 6D). From these, we delineated a *KRAS^High^ SCRIB-Module^Low^* cohort (n = 1174), which shows LUSC, BRCA, UCEC, LUAD and COAD as the top cancers (Fig. S7A), with several patients with downregulation of one or more SCRIB complex genes (*hscrib*, *hdlg1-5* or *hlgl1-2)* (Fig. S7B). Finally, we generated a *KRAS^High^ scrib^Low^* cohort (n = 177) wherein UCEC, BRCA and COAD are the top-three cancer types (Fig. 6E). Colon adenocarcinoma (COAD) and breast invasive carcinoma (BRCA) were selected for detailed analysis as they are amongst the most-prevalent cancer types as per the SEER2026 database (https://seer.cancer.gov/statfacts/html/).

**Figure 6:**
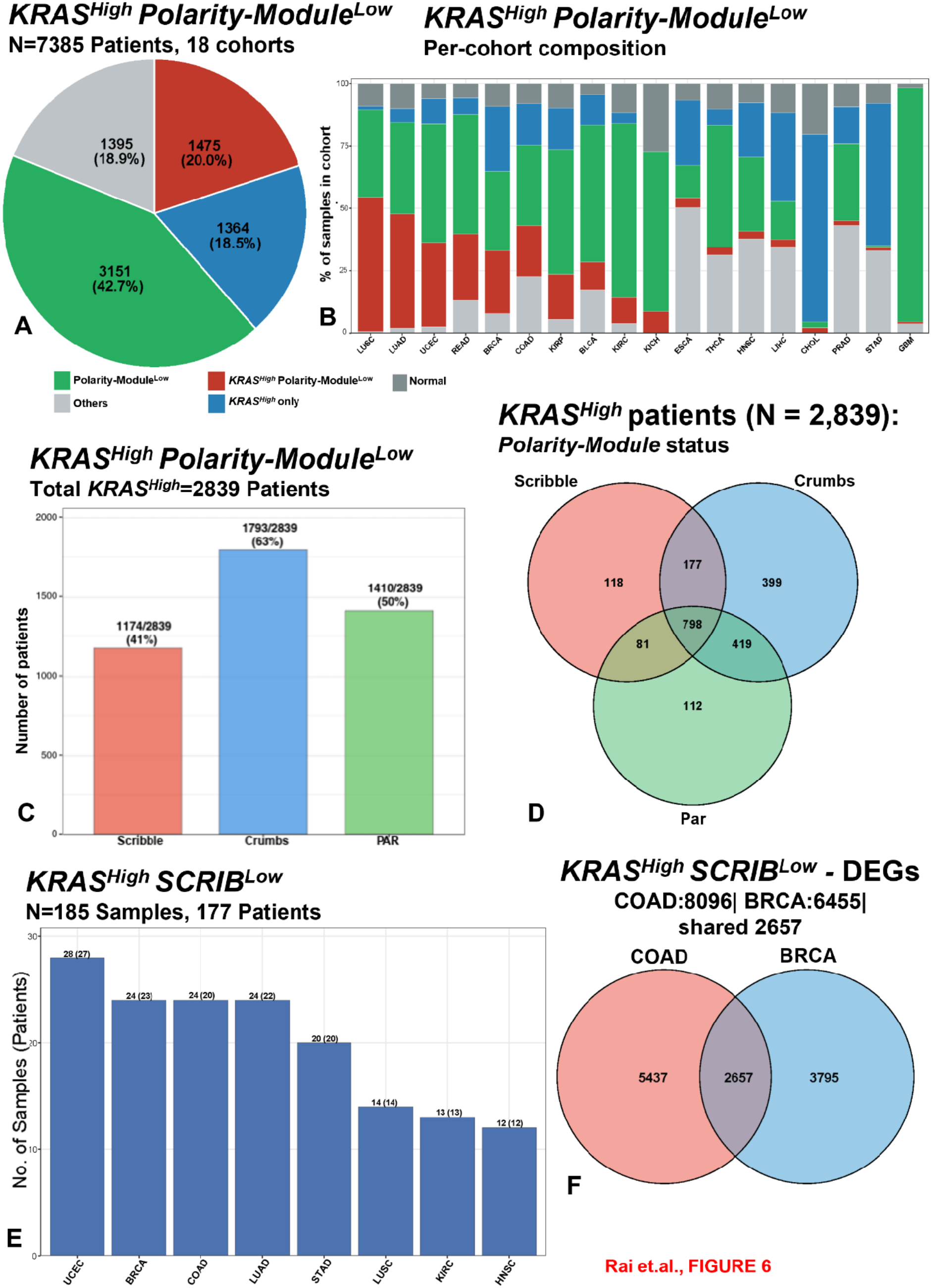
Role of Polarity genes in *KRAS^High^* human cancer. (A) Pie chart shows stratification of the total number of patients (n=7385) across the TCGA cohort (all 18 cancers). Patients are categorized in the following groups by expression or mutation: (i) *KRAS^High^*, (ii) *Polarity-Module^Low^*, (iii) *KRAS^High^ Polarity-Module^Low^*, (iv) Other (neither *KRAS^High^ Polarity-Module^Low^*). (B) Stacked Bar chart represents per-cohort composition of the following groups: (i) *KRAS^High^*, (ii) *Polarity-Module^Low^*, (iii) *KRAS^High^ Polarity-Module^Low^*, (iv) Other, and (v) Normal, expressed as the percentage of samples within each of the 18 cohort. (C) Bar chart depicts the number of *KRAS^High^* patients in each Polarity-Module category based on *Scribble, Crumbs, PAR* complex alterations. (D) Venn Diagram shows the overlap of three polarity-modules among the *KRAS^High^* patients. (E) Bar chart represents number of samples (patients) in the *KRAS^High^ SCRIB^Low^* cohort (N= 185 samples (177 patients)). (F) Venn Diagram shows number of differentially expressed genes (DEGs) (log_2_ Fold-Change, adj.P<0.05) in *KRAS^High^ SCRIB^Low^* patients in the TCGA-COAD and TCGA-BRCA cohort.

To study overall survival, we did Kaplan–Meier and Cox proportional hazard regression analysis to compare four distinct groups: (a) *KRAS^High^*, (b) *SCRIB-Module^Low^* or *SCRIB^Low^*, (c) *KRAS^High^ SCRIB-Module^Low^* (Fig. S7) or *KRAS^High^ SCRIB^Low^* (Fig. S8, S10), and (d) a ‘other’ where *KRAS^High^* is not driving the cancer (Fig. S7, S9, S10). Across 18 cohorts, overall survival (OS) was reduced and varied considerably (log-rank *p*=0.0034; Fig. S7C). Survival analyses showed that *KRAS^High^* (HR=1.22, 95%CI=1.06-1.41, *p*=0.007) and *SCRIB-Module^Low^* (HR=1.26, 95%CI=1.10-1.43, *p*=0.001) individually correlate with reduced survival; while their combination K-RAS*^High^ SCRIB-Module^Low^* did not enhance the risk (HR=1.11, 95%CI=0.95-1.30, *p*=0.20; Fig. S7D, E). A similar analysis of the *KRAS^High^ SCRIB^Low^* COAD patients revealed an unfavorable prognosis with mortality within five years (HR=0.98, 95%CI=0.39-2.45, *p*=0.960; Fig.S8A-C). In comparison, the *KRAS^High^ SCRIB^Low^* BRCA cohort showed significantly reduced overall survival (HR 3.27, *p*=0.012; Fig. S10B). Together, these data suggest that loss of polarity in KRAS-driven cancers corelates with poor overall survival.

**Figure 7:**
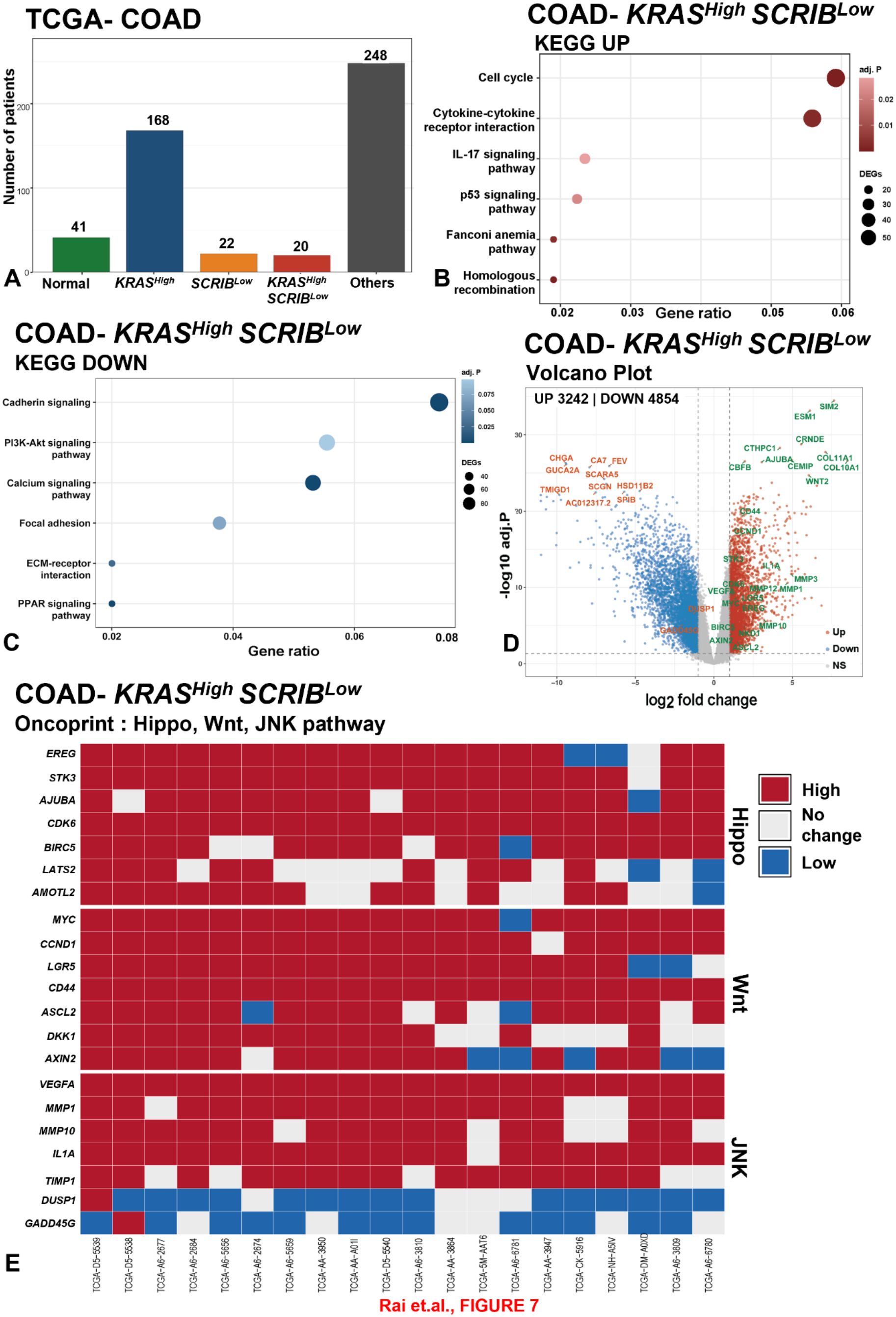
**Increased YAP, WNT and JNK pathway activity is associated with TCGA COAD patients**. (A) Bar chart shows patient sample stratification among the TCGA-COAD cohort showing samples across: (i) *KRAS^High^*, (ii) *SCRIB^Low^*, (iii) *KRAS^High^ SCRIB^Low^*, (iv) Other (neither *KRAS^High^ SCRIB^Low^*), and (v) Normal. (B, C) Dot plots show KEGG pathway analysis for significantly over-represented biological processes comparing *KRAS^High^ SCRIB^Low^* COAD tumor samples to normal control tissues. Dot position on the X-axis represents the gene ratio, dot size represents the number of DEGs contributing to that pathway. (D) Volcano plot shows the DEGs (upregulated or downregulated) between *KRAS^High^ SCRIB^Low^* tumor samples and normal control tissues from the TCGA-COAD cohort. The horizontal dashed line represents an adjusted p-value threshold of <0.05, and the vertical dashed lines indicate a log_2_ Fold Change ∣>1∣ threshold. DEGs are represented on the plot where red dots show statistically significantly upregulated genes, blue dots show statistically significantly downregulated genes, and grey dots show no statistical significance. Biologically relevant genes are labelled in green (upregulated) and orange (downregulated). (E) Oncoprint shows the direction of change of target genes from three specific pathways across each of the *KRAS^High^ SCRIB^Low^* patients (n=20) in the TCGA-COAD cohort. Each column represents one patient and each cell is compared relative to matched normal tissue as High (red), No change (white) or Low (blue).

Next, differential expression analysis (log_2_FC>1, *p*<0.05) on normalized COAD and BRCA samples identified 2657 common differentially expressed genes (DEGs) in *KRAS^High^ SCRIB^Low^* relative to normal tissue (Fig. 6F). We assessed the Mean Fold Change (log_2_FC) between *KRAS^High^ SCRIB^Low^* and normal cohorts to quantify the magnitude of differential gene expression (Fig. 6-7, S8-S10). Next, we set up an analytical pipeline that visualized (a) up- or down-regulated DEGs through volcano plots (Fig. 7D, S9D), (b) functional enrichment analyses using KEGG (Fig. 7B-C, S9B-C) and Reactome (Fig. S8D-E, S10D-E), and (c) oncoprint analysis (Fig. 7E, S8F, S9E, S10F) and heatmaps of top DEGs from the Hippo, WNT, JNK and apoptosis pathways (Fig. S8G-I, S10G-I).

In the COAD cohort (n=499, composed of 41 normal, 168 *KRAS^High^*, 22 *SCRIB^Low^*, 20 *KRAS^High^ SCRIB^Low^*, and 248 other-patients; Fig. 7A), KEGG (Fig. 7B-C) and Reactome (Fig. S8D-E) pathway enrichment analysis (Supplementary Table S11) revealed upregulation of cell cycle, cytokine-cytokine receptor interactions, IL17- or *p53*-signaling pathway (Fig. 7B), cell cycle checkpoints, and DNA repair (Fig. S8D). Conversely, cadherin-, PI3K/Akt-, Calcium- (Fig. 7C), GPCR-ligand binding and ECM organization processes were downregulated (Fig. S8E). Consistent with these pathways and processes, volcano plot shows up- or down-regulation of associated genes (Fig. 7D; Supplementary Table S6). Interestingly, WNT, YAP and JNK pathway genes like WNT2, AJUBA, MMP3 are upregulated, while anti-apoptotic genes like DUSP-1 or GADD45G are downregulated (Fig. 7D). Oncoprint (Fig. 7E, S8F) and heatmap analyses (Fig. S8) confirmed simultaneous activation of YAP, WNT and JNK mediated signaling. Target genes like *EREG, STK3, BIRC5* for the Hippo pathway or *MYC, CCND1, LGR5* for WNT pathway or *VEGFA, MMP1, IL-1A* from the JNK pathway (Fig. 7E), and anti-apoptotic genes like *BIRC6, XIAP* and *SERPINE1* are coordinately upregulated across most tumors (Fig. S8F). Consistent with this, we found significant changes in expression of receptors, components and effectors of YAP-WNT-JNK cascades (Fig. S8G-I) which further supports their coordinate activation. Hippo pathway receptor *FAT4,* components like *FRMD6, SAV1, MOB1A,* and effectors *YAP1*, *TEAD4* are up-regulated (Fig. S8G). In the WNT pathway canonical and non-canonical (β-catenin-independent) components like *WNT2*, *WNT5A* ligands, *FZD3,* PTK7 receptors, effectors like *CTNNB1,* TCF-7/LEF1, and PCP cadherins CELSR1 and CELSR3 are upregulated while *DVL1* expression is reduced (Fig. S8H, Fig. 8F). JNK pathway components like its ligand *IL-1B*, components *MAP3K1, MAP2K4* and *MAPK8,* and AP-1 family transcription factors *FOSL1* and *ATF2* (Fig. S8I) are elevated. Thus, the *KRAS^High^SCRIB^Low^* COAD cohort demonstrates coordinated activation of WNT-, YAP-, and pro-invasion associated JNK-signaling networks.

**Figure 8:**
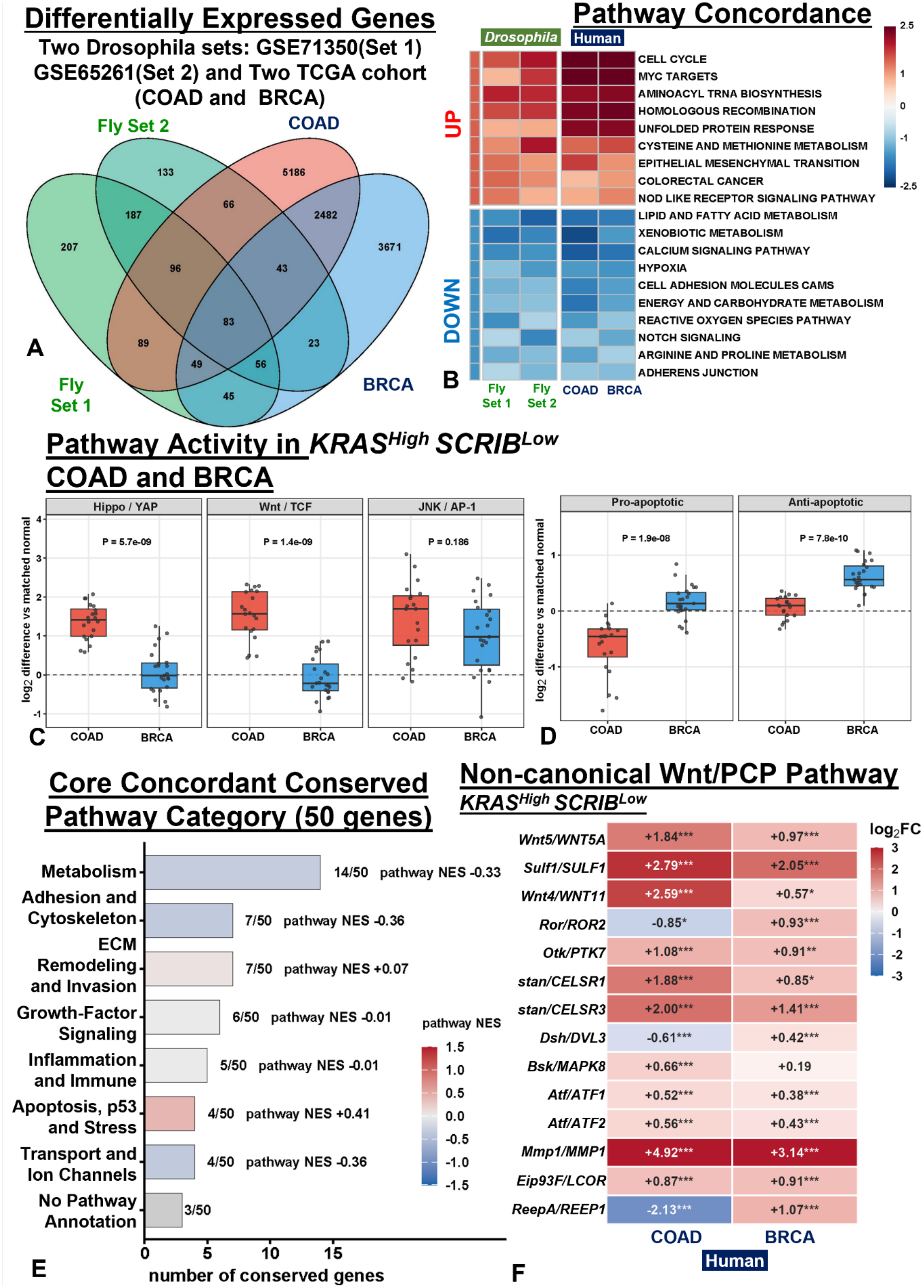
Transcriptomic Comparison between *Drosophila Ras^V12^,scrib^2^* and *KRAS^High^ SCRIB^Low^* patients Revealed Conserved and Concordant changes. (A) Venn diagram depicts the overlap of the Differentially Regulated Genes (DEGs) (log_2_ Fold Change, adj.P<0.05) across four data sets including *Drosophila* set 1 (GSE71354), *Drosophila* set 2 (GSE65261), and two TCGA cohorts-COAD, BRCA. (B) Heatmap represents the enriched concordant conserved pathways across the four data sets, and color depicts the Normalized Enrichment Score (NES) from Gene Set Enrichment Analysis (red: enriched, blue: depleted). (C-D) Box plots represent activity of (C) Hippo/YAP, Wnt/TCF, JNK/AP-1 and (D) pro-apoptotic and anti-apoptotic pathways in the *KRAS^High^ SCRIB^Low^* tumors of TCGA-COAD and TCGA-BRCA patients. Each dot represents one patient, and the p-values are from a two-sided Wilcoxon rank-sum test. (E) Bar chart depicts the biological groups to which the core concordant conserved DEGs belong, with each gene assigned to only one category. The bar length represents the number of conserved genes in that category. The bar color represents the mean pathway NES across the four datasets (red: upregulated, blue: downregulated). (F) Heatmaps for genes from Non-Canonical Wnt/PCP pathway showing normalized fold change in TCGA-COAD and TCGA-BRCA patients that belong to group *KRAS^High^ SCRIB^Low^* relative to normal control tissue. Asterisks indicate levels of statistical significance: ∗=*p*<0.05, ∗∗=*p*<0.01, and ∗∗∗=*p*<0.001.

BRCA cohort comprised 1,208 total patients distributed as 113 normal, 598 *KRAS^High^*, 24 *SCRIB^Low^*, 23 *KRAS^High^SCRIB^Low^*, and 450 other cancers (Fig. S9A). KEGG (Fig. S9B-C), and Reactome (Fig. S10D-E) studies (Supplementary Table S12) revealed enhanced cell-cycle and checkpoints, cytokine-cytokine receptor interactions, ECM organization and DNA replication processes, while Calcium signaling, GPCR binding, and focal adhesion are downregulated. Volcano plot shows unbiased analyses of DEGs and shows significant upregulation of *COL10A1, INHBA, BUB1* and *NEK2* alongside *BIRC5,* several *MMPs-*, and *IL-1A* from the Hippo, WNT, JNK or apoptosis pathways (Fig. S9D; Supplementary Table S7). Conversely, *MATN2, TGFBR3, CBX7, DUSP1, AMOTL2 and MYC* were downregulated (Fig. S9D; Supplementary Table S7). Oncoprint and heatmap analyses showed upregulation of Hippo pathway target genes (*BIRC5, STK3*, Fig. S9E), and components (*MOB1A, TEAD4)* (S10G), while *AJUBA, AMOTL2, CDK6, FAT4, FRMD6,*

*SAV1* and *YAP1* are downregulated or unchanged (Fig. S9E, S10G). WNT pathway shows reduced activity where *MYC, AXIN2* (Fig. S9E)*, DVL1 and TCF7* are downregulated (Fig. S10H), *WNT2, WNT5A, FZD3* and *LEF1* (Fig. S10H) are upregulated in most *KRAS^High^scrib^Low^* patients while *CCND1, LGR5 or CD44* show mixed effects (Fig. S9E). JNK pathway targets *MMP-1,-10 and TIMP-1* (Fig. S9E), components including the ligand *IL1B,* kinases *MAP3K1, MAP2K4, MAPK8*, and effector *ATF2* are predominantly upregulated (Fig. S10I), while *JUN* and *FOSL1* are downregulated (Fig. S10I). Similarly, the apoptotic pathway targets also showed a mixed profile (Fig. S10F). We checked the non-canonical WNT pathway in COAD and BRCA, and found several components of the non-canonical pathway are strongly induced (Fig. 8F). Overall, in COAD and BRCA the signaling alterations show canonical and non-canonical WNT strongly synergizes with YAP (and its multiple partners like TEAD/SMAD/TCF/p73 or others) and JNK pathways to induce pro-proliferation, inflammation and anti-apoptotic/survival targets for tumor growth.

### Human solid tumor biopsies exhibit dysregulated Hippo, WNT, and JNK signaling effectors

To substantiate our TCGA data, we performed IHC on patient biopsies (TP241b array) evaluating Hippo, WNT, and JNK pathway components in colon carcinoma and breast ductal carcinoma patients that are not included in the TCGA dataset (Fig. S11). Total YAP expression was significantly increased in both cancer types relative to normal (Fig. S11A-A”, B-B”). However, nuclear-to-cytoplasmic (N/C) ratios showed tissue-specific differences, showing elevated nuclear YAP in colon cancer (Fig, S11A’’’) and reduced nuclear YAP in breast carcinoma (Fig. S11B”’). MOB1A expression was significantly elevated only in breast carcinoma (S11 C-D”’). WNT effector β-catenin and JNK effector c-Jun both showed significant increase in total expression (Fig. S11E-H”) and N/C ratio (Fig. S11E’’’-H’’’) specifically in breast carcinoma. Overall, these tissue array analyses support our bioinformatic findings regarding conserved YAP, WNT and JNK pathway alterations.

### Comparison of Drosophila Ras^V12^ scrib^-^ and human KRAS^High^ SCRIB^Low^ cancer datasets

We explored concordance between DEGs in the *Drosophila Ras^V12^, scrib^-^* and human *KRAS^High^ SCRIB^Low^* COAD or BRCA datasets (GEO GSE71354, GSE65261 and TCGA cohort) (Fig. 8, S12). Normalization differences were accounted for by focusing on change direction and rank rather than absolute fold-changes. DEG and GSEA analyses of day 7 *Drosophila Ras^V12^, scrib^-^* tumors revealed upregulation of DNA repair, replication and ribosome processing, while cell adhesion and Notch signaling were downregulated (Fig. S12A; Supplementary Table S13). Key DEGs included *Ilp8, vir-1* amongst upregulated and *fkbp14, dmGlut, Sema2b, Spn43Aa* as downregulated genes, and components of JAK-STAT, JNK, WNT and Hippo pathways (Fig. S12B; Supplementary Table S8-S9).

Next, we did cross species comparison of the two *Drosophila* (day 7) datasets with the two *KRAS^High^ scrib^Low^* COAD or BRCA cancers in a four-way comparison (Fig. 8A). Ortholog assignment used the babelgene package, which provides the HGNC HCOP orthology consensus^35^. Cross species comparison identified a 83-gene conserved core across fly and human datasets comprising 50 concordant genes (11 up-, 39 down-regulated) forming an evolutionarily conserved signature (Fig. 8A; Supplementary Table S5). The orthology is many-to-many, for example, human *MMP3/10/12/27* all map to *Drosophila* gene *mmp1* (Supplementary Table. S4). Beyond this core, additional 96 conserved genes were observed in COAD only (72 concordant; Fig. 8A), and 56 in BRCA only (39 concordant; Fig. 8A). Pathway concordance comparing fly and human datasets showed cell cycle, Myc targets as top-upregulated, and several metabolic processes and calcium signaling as top-downregulated pathways (Fig. 8B; Supplementary Table S10). In COAD, YAP, WNT, JNK and survival signaling activity is increased (Fig. 8C, D). In contrast, in BRCA canonical Hippo/YAP and WNT/TCF activity is low, however, JNK and prosurvival signaling is induced significantly (Fig. 8C, D). To check if non-canonical inputs from WNT played a role in tumor promotion, we investigated the β-catenin-independent non-canonical/planar cell polarity WNT pathway (Fig. 8F). While the co-receptor ROR2 and the transducer DVL3 demonstrated divergent regulatory patterns across the two cancers, a concordant upregulation of the ligand WNT5A, the endosulfatase SULF1, the receptors FZD3 and PTK7, as well as the PCP cadherins CELSR1 and CELSR3 is observed in both COAD and BRCA. Further, ATF1/2, and the AP-1 target MMP-1/3/10 (Fig. S12E) all showed increased transcriptional levels in both instances. Therefore, the non-canonical WNT/PCP genes are stimulated together with the sustained activation of MMP1/3 in both flies and human cancers, suggesting a key role of non-canonical WNT in promoting JNK mediated proliferation-invasion-survival core.

Functional annotation showed core genes positively enriched ECM remodeling and cell proliferation pathways, while metabolic processes, transport and ion channel genes, and adhesion were depleted (Fig. 8E, Supplementary Table S5). Notable changes include upregulation of Wnt- and FGF-ligand regulating endosulfatase *SULF1*, the formin DIAPH3 (fly *diaphanous*), the NMDA-receptor subunit GRIN2D (fly *Nmdar2*), and MMP genes; and downregulation of membrane aminopeptidases ANPEP, LVRN (fly *SP1029, CG3502*), anti-oxidant enzymes CAT1 (fly *catalase*) and heat-shock chaperones like CRYAB and HSPB6 (fly *l(2)efl, Hsp23, Hsp26, Hsp27).* Some genes from this concordant set have known tumor-promoting roles, however, several genes are underappreciated for a cancer-specific role. Heatmap analysis across YAP, WNT, JNK and apoptosis pathways revealed shared and cancer-specific alterations (Fig. S12C-F) for example *Drosophila fj* (mammalian FJX1) and *sd* (mammalian TEAD4) from the Hippo pathway and *Drosophila mmp1* and *mekk1* (mammalian MMP1, MAP3K1) genes showed concordant upregulation, while others exhibited COAD- or BRCA-specific alteration patterns (Fig. S12C-F). Taken together, our data support a model where distinct upstream signaling inputs converge on a conserved proliferation-invasion-survival core in fly and human tumors.

## DISCUSSION

### Exploring KRAS driven oncogenic programs in model systems

During development, activated RAS maintains a balance between proliferation and differentiation through its downstream transcription factors^36^. The outputs of RAS activation are governed through Hippo interactions impinging on synergistic activation of RAS-target genes^36–38^. Oncogenic missense mutations in RAS isoforms, predominantly in KRAS (85%) at codons 12, 13, or 61, stabilize the protein in its GTP-bound constitutively active state^39^. Interestingly, oncogenic RAS alone causes hyperplasia or benign growths in mouse models of cancer^40^ and in *Drosophila*^41^. PDX, mouse models, cell lines, and organoid systems have highlighted how tumor heterogeneity and progression present ongoing challenges for effective treatment of RAS-driven malignancies. While RAS inhibitors and targeted therapies exist^5,7^, a deeper understanding of the molecular mechanisms is required. *Drosophila* pre-clinical cancer models exhibit key neoplastic properties including EMT, and mosaic models are particularly valuable for dissecting evolutionarily conserved genomic alterations and transcriptomic networks prior to mammalian/patient validation^9–11^.

### Wg and Yki form an indispensable regulatory loop to drive tumor growth in flies

We report that Wg and Yki regulate each other (Fig. 1,2) and form a positive feedback loop that is part of the tumor-specific network^17^. Blocking Wg signaling in *dTCF^DN^; Ras^V12^, scrib^2^* clones (Fig. 2), or heterozygosity of *yki* in *Ras^V12^, scrib^2^* clones (Fig. 2) suppressed tumor growth and invasive phenotypes (Fig. 3), downregulated pathway effector activity, and reduced target gene expression for both Wg and Hippo pathways (Fig. 1, 2). We show that Wg signaling is essential for RAS-driven tumor growth (Fig.1), and Wg and Yki are both required to transcriptionally regulate *wg* in *Ras^V12^, scrib^2^* clones (Fig. 1). Downregulation of Wg is known to suppress Yki or EGFR-overexpression mediated overgrowth^42^. Wg and Hippo pathways play multiple developmental roles in cell proliferation and patterning by controlling cell cycle and cell death regulatory pathways^43,44^. In other contexts, like aneuploidy or chromosome instability, Wg and Yki mediated signaling is implicated in driving growth and suppressing apoptosis^24,25^. In *Ras^V12^, scrib^2^* tumors, misregulation of cell cycle and endoreplication drives tumor growth^24^. Our analyses suggest that in *Ras^V12^, scrib^2^* tumors signal amplification by Wg and Yki promotes aggressive tumor growth by promoting DIAP1 mediated survival (Fig. 2), which contribute to overall tumor volume. In comparison, *yki^B5^*, *dTCF^DN^*; *Ras^V12^, scrib^2^* clones show strong suppression of DIAP1 (Fig. 2, 4). Consistent with its role as a gatekeeper of apoptosis^26,28^, in all experimental groups, cells in which DIAP1 levels fall below normal are vulnerable to elimination by apoptosis (Fig, 2, S1). Together, these data suggest that the Wg-Yki amplification loop drives tumor growth by protecting tumor cells from dying by increased expression of DIAP1. Our conclusions are supported by analysis of the *Ras^V12^, scrib^2^* transcriptomic data, which shows upregulation of survival signaling (*diap1*, human ortholog *BIRC5*), cell cycle, G2M checkpoint, growth regulatory MYC targets and epithelial mesenchymal transition (Fig. 8B). Taken together, our data suggests that cooperative interactions between Wg and Yki amplify the pathway outputs and trigger aggressive tumor growth through their effects on cell cycle and tumor-promoting survival signaling.

### Wg and Yki downregulation affect tumor growth but not junctional integrity

In *Drosophila* epithelia, the adherens junction complex made of E-Cad, ß-Catenin (*aka* Armadillo in *Drosophila*) and alpha-Catenin, maintains junctional stability and acts as a mechano-sensor for architectural and biomechanical disruptions^30^. The assembly of the adherens junctions is dependent on the basolateral Dlg-Lgl-Scrib-complex at the septate junctions^45^. Mislocalization of Dlg or Scrib leads to impaired apicobasal polarity due to loss of AJ and Septate junctions which leads to defects in cell adhesion, mitogenic signaling and mitotic spindle assembly, and is associated with aggressive and invasive neoplasms^46^. In flies, activated RAS (*Ras^V12^*) can synergize with loss of polarity genes like *dlg, lgl, scrib, par-3, aPKC, baz* to drives neoplastic tumor growth^12^. Mosaic clones of *scrib* or other polarity regulators form small slow-growing clones which are competed out by neighboring wild-type cells^47,48^. Loss of *scrib* alone (Fig. 1C), or activation of RAS alone (Fig. 1D) can mildly activate Wg (Fig. 1H) and Yki activity (Fig. S1D, E). However, these signals are below the threshold required to unleash the aggressive growth observed in *Ras^V12^ scrib^2^* tumor clones (Fig. 2A, 3D). Downregulation of Wg or Yki or both in *Ras^V12^ scrib^2^* tumor clones result in substantial reduction of tumor volume (Fig. 2A, 4C) and restricts small polarity deficient tumors to the disc monolayer (Fig. 3, S3). Thus, in polarity deficient RAS-driven tumors aggressive neoplastic transformation relies heavily on Wg, and Hippo/Yki signaling.

### Yki- and Wg-mediated JNK activation is required for tumor growth and invasion

JNK is an evolutionarily conserved signaling cascade of the MAPK family that regulates cell proliferation, cell migration and cell death during development^32^. The JNK pathway plays a paradoxical role in tumor biology as it functions both as a pro-apoptotic stress kinase and a pro-oncogenic tumor promoter in a context-dependent manner^32,49^. Robust JNK signaling is also required for proliferation of RAS-driven tumors, as reduction in JNK suppresses proliferation of tumor clones^17,50^. Compared with *Ras^V12^, scrib^2^* clones, downregulation of Wg or Yki strongly suppressed cell death (both inside and outside the clones, Fig. 2A-E) through their effects on JNK outputs, as measured by reduction of pJNK (Fig. S6) and MMP1 expression (Fig. 5). This likely reflects disruption of the JNK–Yki feed-forward loop, as reducing either component limits tumor growth. Combined inhibition in *yki^B5^, dTCF^DN^; Ras^V12^, scrib^2^* clones severely reduced growth (Fig. 4C), and JNK activity (Fig. 5, S6), suggesting loss of the tumor cells’ survival advantage over neighboring wild-type cells. Thus, despite persistent apical–basal polarity defects, these clones exhibited severely restricted growth, suggesting that Wg and Yki downregulation limits proliferative potential and prevents invasive progression.

In the context of tumors formed by cooperation of *Ras^V12^* with polarity deficient clones, JNK pathway is induced by both Wg^13,17^ and Yki^17,51^, where the JNK pathway promotes tumor growth and invasion, and its pro-apoptotic effects are suppressed. Our earlier work showed a tumor promoting signal amplification loop between Yki and JNK, and that Yki regulates JNK through the IκBα factor Cactus^17,34^. Other studies have shown that Ajuba acts as a positive regulator of Yki/YAP activity by inhibiting Wts^52^, and is required for JNK mediated activation of Yki^53^. Wg also induces AP-1 to promote tumorigenesis and is required for invasion^51^. In other contexts, JNK functions as an intrinsic stress sensor that regulates apoptosis and transient activation of JNK in apoptosis deficient cells promotes tumor growth^54^. Thus, aggressive tumor growth is intimately related to switching JNK from its pro-apoptotic to anti-apoptotic tumor-promoting role. Taken together, our data confirmed that the paradoxical cancer-promoting properties of the JNK pathway are dependent on a robust survival and proliferation program driven by Yki and Wg. Canonical and non-canonical Yki and Wg pathways are repurposed to promote pro-tumorigenic JNK signaling, and cancer cells establish new regulatory relationships not described for developmental patterning or homeostatic functions to achieve the ‘hallmarks of cancer’^55^.

### *hRas^V12^* synergizes with *hSCRIB* mutations in aggressive solid tumors

We analyzed transcriptomic data from *Drosophila* and human cancers to assess processes activated by oncogenic *KRAS* mutations and polarity regulating genes from the *CRUMBS (CRB), PAR-6* and *SCRIB* complexes (Fig. 6-8, S7-S12). Across 18 TCGA cohorts, 20% of cases were *KRAS^High^, Polarity-Module^Low^* (n=1475), while 43% showed polarity-loss without KRAS activation (n=3151) (Fig. 6A). Multiple polarity complexes were mutated in *KRAS^High^, Polarity-Module^Low^* cohort, for example, 177 *KRAS^High^* patients harbored mutations in *CRB*- and *SCRIB*-modules, 81 in *PAR*- and *SCRIB*-modules (Fig. 6D), and 798 in all three polarity complexes (Fig. 6D). *KRAS^High^, Polarity-Module^Low^* tumors including lung, pancreatic, breast, colorectal and esophageal cancers, are notable for a role of polarity mediated interactions in activating proliferation, ECM degradation, immune activation, invasion and metastasis^56–58^. Furthermore, 79.6% of the *KRAS^High^ Polarity-Module^Low^* cohort showed reduced *SCRIB*-module expression linked to non-silent mutations (*KRAS^High^ SCRIB-module^Low^*) (Fig. 6C), including 97/106 COAD patients and 202/309 breast cancer patients (Fig. S7A). Thus, loss of polarity synergizes with oncogenic signaling to promote cancer, and the Scribble module serves as a prime node (regulator).

Altered *hSCRIB* expression is linked to multiple human cancers, and context-dependent tumor suppressive or oncogenic role of *hSCRIB* is suggested in colorectal and breast cancers^56^. Loss of *hSCRIB* cooperates with oncogenes (c-Myc, H-RAS, K-RAS) to accelerate tumorigenesis and metastasis. *SCRIB* heterozygosity accelerates *K-RAS^G12D^*-driven lung tumorigenesis via RAS-MAPK signaling^59^, whereas *SCRIB* deficiency accelerates pancreatic adenocarcinoma by enhancing survival and remodeling the tumor microenvironment, linked to Hippo signaling in flies and humans^46^. In mammalian *K-RAS*-mutant lung and colorectal cancers, MAPK inhibition relocalizes SCRIB from the membrane, alleviating Hippo-mediated restraint on YAP^60^. To gain deeper insights on the synergistic interactions, we evaluated the *KRAS^High^ SCRIB^Low^* (n=177, Fig. 6E), focusing on COAD and BRCA due to their high clinical burden and to identify evolutionarily conserved signaling axes (Fig. 8).

### *KRAS^High^SCRIB^Low^* cohort: changes in YAP, WNT and JNK outputs and Insights from cross-species cancer comparison

In both COAD and BRCA, GSEA on *KRAS^High^SCRIB^Low^* revealed shared upregulation of cell cycle, Myc targets, unfolded protein response and EMT, along with downregulation of lipid and fatty acid metabolism, and adherence junctions (Fig. 8B). Further, YAP/TEAD-, WNT/TCF- and YAP/TCF-mediated survival-proliferation-invasion targets are induced, for example, BIRC5, BCL-2/XIAP, CCN4, CCND1, MMPs (Fig. 7, 8). In COAD, increased YAP activity is linked to YAP transcriptional targets (STK3, EREG, AJUBA, FRMD6) that are also upstream regulators of YAP within the Hippo pathway (Fig. 7E, S12); while in BRCA, low YAP expression and activity corelate with reduced expression of target genes (EREG, CDK6, AJUBA) and regulators (WWC1, FMRD6, NF2, Fig S12). In both COAD and BRCA, WNT receptors (WNT5a, WNT2) are elevated, but WNT targets (CCND1, LGR5, DKK, AXIN2) were high in COAD and low in BRCA (Fig. S12). Furthermore, ß-Catenin independent, non-canonical WNT/PCP and WNT-cGMP/Ca^2+^ signaling signatures were elevated in COAD and BRCA (Fig. 7E, S9E, 8F). We also found increased JNK activity due to elevated expression of MMPs and reduction in DISP1/GADD45g (Fig. 7E, S9E, 8C) in both COAD and BRCA. Thus, in *KRAS^High^SCRIB^Low^* COAD or BRCA patients, aggressive tumors rely on canonical and non-canonical YAP and WNT signaling that promotes pro-tumorigenic JNK activity.

To define shared oncogenic signatures further, we compared fly and human transcriptomic data (Fig. 8, S12), and found elevated YAP and canonical/non -canonical WNT signaling and tumor-promoting JNK activity signatures (Fig. 8, S12). The fly and human cohorts shared enrichment of DNA repair, cell cycle, and MYC/E2F1 targets, with reduced adhesion and metabolism (Fig. 8B, S12A). A 50 gene concordant signature emerged from this analysis (Fig. 8E) which includes some established effectors and understudied candidates for signaling dependencies in RAS/polarity-loss tumors. Amongst the genes with established tumor-promoting roles were elevated expression of MMP-family proteases (fly *mmp1*/human MMP3/10/12)^50^, NFκB effectors (Dif/Dorsal/REL)^61,62^, and cytoskeletal formins of *dia*/*DIAPH3* family^18,49^; and reduced expression of Catalase (CAT)^63^ and MESK2/NDRG2/4^64^(Fig. 8). Understudied genes from the concordant set include CES1, which is reduced in some COAD^65^ and BRCA subtypes^66^, but its fly orthologs CG4382 and CG4757 remain uncharacterized. Other concordant genes linked to human WNT, YAP, JNK, and apoptosis pathways remain unexplored, for example, SULF1, a Wg feedback regulator is elevated^67–69^, and AQP1-related aquaporins Drip/Prip/bib^70,71^, JNK-regulated APOD ortholog Nlaz, and Krutz^72^, the ortholog of MAPK–ERK regulator ARBB1^73^ are reduced in the signature set. Additional candidate biomarkers are often very highly expressed in solid tumors that currently lack tumor-specific data include the *potassium-dependent Na^+^/Ca^2+^ exchanger Nckx30c*/SLC24A2, the enzyme in *glutathione metabolism gamma-glutamylcyclotransferase* (*GGCT, Drosophila CG4306*), the *phosphoribosyl pyrophosphate amidotransferase* (*PPAT, Drosophila Prat*), and the regulatory subunit of protein phosphatase (PP1) called *TGF-β-Inhibited Membrane-Associated Protein (TIMAP/PPP1R16B)*. Testing these candidate-genes in flies and testing in human cell-lines or organoids could identify targets for suppressing Ras-driven growth and clarify metabolic rewiring, stress adaptation, and role in therapeutic responses.

### Conclusions and future directions

In patients, clonal selection in RAS-driven cancers allows cell to accrue mutations overtime, which allows formation of unique signaling interactions. Our data shows, loss of polarity in activated RAS promotes YAP- and WNT-mediated amplification of proliferative signals that ultimately activate pro-tumorigenic JNK signaling those results in a proliferation–invasion–survival network, which drives persistent mitogenic signaling and collectively accelerates aggressive tumor growth across species. Although YAP, WNT and JNK are amongst the key drivers, transcriptomic data suggest other pathways including TGFß, Notch, Hh, NFκB/immune response and JAK-STAT pathways also contribute to the tumor-promoting networks. These conclusions are further supported by observations in patients, where oncogenic RAS mutations frequently mediate resistance to RTK-targeted therapies through secondary mutations in KRAS or downstream MAPK effectors, feedback activation of compensatory pathways involving YAP/TAZ that support microenvironment remodeling and immune evasion. Thus, the extensive cross-talk of KRAS-mediated signaling pathways presents challenges in achieving effective inhibition of signaling pathways only by inhibiting a single key molecule, and joint inhibition of multiple key molecules will likely achieve better outcomes. In the future, these conserved interactomes should be investigated to learn more about targetable tumor-specific nodes or effectors.

## Materials and Methods

### 1. Fly strains and generation of MARCM clones

All *Drosophila melanogaster* fly strains and transgenic lines used in this work are described in Fly Base (www.flybase.org) and were obtained from Bloomington *Drosophila* stock center unless specified otherwise. All flies were reared at 24°C in standard agar-yeast-cornmeal-molasses medium containing Tegosept and propionic acid. The fly stocks that were used in this study are: *y w eyFLP*; *FRT82B* (BL#5619), *UAS-Ras^V^*^12^*/CyO* (BL#4847)*, FRT82B scrib^j7B3^* (DGRC#111422)*, FRT82B scrib[2]*^15^, *UAS-pan.dTCF^DN^ (II)* (BL#4784)*, scrib^dt6^* (BL#29013)*, FRT42D yki[B5]*^21^, *Act>y+>GAL4 UASGFP^S65T^/Cyo*^74^*, FRT82B TubGAL80*^75^, *FRT42D TubGAL80*^75^, *w, hsFLP, UASGFP; FRT42D TubGAL80/CyO; TubGAL4, FRT82B TubGAL80/TM6C* (BL#86318). Appropriate genetic crosses were done to generate the fly stocks used in this study (for additional details see, Table S1 in Supplementary Methods).

#### Generation of MARCM clones

Systematic genetic crosses were performed to produce clones of the required genotypes. Both wild-type and mutant clones, identified by UAS-GFP expression, were produced in eye-antennal imaginal discs using *eyFLP*-mediated

Mosaic Analysis with a Repressible Cell Marker (MARCM)^75^. Dissections were carried out at the wandering third-instar stage (120 hours AEL).

### 2. Immunohistochemistry, imaging and quantification

**a. *Drosophila* Samples**: For immunohistochemistry eye-antennal imaginal discs from third larval instar stage were dissected and processed following standard protocol^76^. Primary antibodies used in this study are: mouse anti-Dlg (DSHB Cat# 4F3 anti-discs large, RRID:AB_528203, 1:100), mouse anti-Wg (DSHB Cat# 4d4, RRID:AB_528512 1:200), mouse anti-MMP1(DSHB Cat# 5H7B11, RRID:AB_579779 1:250), rat anti-E-Cad (DSHB Cat# DCAD2, RRID:AB_528120 1:100), rabbit anti-pJNK (Cell Signaling Technology Cat# 9252, RRID:AB_2250373 1:250), rabbit anti-DCP1 (Cell Signaling Technology Cat# 9578, RRID:AB_2721060 1:250), mouse anti-DIAP1 (1:250, from Dr. B. Hayes), mouse anti-Arm (DSHB Cat# N2 7A1, RRID:AB_528089 1:250), guineapig anti-Scrib (1:250, a gift from David Bilder). Secondary antibodies are donkey Fab fragments conjugated to Cy3 or Cy5 against rabbit, mouse, rat, or guinea pig hosts (Jackson ImmunoResearch Labs, West Grove, PA, USA). These samples were subsequently mounted in Vectashield Antifade Mounting Medium (Vector Laboratories Inc. Cat# H-1000, RRID:AB_2336789). *Drosophila* samples were imaged using Olympus FluoView confocal microscope (Olympus FV3000) using Plan-Apochromat 20X and 40X objectives, and the FV10-ASW 4.0 software. All images were acquired at 1024×1024 pixels per image and projections of Z-stacks were created. To enable comparison and quantification between different samples, all images in an experimental and control group were acquired at identical magnification and similar imaging conditions. Each Z-stack was smoothed using 3D-Gaussian blurs (σ = 2 in X, Y, Z). We used the 3D Objects Counter (3D ImageJ Suite) plug-in in Fiji Image J2 for quantifying tumor volume, and DCP1 positive cell counts. **(b) Human biopsy samples**: Formalin-fixed, paraffin-embedded (FFPE) biopsy samples in the TP241b array (TissueArray.com LLC) were processed for immunohistochemistry (IHC) using standard deparaffinization and heat-induced epitope retrieval with 2100 Antigen Retriever (Electron Microscopy Sciences, PA, USA). These samples were then incubated with primary and secondary antibodies, and processed for HRP/DAB detection. Samples were counterstained with hematoxylin (Vector Laboratories Cat# H-3401, RRID:AB_2336842), and mounted using VectaMount Express mounting medium (Vector Laboratories, USA). Images were captured at 40X and 60X magnification in a brightfield setting on Olympus BX53 Epifluorescence Microscope with an Olympus DP23M camera. The images obtained after scanning were processed in Image J2 (RRID:SCR_002285)^77^. Image analysis was performed using QuPath (Quantitative Pathology & Bioimage Analysis; RRID:SCR_018257) software^78^. The final figures were made using Adobe Photoshop 2026. Additional details for reagents and protocol used, and IHC and tissue array quantification are in supplementary methods.

### 3. Quantitative reverse-transcription PCR

RNA extraction, cDNA synthesis, and qRT-PCR reaction were performed following this previously published protocol^6^. Briefly, total RNA was extracted from the eye imaginal discs of third-instar larvae of flies and processed according to the standard protocol. cDNA was synthesized from 500 ng/ul of RNA using First-strand cDNA synthesis kit (Cytiva, Danaher Corporation, Washington, DC, USA, Cat No. 27926101). Further qRT-PCR reaction was performed in triplicate per sample using the iQ SYBR Green Supermix (Bio-Rad Laboratories, Hercules, CA USA Cat No.# 1708882) on an iCycler iQ™ Real-Time PCR Detection System (Bio-Rad Laboratories, Hercules, CA USA). Three technical and three biological repeats were performed for each experiment, and the fold change was calculated using the CT method (2−ΔΔCT method). The primers used are in Table 1.

a. **4. Statistical analyses and quantification of data**: Statistical significance was calculated using the ordinary one-way or two-way ANOVA followed by post-hoc tests like Tukey’s multiple-comparisons or Sidák correction. For qRT-PCR, we used an unpaired t-test. For all statistical analyses *p*-value<0.05 was considered significant. Graphs were plotted using the Graph Pad Prism 9.0 software (RRID:SCR_002798).

**Table 1:**
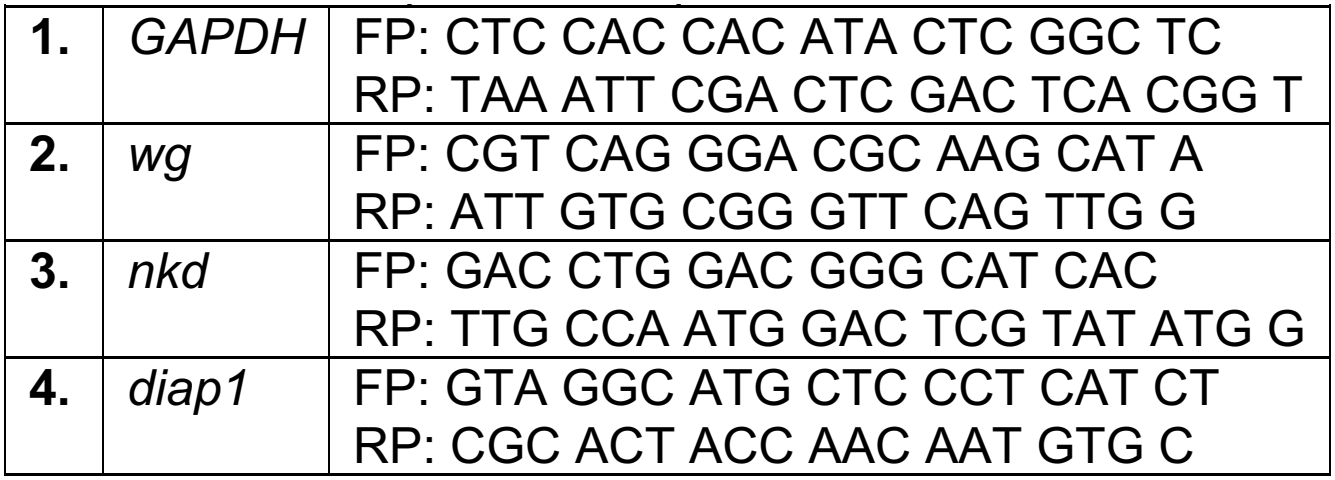
List of primers for qRT-PCR.

**Table 2:** List of Packages used in R program.

| **Package** | **Version** | **Purpose** |
|---|---|---|
| TCGAbiolinks | 2.40.0 | TCGA data download |
| GEOquery | 2.80.0 | *Drosophila* GEO dataset |
| Summarized Experiment | 1.42.0 | Expression data counter |
| DESeq2 | 1.52.0 | VST normalization |
| edgeR | 4.10.1 | TMM normalization |
| limma | 3.68.4 | Differential expression (voom) |
| GSVA | 2.6.3 | Module level pathway activity score |
| clusterProfiler | 4.20.0 | GO and KEGG enrichment |
| ReactomePA | 1.56.0 | Reactome pathway analysis |
| fgsea | 1.38 | Gene set enrichment analysis |
| msigdbr | 26.1.0 | MSigDB gene sets and KEGG collection |
| org.Hs.eg.db / org.Dm.eg.db | 3.23/3.22 | Gene annotation |
| AnnotationDbi | 1.74 | Identifier mapping |
| Reactome.db/GO.db | 1.96/3.23 | Pathway and ontology annotation |
| babelgene | 22.9 | Ortholog pair mapping |
| pheatmap | 1.0.13 | Heatmap visualization |
| ggplot2 / ggrepel / enrichplot | 4.0.3/0.9.8/1.32.0 | Plotting and dotplots |
| ggVennDiagram | 1.5.7 | Venn diagrams |
| Dplyr/tidyr | 1.2.1/1.3.2 | Data handling |
| survminer | 0.5.2 | Kaplan–Meier plots |
| writexl | 1.5.4 | Excel export |

### 5. Bioinformatics Methods

a. Data Acquisition (patient and *Drosophila*) and Patient Stratification:

The RNA-seq (Transcriptomic profile) and clinical information metadata for cancer cohorts were downloaded from The Cancer Genome Atlas (TCGA) by using the TCGAbiolinks (v2.x) in the R program (v4.6.1). The cancer cohorts containing fewer than five solid-tissue samples were excluded, leaving 18 cohorts as the pan-cancer cohort (n = 7,385 samples). Gene expression thresholds were computed by comparing log₂(TPM + 1) values obtained from the GDC tpm_unstrand assay. Each gene was evaluated per sample as a *z*-score relative to the normal samples of the same cohort. Tumors were classified as *KRAS^High^* if its expression was higher than the normal mean + 1 SD or if it had any of 19 canonical activating *KRAS* substitutions at codons 12, 13, or 61 (p.G12A/C/D/F/R/S/V, p.G13A/C/D/R/S/V, p.Q61E/H/K/L/P/R). Broader polarity loss category was identified at the level of apical-basal polarity complexes (*Polarity-Module^Low^*; at least two of the Scribble, Crumbs, or PAR modules is low) and Scribble module only (*SCRIB-Module^Low^*; at least two genes are low from the Scribble complex including *DLG, LGL, SCRIB* and their isoforms). Further, sample was categorized as *SCRIB*-gene-low definition (*SCRIB^Low^*) if its expression was lower than the normal mean − 1 SD or if it had any mutated *SCRIB* variants/non-silent mutations. These classifications were combined with *KRAS^High^* and are stated explicitly. Two previously published *Drosophila* RNA-seq datasets from eye imaginal discs (GSE71350, GSE65261)^18,19^ consisting *FRT82B* control, *Ras^V^*^12^, and *Ras^V12^, scrib^2^* samples were analyzed for cross-species comparison.

#### b. Differential Expression, enrichment and cross-species comparison

Differential expression was assessed in each cohort based on raw counts utilizing TMM normalization (edgeR) and limma-voom with empirical Bayes moderation. Differentially expressed genes (DEGs) were defined as those with |log_2_ fold change|>1 and Benjamini-Hochberg adjusted p-value<0.05. The gene set enrichment analysis and overrepresentation analysis (GO Biological Process, KEGG, and Reactome) were conducted using clusterProfiler and ReactomePA. BabelGene was used to map *Drosophila* genes to human orthologues. For cross-species pathway concordance, enrichment was recalculated uniformly across the two fly and two human (COAD and BRCA) datasets with fgsea using the Hallmark and KEGG collections. A pathway was concordant if the normalized enrichment score had the same sign across all four datasets.

#### c. Survival and Pathway activity

Module activity scores were calculated using the mean variance-stabilized expression (DESeq2). These scores were reported as the log₂ difference from the solid-tissue normal samples of the same cohort and compared between cohorts using the Wilcoxon rank-sum test. Overall survival, adjusted for five years, was assessed using the Kaplan–Meier technique and log-rank tests, using hazard ratios derived from Cox proportional-hazards models (survival and survminer packages). Groups containing fewer than three patients were excluded. Groups containing fewer than three patients were excluded.

#### d. Statistical analysis

All tests were two-sided, and *p*-values were adjusted for multiple testing using the Benjamini–Hochberg method. Every comparison’s figure and legend show sample sizes, and each analysis’s thresholds are listed above. Additional details for all bioinformatic analyses are available in Supplementary Methods including Supplementary Tables 4-13.

## Data availability

No new data were generated in this study. All human data are publicly available through the NCI Genomic Data Commons (https://portal.gdc.cancer.gov) for the TCGA projects indicated in Section 1. *Drosophila* data are available from the NCBI Gene Expression Omnibus under accessions GSE71350 (a subseries of SuperSeries GSE71354) and GSE65261. GSE65261 has been re-quantified from the DEE2 repository (https://dee2.io). The analysis code will be deposited at https://github.com/arushirai-kangosinghlab/rai-et-al-2026 upon publication.

## Data & Code availability

No new data were generated in this study. All human data are publicly available through the NCI Genomic Data Commons (https://portal.gdc.cancer.gov) for the TCGA projects indicated in Section 1. *Drosophila* data are available from the NCBI Gene Expression Omnibus under accessions GSE71350 (a subseries of SuperSeries GSE71354) and GSE65261. GSE65261 has been re-quantified from the DEE2 repository (https://dee2.io). The analyses performed in this study are shared via figures, supplementary figures, and Excel sheets, and code will be deposited at https://github.com/arushirai-kangosinghlab/rai-et-al-2026 and available by request to the corresponding author upon publication.

## Acknowledgements

The authors would like to thank the members of the Kango-Singh and Singh laboratory for their support and helpful discussions. We thank Dr. David Bilder (UC Berkley, CA) for the anti-Scribble antibody, and Anagha Kaduskar (Notheastern University, Boston) for help with initial bioinformatic analyses. For monoclonal antibodies used in this study, we thank the Developmental Studied Hybridoma Bank (DSHB), created by the NICHD of the NIH and maintained at The University of Iowa, Department of Biology, Iowa City, IA 52242. Stocks obtained from the Bloomington *Drosophila* Stock Center (NIH P40OD018537) were used in this study. Work in MKS- and AS-labs is supported by the National Institutes of Health (1R01EY032959-01, MPIs AS and MKS). Generative artificial intelligence (Anthropic Claude) was used to assist with R-program code review, verification of values against analysis scripts and doing statistical analysis of the Bioinformatics data in R-studio. MKS lab is also supported by funds from the Schuellein Chair in Biological Sciences, and work in the AS lab is supported by Leonard Mann Chair in Natural Sciences. AR is supported by the Graduate Teaching Assistantship from the University of Dayton.

## Author contributions

MKS: Conceptualization the project; MKS, AS, AR designed the experiments; AR Performed all experiments and analyzed the data; AR performed bioinformatics analyses; MKS, AS, AR wrote the manuscript; MKS Funding acquisition.

## References

1. You, J. S. & Jones, P. A. Cancer Genetics and Epigenetics: Two Sides of the Same Coin? Cancer Cell 22, 9–20 (2012).

2. Kango-Singh, M. & Halder, G. Drosophila as an emerging model to study metastasis. Genome Biol 5, 216 (2004).

3. Zhang, J. et al. Tumor heterogeneity: development, mechanisms, and therapeutic implications. Sig Transduct Target Ther 11, 271 (2026).

4. Simanshu, D. K., Nissley, D. V. & McCormick, F. RAS Proteins and Their Regulators in Human Disease. Cell 170, 17–33 (2017).

5. Huang, L., Guo, Z., Wang, F. & Fu, L. KRAS mutation: from undruggable to druggable in cancer. Sig Transduct Target Ther 6, 386 (2021).

6. Pylayeva-Gupta, Y., Grabocka, E. & Bar-Sagi, D. RAS oncogenes: weaving a tumorigenic web. Nat Rev Cancer 11, 761–774 (2011).

7. Riedl, J. M. et al. Emerging landscape of KRAS inhibitors in cancer treatment. Cancer Cell 44, 471–497 (2026).

8. Mirzoyan, Z. et al. Drosophila melanogaster: A Model Organism to Study Cancer. Front. Genet. 10, 51 (2019).

9. Snigdha, K., Gangwani, K. S., Lapalikar, G. V., Singh, A. & Kango-Singh, M. Hippo Signaling in Cancer: Lessons From Drosophila Models. Front. Cell Dev. Biol. 7, 85 (2019).

10. Dillard, C., Reis, J. G. T. & Rusten, T. E. RasV12; scrib−/− Tumors: A Cooperative Oncogenesis Model Fueled by Tumor/Host Interactions. IJMS 22, 8873 (2021).

11. Gangwani, K., Snigdha, K., Atkins, M., Singh, S. R. & Kango-Singh, M. Drosophila Cancer Modeling Using the Eye Imaginal Discs. in Molecular Genetics of Axial Patterning, Growth and Disease in Drosophila Eye (eds Singh, A. & Kango-Singh, M.) 259–291 (Springer International Publishing, Cham, 2020). doi:10.1007/978-3-030-42246-2_9.

12. Pagliarini, R. A. & Xu, T. A Genetic Screen in *Drosophila* for Metastatic Behavior. Science 302, 1227–1231 (2003).

13. Brumby, A. M. scribble mutants cooperate with oncogenic Ras or Notch to cause neoplastic overgrowth in Drosophila. The EMBO Journal 22, 5769–5779 (2003).

14. Prober, D. A. & Edgar, B. A. Ras1 Promotes Cellular Growth in the Drosophila Wing. Cell 100, 435–446 (2000).

15. Bilder, D. & Perrimon, N. Localization of apical epithelial determinants by the basolateral PDZ protein Scribble. Nature 403, 676–680 (2000).

16. Bilder, D., Li, M. & Perrimon, N. Cooperative Regulation of Cell Polarity and Growth by *Drosophila* Tumor Suppressors. Science 289, 113–116 (2000).

17. Waghmare, I., Gangwani, K., Rai, A., Singh, A. & Kango-Singh, M. A Tumor-Specific Molecular Network Promotes Tumor Growth in Drosophila by Enforcing a Jun N-Terminal Kinase–Yorkie Feedforward Loop. Cancers 16, 1768 (2024).

18. Külshammer, E. et al. Interplay among transcription factors Ets21c, Fos and Ftz-F1 drives JNK-mediated tumor malignancy. Disease Models & Mechanisms dmm.020719 (2015) doi:10.1242/dmm.020719.

19. Atkins, M. et al. An Ectopic Network of Transcription Factors Regulated by Hippo Signaling Drives Growth and Invasion of a Malignant Tumor Model. Current Biology 26, 2101–2113 (2016).

20. Thompson, B. J. A Complex of Armadillo, Legless, and Pygopus Coactivates dTCF to Activate Wingless Target Genes. Current Biology 14, 458–466 (2004).

21. Huang, J., Wu, S., Barrera, J., Matthews, K. & Pan, D. The Hippo Signaling Pathway Coordinately Regulates Cell Proliferation and Apoptosis by Inactivating Yorkie, the Drosophila Homolog of YAP. Cell 122, 421–434 (2005).

22. 22. The Cancer Genome Atlas Research Network et al. The Cancer Genome Atlas Pan-Cancer analysis project. Nat Genet 45, 1113–1120 (2013).

23. Ikmi, A. et al. Molecular Evolution of the Yap/Yorkie Proto-Oncogene and Elucidation of Its Core Transcriptional Program. Molecular Biology and Evolution 31, 1375–1390 (2014).

24. Cong, B., Ohsawa, S. & Igaki, T. JNK and Yorkie drive tumor progression by generating polyploid giant cells in Drosophila. Oncogene 37, 3088–3097 (2018).

25. Gerlach, S. U. & Herranz, H. Genomic instability and cancer: lessons from *Drosophila*. Open Biol. 10, 200060 (2020).

26. Wang, S. L., Hawkins, C. J., Yoo, S. J., Müller, H.-A. J. & Hay, B. A. The Drosophila Caspase Inhibitor DIAP1 Is Essential for Cell Survival and Is Negatively Regulated by HID. Cell 98, 453–463 (1999).

27. Meier, P., Silke, J., Leevers, S. J. & Evan, G. I. The Drosophila caspase DRONC is regulated by DIAP1. EMBO Journal 19, (2000).

28. Orme, M. & Meier, P. Inhibitor of apoptosis proteins in Drosophila: Gatekeepers of death. Apoptosis 14, (2009).

29. Franke, W. W. Discovering the Molecular Components of Intercellular Junctions--A Historical View. Cold Spring Harbor Perspectives in Biology 1, a003061–a003061 (2009).

30. Takeichi, M. Dynamic contacts: rearranging adherens junctions to drive epithelial remodelling. Nat Rev Mol Cell Biol 15, 397–410 (2014).

31. Woods, D. F., Hough, C., Peel, D., Callaini, G. & Bryant, P. J. Dlg protein is required for junction structure, cell polarity, and proliferation control in Drosophila epithelia. The Journal of cell biology 134, 1469–1482 (1996).

32. La Marca, J. E. & Richardson, H. E. Two-Faced: Roles of JNK Signalling During Tumourigenesis in the Drosophila Model. Front. Cell Dev. Biol. 8, 42 (2020).

33. Liu, Y. et al. Epithelial-mesenchymal transition in cancer metastasis: Molecular mechanisms, microenvironmental regulation, and therapeutic targeting. Precision Medication 3, 100074 (2026).

34. Snigdha, K., Singh, A. & Kango-Singh, M. Yorkie-Cactus (IκBα)-JNK axis promotes tumor growth and progression in Drosophila. Oncogene 40, 4124–4136 (2021).

35. Eyre, T. A., Wright, M. W., Lush, M. J. & Bruford, E. A. HCOP: a searchable database of human orthology predictions. Briefings in Bioinformatics 8, 2–5 (2006).

36. Pascual, J. et al. Hippo Reprograms the Transcriptional Response to Ras Signaling. Developmental Cell 42, 667–680.e4 (2017).

37. Tseng, A.-S. K. et al. Capicua Regulates Cell Proliferation Downstream of the Receptor Tyrosine Kinase/Ras Signaling Pathway. Current Biology 17, 728–733 (2007).

38. Herranz, H., Hong, X. & Cohen, S. M. Mutual Repression by Bantam miRNA and Capicua Links the EGFR/MAPK and Hippo Pathways in Growth Control. Current Biology 22, 651–657 (2012).

39. Scharpf, R. B. et al. Genomic Landscapes and Hallmarks of Mutant RAS in Human Cancers. Cancer Research 82, 4058–4078 (2022).

40. Feng, Y. et al. Mutant Kras Promotes Hyperplasia and Alters Differentiation in the Colon Epithelium but Does Not Expand the Presumptive Stem Cell Pool. Gastroenterology 141, 1003–1013.e10 (2011).

41. Karim, F. D. & Rubin, G. M. Ectopic expression of activated Ras1 induces hyperplastic growth and increased cell death in *Drosophila* imaginal tissues. Development 125, 1–9 (1998).

42. Song, S., Andrejeva, D., Freitas, F. C. P., Cohen, S. M. & Herranz, H. dTcf/Pangolin suppresses growth and tumor formation in Drosophila. Proc Natl Acad Sci U S A 116, 14055–14064 (2019).

43. Bejsovec, A. Wingless Signaling: A Genetic Journey from Morphogenesis to Metastasis. Genetics 208, 1311–1336 (2018).

44. Guo, P., Wan, S. & Guan, K. The Hippo pathway: Organ size control and beyond. Pharmacological Reviews 77, 100031 (2025).

45. Bonello, T. T., Choi, W. & Peifer, M. Scribble and discs-large direct initial assembly and positioning of adherens junctions during establishment of apical-basal polarity. Development dev.180976 (2019) doi:10.1242/dev.180976.

46. Santoni, M.-J., Kashyap, R., Camoin, L. & Borg, J.-P. The Scribble family in cancer: twentieth anniversary. Oncogene 39, 7019–7033 (2020).

47. Igaki, T., Pagliarini, R. A. & Xu, T. Loss of Cell Polarity Drives Tumor Growth and Invasion through JNK Activation in Drosophila. Current Biology 16, 1139–1146 (2006).

48. Waghmare, I. & Kango-Singh, M. Loss of Cell Adhesion Increases Tumorigenic Potential of Polarity Deficient Scribble Mutant Cells. PLoS ONE 11, e0158081 (2016).

49. Enomoto, M., Kizawa, D., Ohsawa, S. & Igaki, T. JNK signaling is converted from anti-to pro-tumor pathway by Ras-mediated switch of Warts activity. Developmental Biology 403, 162–171 (2015).

50. Uhlirova, M. & Bohmann, D. JNK- and Fos-regulated Mmp1 expression cooperates with Ras to induce invasive tumors in Drosophila. The EMBO Journal 25, 5294–5304 (2006).

51. Zhang, S. et al. Wingless modulates activator protein-1-mediated tumor invasion. Oncogene 38, 3871–3885 (2019).

52. Das Thakur, M., et al. Ajuba LIM Proteins Are Negative Regulators of the Hippo Signaling Pathway. Current Biology 20, 657–662 (2010).

53. Sun, G. & Irvine, K. D. Ajuba Family Proteins Link JNK to Hippo Signaling. Science Signaling 6, (2013).

54. Pinal, N., Martín, M., Medina, I. & Morata, G. Short-term activation of the Jun N-terminal kinase pathway in apoptosis-deficient cells of Drosophila induces tumorigenesis. Nat Commun 9, 1541 (2018).

55. Hanahan, D. Hallmarks of Cancer: New Dimensions. Cancer Discov 12, 31–46 (2022).

56. Feigin, M. E. et al. Mislocalization of the Cell Polarity Protein Scribble Promotes Mammary Tumorigenesis and Is Associated with Basal Breast Cancer. Cancer Research 74, 3180– 3194 (2014).

57. Lin, W.-H., Asmann, Y. W. & Anastasiadis, P. Z. Expression of Polarity Genes in Human Cancer. Cancer Inform 14s3, CIN.S18964 (2015).

58. Peglion, F. & Etienne-Manneville, S. Cell polarity changes in cancer initiation and progression. Journal of Cell Biology 223, e202308069 (2024).

59. Elsum, I. A. et al. Scrib heterozygosity predisposes to lung cancer and cooperates with KRas hyperactivation to accelerate lung cancer progression in vivo. Oncogene 33, 5523–5533 (2014).

60. Adachi, Y. et al. Scribble mis-localization induces adaptive resistance to KRAS G12C inhibitors through feedback activation of MAPK signaling mediated by YAP-induced MRAS. Nat Cancer 4, 829–843 (2023).

61. Cammarata-Mouchtouris, A. et al. Dynamic Regulation of NF-κB Response in Innate Immunity: The Case of the IMD Pathway in Drosophila. Biomedicines 10, 2304 (2022).

62. Valanne, S., Vesala, L., Maasdorp, M. K., Salminen, T. S. & Rämet, M. The *Drosophila* Toll Pathway in Innate Immunity: from the Core Pathway toward Effector Functions. The Journal of Immunology 209, 1817–1825 (2022).

63. Pérez, E., Lindblad, J. L. & Bergmann, A. Tumor-promoting function of apoptotic caspases by an amplification loop involving ROS, macrophages and JNK in Drosophila. eLife 6, e26747 (2017).

64. Huang, A. M. & Rubin, G. M. A Misexpression Screen Identifies Genes That Can Modulate RAS1 Pathway Signaling in *Drosophila melanogaster*. Genetics 156, 1219–1230 (2000).

65. Capece, D. et al. Enhanced triacylglycerol catabolism by carboxylesterase 1 promotes aggressive colorectal carcinoma. Journal of Clinical Investigation 131, e137845 (2021).

66. Wen, J. et al. Carboxylesterase 1 regulates peroxisome proliferator-activated receptor gamma to inhibit the growth and metastasis of breast cancer cells. J Mol Histol 56, 167 (2025).

67. You, J., Belenkaya, T. & Lin, X. Sulfated is a negative feedback regulator of wingless in *Drosophila*. Developmental Dynamics 240, 640–648 (2011).

68. Hamaratoglu, F. & Atkins, M. Rounding up the Usual Suspects: Assessing Yorkie, AP-1, and Stat Coactivation in Tumorigenesis. IJMS 21, 4580 (2020).

69. Alvarez-Rodrigo, I., Willnow, D. & Vincent, J.-P. The logistics of Wnt production and delivery. in Wnt Signaling in Development and Disease vol. 153 1–60 (Elsevier, 2023).

70. Kaufmann, N. et al. Developmental expression and biophysical characterization of a *Drosophila melanogaster* aquaporin. American Journal of Physiology-Cell Physiology 289, C397–C407 (2005).

71. Park, J.-S. et al. Big brain, a Drosophila homologue of mammalian aquaporin, is regulated by the DRE/DREF system. Biochimica et Biophysica Acta (BBA) - Gene Regulatory Mechanisms 1779, 789–796 (2008).

72. Hull-Thompson, J. et al. Control of Metabolic Homeostasis by Stress Signaling Is Mediated by the Lipocalin NLaz. PLoS Genet 5, e1000460 (2009).

73. Tipping, M. et al. β-arrestin Kurtz inhibits MAPK and Toll signalling in Drosophila development. EMBO J 29, 3222–3235 (2010).

74. Ito, K., Awano, W., Suzuki, K., Hiromi, Y. & Yamamoto, D. The *Drosophila* mushroom body is a quadruple structure of clonal units each of which contains a virtually identical set of neurones and glial cells. Development 124, 761–771 (1997).

75. Lee, T. & Luo, L. Mosaic Analysis with a Repressible Cell Marker for Studies of Gene Function in Neuronal Morphogenesis. Neuron 22, 451–461 (1999).

76. Kango-Singh, M. et al. Shar-pei mediates cell proliferation arrest during imaginal disc growth in *Drosophila*. Development 129, 5719–5730 (2002).

77. Schindelin, J., Rueden, C. T., Hiner, M. C. & Eliceiri, K. W. The ImageJ ecosystem: An open platform for biomedical image analysis. Molecular Reproduction Devel 82, 518–529 (2015).

78. Bankhead, P. et al. QuPath: Open source software for digital pathology image analysis. Sci Rep 7, 16878 (2017).

