## Supplementary Figures and Methods for "Wingless and Yorkie promote JNK signaling in *Drosophila* tumors with a shared transcriptional signature in human cancers"


**Authors & Affiliations**:
Arushi Rai[1], Amit Singh[1], Madhuri Kango-Singh[1]
[1] Department of Biology, University of Dayton, Dayton, OH 45469

**Corresponding author:**

Madhuri Kango-Singh Ph.D., Professor (Genetics),
Schuellein Endowed Chair in Biological Sciences,
Department of Biology, SC307B, Sherman Hall Science Center,
University of Dayton, 300 College Park, Dayton (OH) 45469
Tel (O) 937 229 2531
(L) 937 229 2880
Fax 937 229 2021
email mkangosingh1@udayton.edu
kangosingh@gmail.com
webpage: https://www.udayton.edu/directory/artssciences/biology/kango-singh_madhuri.php


**Conflict of Interest Disclosure Statement:** "The authors declare no potential conflicts of interest."

**Other Notes about the Manuscript:**

**Manuscript length (excluding methods):**

**Total number of Figures: 8**

**Supplementary documents:** Supplementary methods, and Supplementary Figures (S1-S12)

**Running title**: A conserved proliferation-survival-invasion program drives cancer


**Key words**: Transcription factors, Wnt, Yki/YAP, JNK, oncogenes, tumor suppressor genes, TCGA, COAD, BRCA

### SUPPLEMENTARY MATERIAL

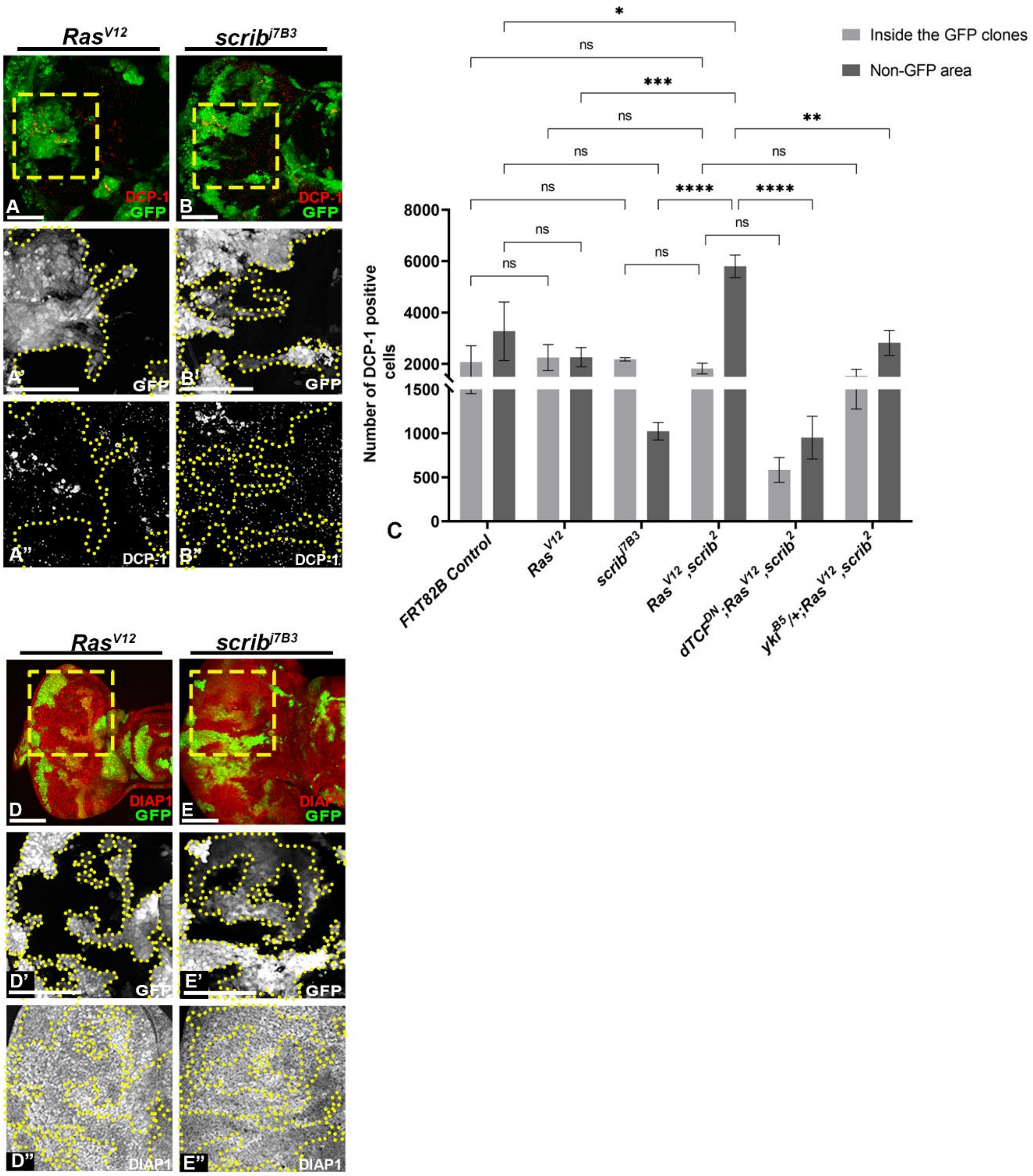



**Rai *et. al.,* Figure Supp 1 with Fig 2**

**Figure S1**: **Effect of constitutive activation of Ras or loss of *scribble* on cell death and cell survival**. Confocal scans of third-instar eye-antennal imaginal discs to show representative examples of DCP-1 expression (red in A-B, gray in A”-B”) in MARCM clones (GFP, green in A’-B’) from (A) $UASRas^{V12}$ and (B) *FRT82B* $scrib^{j7B3}$. (C) Graph shows quantification of number of DCP-1 positive cells in all genotypes, n=5, which represents five individual imaginal discs. (D-E”) Panels show DIAP1 expression (red in D-E, gray in D”-E”) in MARCM clones (GFP, green in D’-E’) from third-instar eye-antennal imaginal discs of (D) *UASRas*$^{V12}$ and (E) *FRT82B scrib*$^{j7B3}$. Yellow box in (A, B, D, E) represents the area magnified in the bottom panel. The yellow dotted line in (A’-B”, D’-E”) shows the tumor clone boundary. Scale bar=25μm. Asterisks indicate levels of statistical significance: ∗=p<0.05, ∗∗=p<0.01, and ∗∗∗=p<0.001.

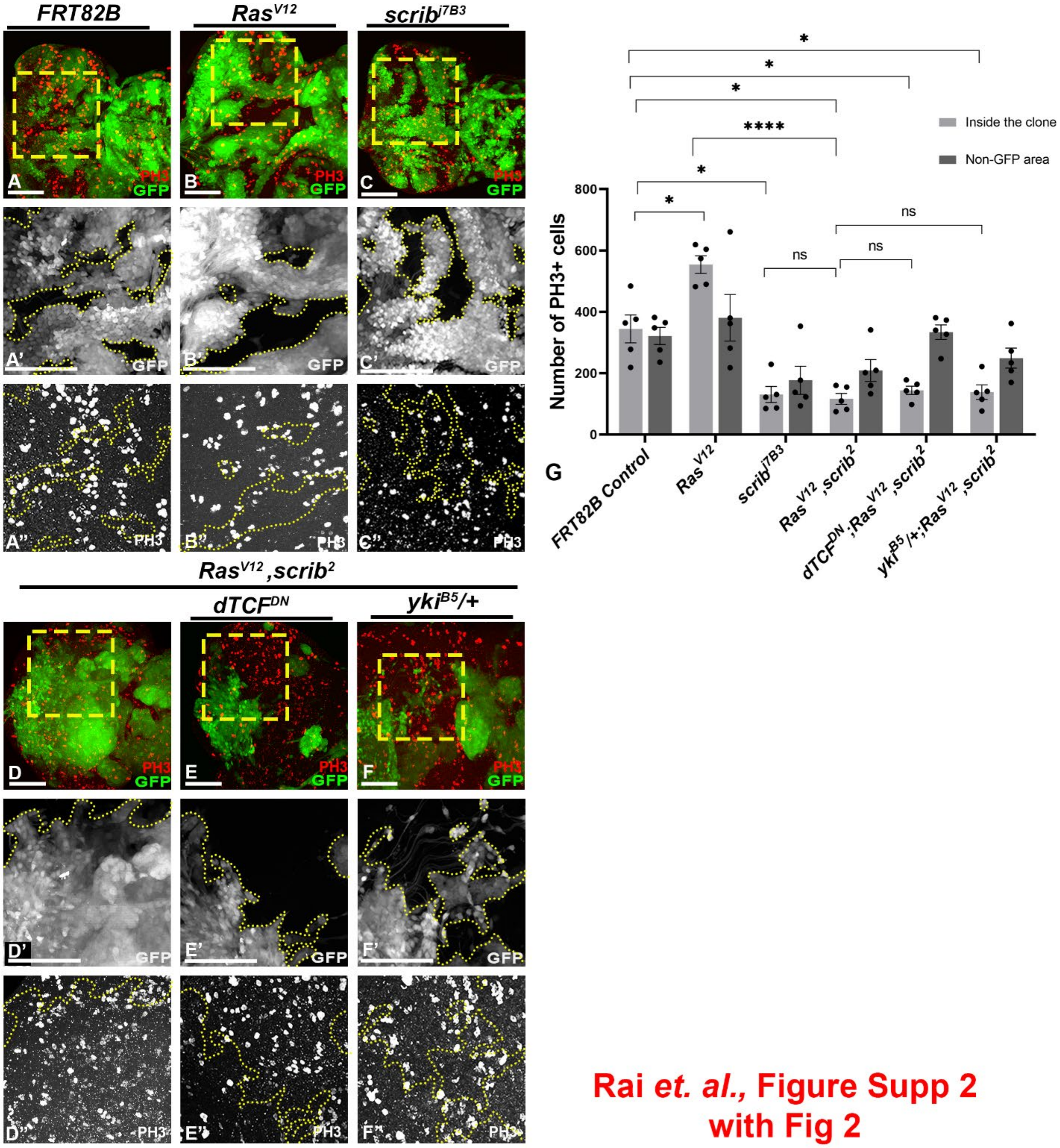



**Figure S2**: **Blockade of Wg or Yki affect cell proliferation.** Representative examples of confocal scans of third-instar eye-antennal imaginal discs showing PH3 expression (red in A-F, gray in A”-F”) in MARCM clones (GFP, green in A’-F’) from (A) *FRT82B* control (Wild-type), (B) *UASRas*$^{V12}$, (C) *FRT82B scrib*$^{j7B3}$, (D) *UASRas*$^{V12}$*,scrib*$^{2}$, (E) *UASdTCF*$^{DN}$*; UASRas*$^{V12}$*,scrib*$^{2}$ and (F) *FRT42D yki*$^{B5}$*/+; UASRas*$^{V12}$*,scrib*$^{2}$. Yellow box in (A-F)

represents the area magnified in the bottom panel. The yellow dotted line in (A’-F”) shows the tumor clone boundary. Scale bar=25µm. (G) Graph shows quantification of number of PH3 positive cells in all genotypes. Asterisks indicate levels of statistical significance: ∗=p<0.05, ∗∗=p<0.01, and ∗∗∗=p<0.001.

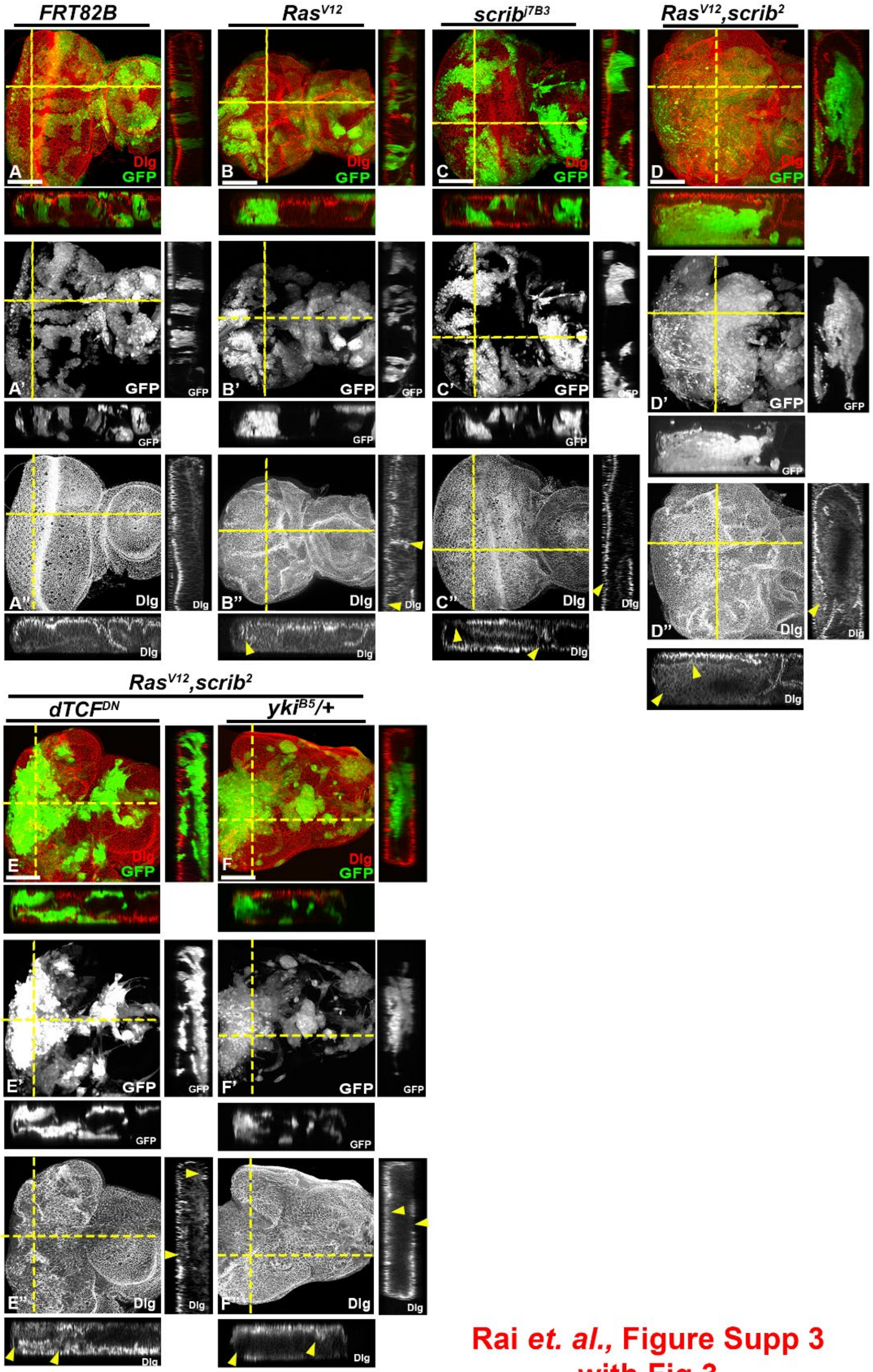


**Rai *et. al.,* Figure Supp 3 with Fig 3**

**Figure S3**: **Loss of Junctional integrity is not altered by Blockade of Wg or Yki.** Panels show representative confocal scans of third-instar eye-antennal imaginal discs showing Dlg expression (red in A-F,) in MARCM clones (GFP, green in A-F,) from (A)

*FRT82B* control (Wild-type), (B) $UASRas^{V12}$, (C) *FRT82B* $scrib^{j7B3}$, (D) $UASRas^{V12},scrib^{2}$, (E) $UASdTCF^{DN}$; $UASRas^{V12},scrib^{2}$ and (F) *FRT42D* $yki^{B5}/+$; $UASRas^{V12},scrib^{2}$. The yellow dashed line (in A-F”) shows the area of X-Z and Y-Z projection of the disc shown in the adjacent panels (magnified). Scale bar=25μm.

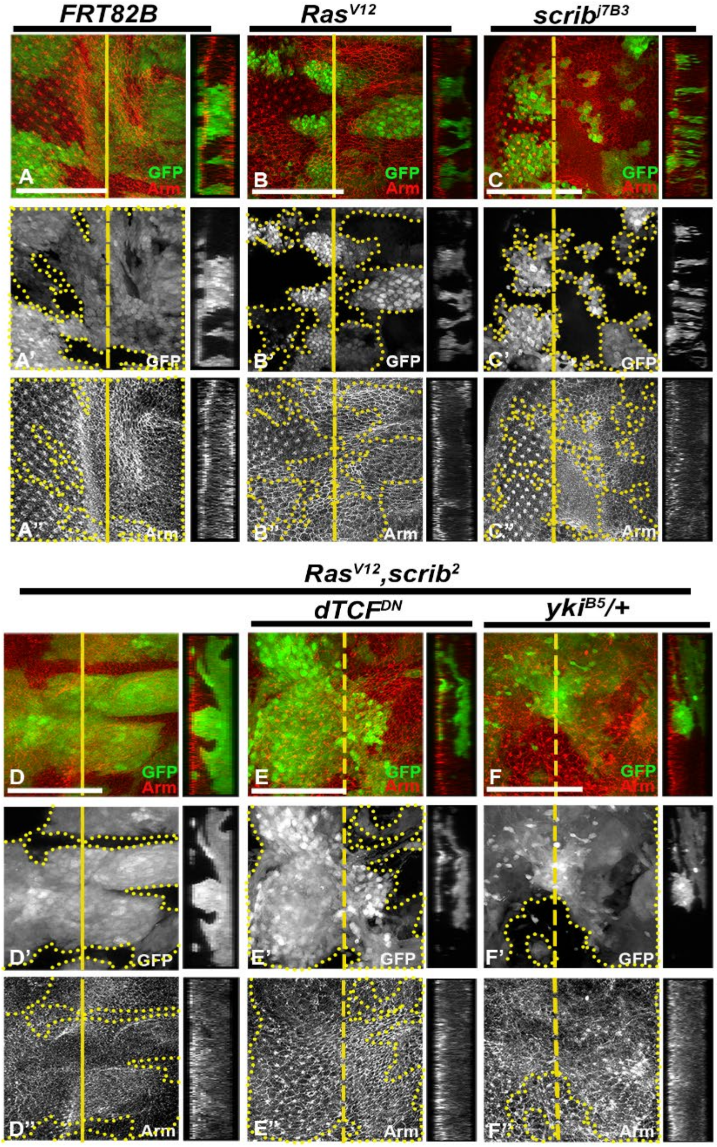



**Rai *et. al.,* Figure Supp 4 with Fig 3**

**Figure S4**: **Blockade of Wg or Yki results in mislocalized Armadillo expression**. Panels show representative confocal scans of from third-instar eye-antennal imaginal discs showing Armadillo expression (red in A-F) in MARCM clones (GFP, green in A-F) from (A) *FRT82B* control (Wild-type), (B) $UASRas^{V12}$, (C) *FRT82B* $scrib^{j7B3}$, (D) $UASRas^{V12},scrib^{2}$, (E) $UASdTCF^{DN}$; $UASRas^{V12},scrib^{2}$ and (F) *FRT42D* $yki^{B5}/+$; $UASRas^{V12},scrib^{2}$ larvae. The yellow dashed line (in A-F”) shows the area of Y-Z projection of the disc shown in the adjacent panels (magnified). Scale bar=25μm.

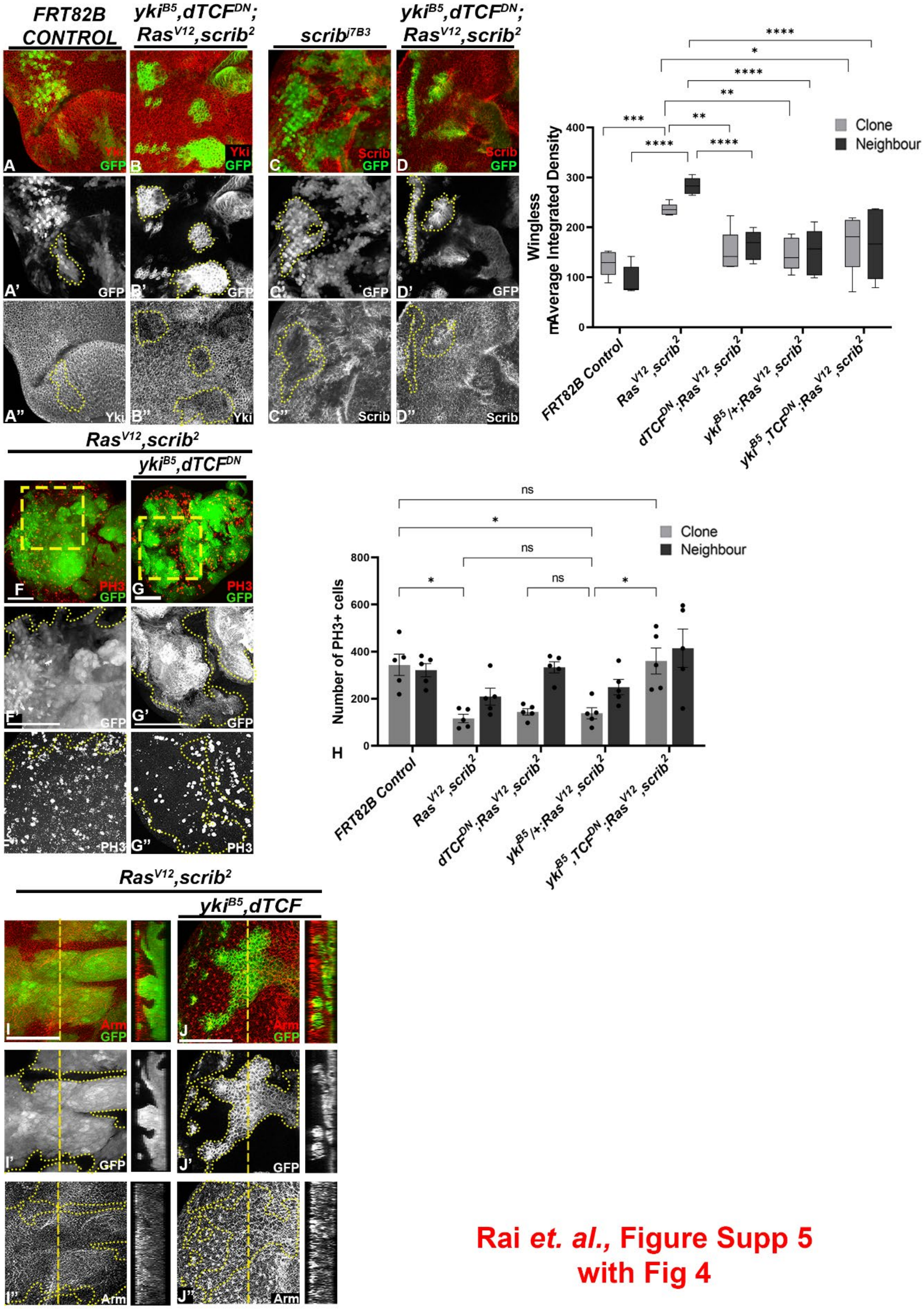


Rai *et. al.,* Figure Supp 5 with Fig 4

**Figure S5**: **Simultaneous loss of Wg and *yki* significantly alters tumor growth kinetics**. Panels show representative confocal scans of third-instar eye-antennal imaginal discs (A-B, C-D, F-G, I-J) with MARCM clones (GFP positive, green A-D, F-G, I-J, gray A’-

D’,F’-G’, I’-J’) showing expression of Yki (red A-B, grey in A”-B”) in (A) *FRT82B* control, (B) *FRT42D* $yki^{B5}$, $UASdTCF^{DN}$; $UASRas^{V12},scrib^2$ clones, Scrib (red C-D, grey in C”-D”) in (C) *FRT82B* $scrib^{j7B3}$ and (D) *FRT42D* $yki^{B5}$, $UASdTCF^{DN}$; $UASRas^{V12},scrib^2$ clones, PH3 expression (red in F-G, gray in F”-G”) in (F) $UASRas^{V12},scrib^2$, and (G) *FRT42D* $yki^{B5}$, $UASdTCF^{DN}$; $UASRas^{V12},scrib^2$ clones, and Arm expression (red in I-J, gray in I”-J”) in (I) $UASRas^{V12},scrib^2$ and (J) *FRT42D* $yki^{B5}$, $UASdTCF^{DN}$; $UASRas^{V12},scrib^2$ clones. Yellow box in (F-G) represents the area magnified in the bottom panel. The yellow dotted line in (A’-B”, C’-D”, F’-G”, I-J”) shows the tumor clone boundary. The yellow dashed line (in I-J”) shows the area of Y-Z projection of the disc shown in the adjacent panels (magnified). Scale bar=25µm. (E, H) Graphs show quantification of (E) integrated density for Wingless expression, and (H) number of PH3-positive cells in all indicated genotypes (n=5, which represents five independent imaginal discs). Asterisks indicate levels of statistical significance: ∗=$p<0.05$, ∗∗=$p<0.01$, and ∗∗∗=$p<0.001$.

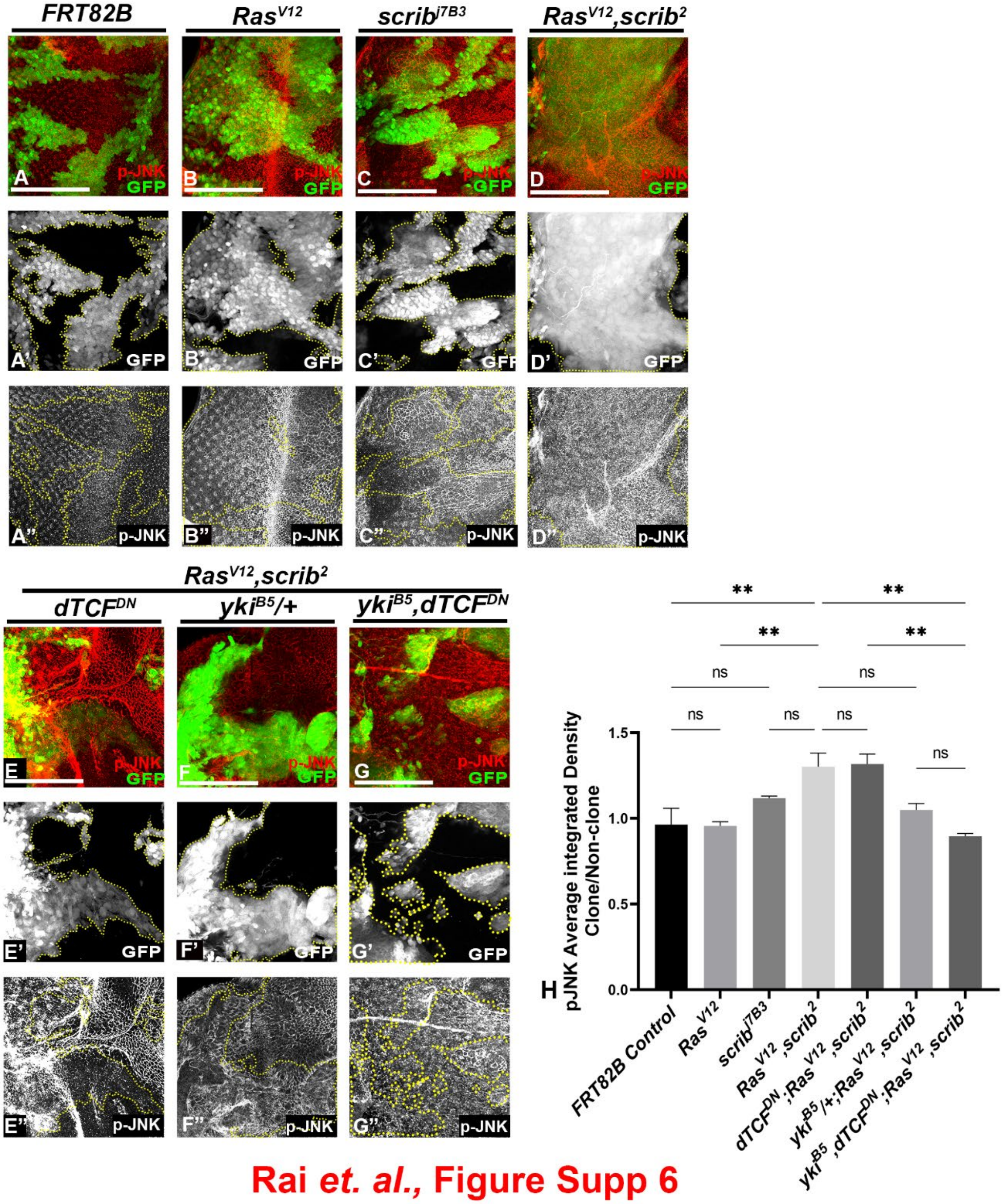


Rai *et. al.,* Figure Supp 6
with Fig 5

**Figure S6**: **Simultaneous blockade of Wg and *yki* significantly suppresses JNK signaling.** Panels show representative confocal scans of third-instar eye-antennal imaginal discs showing p-JNK expression (red in A-G, gray in A”-G”) in MARCM clones (GFP, green in A’-G’) of (A) *FRT82B* control (Wild-type), (B) $UASRas^{V12}$, (C) *FRT82B* $scrib^{j7B3}$, (D) $UASRas^{V12},scrib^2$, (E) $UASdTCF^{DN}$; $UASRas^{V12},scrib^2$, (F) *FRT42D* $yki^{B5}/+$; $UASRas^{V12},scrib^2$, and (G) *FRT42D* $yki^{B5}$, $UASdTCF^{DN}$; $UASRas^{V12},scrib^2$. The yellow dotted line in (A’-G’, A”-G”) shows the tumor clone boundary. Scale bar=25μm. (H) Graph shows quantification of p-JNK expression density in all genotypes. Asterisks indicate levels of statistical significance: ∗=$p<0.05$, ∗∗=$p<0.01$, and ∗∗∗=$p<0.001$.

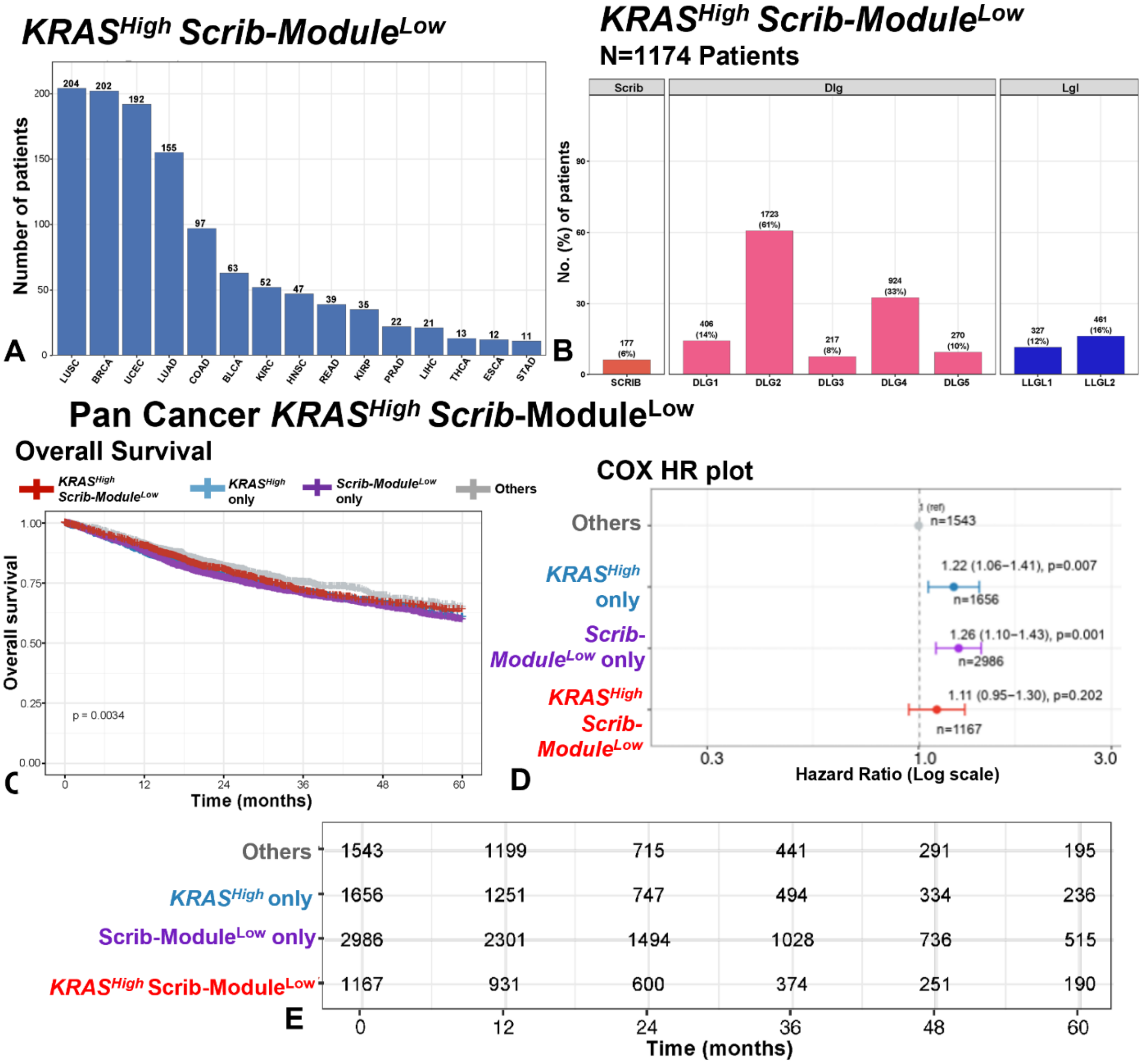


| | 0 | 12 | 24 | 36 | 48 | 60 |
|---|---|---|---|---|---|---|
| Others | 1543 | 1199 | 715 | 441 | 291 | 195 |
| $KRAS^{High}$ only | 1656 | 1251 | 747 | 494 | 334 | 236 |
| $Scrib\text{-}Module^{Low}$ only | 2986 | 2301 | 1494 | 1028 | 736 | 515 |
| $KRAS^{High}$ $Scrib\text{-}Module^{Low}$ | 1167 | 931 | 600 | 374 | 251 | 190 |

**E** Time (months)

Rai et.al., FIGURE S7

**Figure S7**: **Pan-cancer analyses of $KRAS^{High}$ $SCRIB\text{-}Module^{Low}$ patients**. (A) Bar chart represents $KRAS^{High}$ $SCRIB\text{-}Module^{Low}$ patients distributed across different cancer types. (B) Bar chart shows the alteration in expression of each individual *Scribble-Module* for the *Scrib, Dlg* and *Lgl* gene families. (C) Kaplan–Meier plot representing pan-cancer overall survival over 5 years across the stratified patient groups.(D) Forest plot shows hazard ratios (HR) from a Cox proportional-hazards model with the Other group (neither $KRAS^{High}$ *nor* $Scrib^{Low}$) as reference. The vertical dashed line indicates HR=1 and the X-axis is plotted on a log scale. (E) Risk table shows the number of patients remaining at risk in each group at 12-month intervals over a five-year timeline.

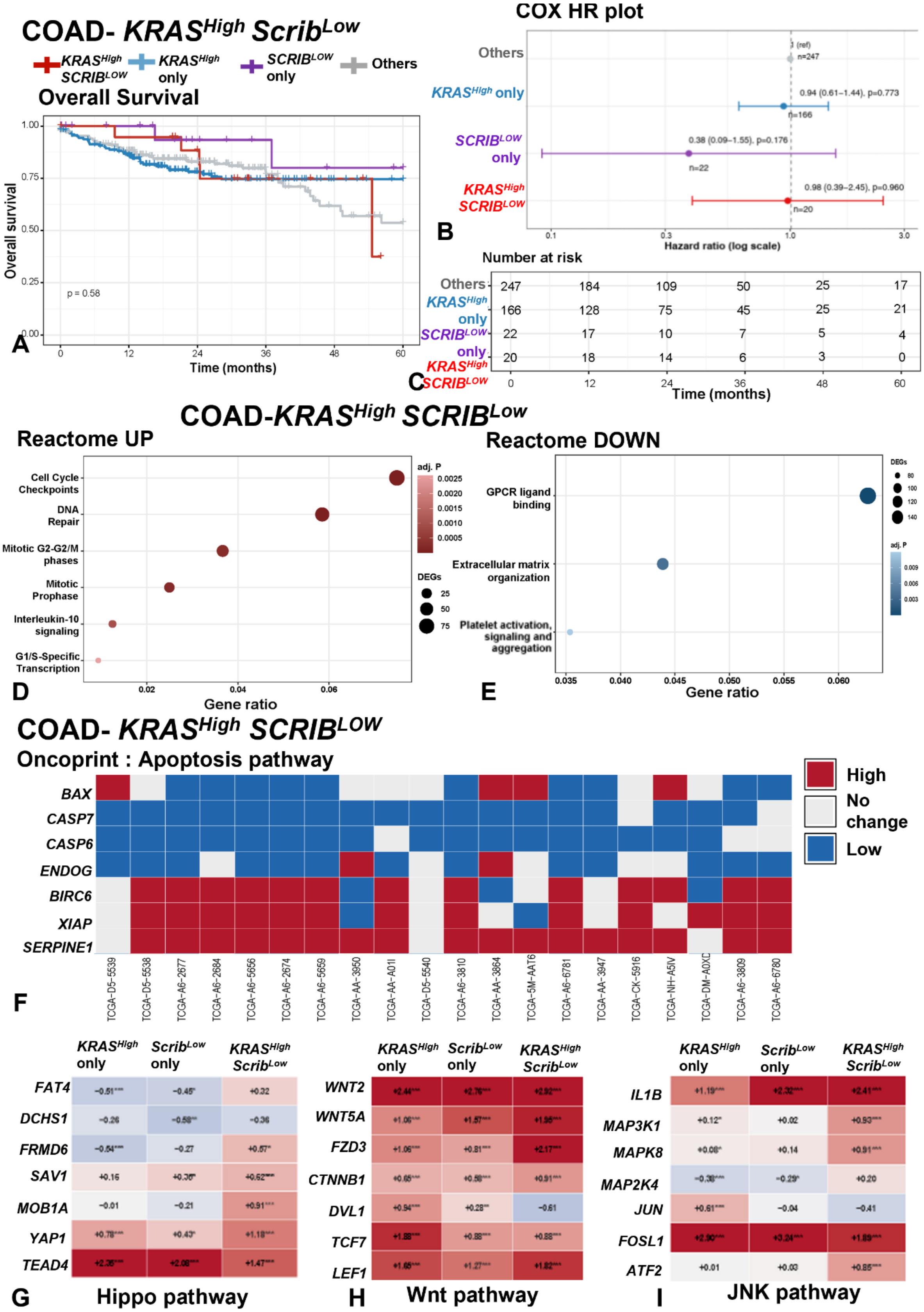



Rai et.al., FIGURE S8

**Figure S8**: **Analyses of the COAD $KRAS^{High}$ $SCRIB^{Low}$ cohort.** (A) Kaplan–Meier plot depicts overall survival over 5 years across the stratified TCGA-COAD patient groups, log-rank p=0.58. (B) Forest plot shows hazard ratios (HR) from a Cox proportional-hazards model with the Other group (neither $KRAS^{High}$ *nor* $Scrib^{Low}$) as reference (n=247). The vertical dashed line indicates HR=1 and the X-axis is plotted on a log scale. (C) Numbers at Risk table shows the number of patients remaining at risk in each group at 12-month intervals over a five-year timeline. (D, E) Dot plots show Reactome pathway analysis for significantly over-represented biological processes in TCGA-COAD $KRAS^{High}$ $SCRIB^{Low}$ tumor samples relative to normal control tissues. (F) Oncoprint shows the direction of change of apoptosis pathway across each $KRAS^{High}$ $SCRIB^{Low}$ patient (G–I) Heatmaps show normalized fold change (transcriptomic expression level) across the stratified TCGA-COAD patient groups: $KRAS^{High}$ only, $SCRIB^{Low}$ only, and $KRAS^{High}$ $SCRIB^{Low}$, each relative to normal control tissue. Heatmaps show genes from specific pathways: (G) Hippo pathway, (H) WNT pathway and (I) JNK pathway. Color scales depict relative gene expression value (red is upregulated, blue is downregulated). Asterisks indicate levels of statistical significance: $*=p<0.05$, $**=p<0.01$, and $***=p<0.001$.

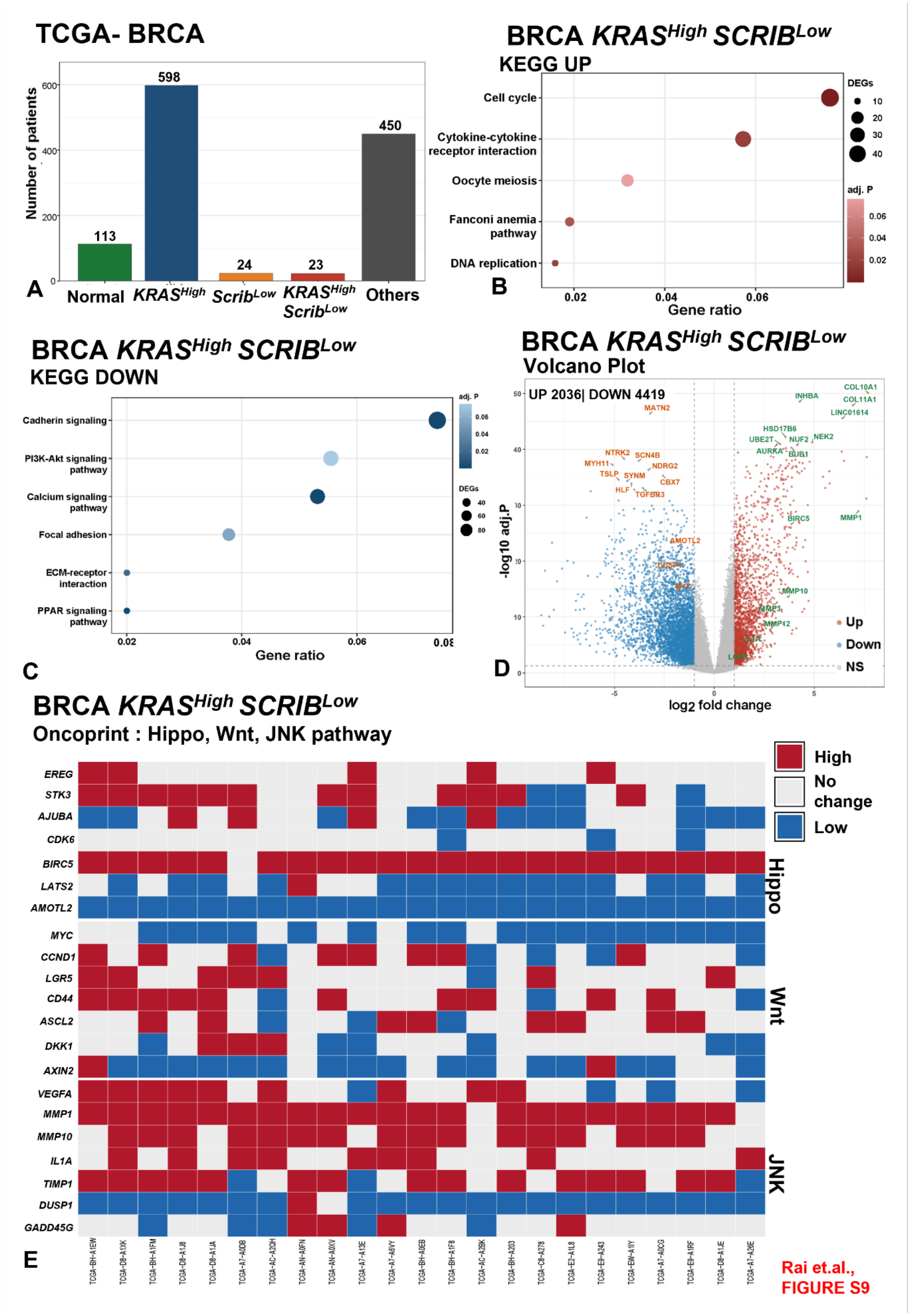



**Figure S9**: **Analyses of YAP, WNT and JNK activity in the BRCA $KRAS^{High}$ $SCRIB^{Low}$ cohort.** (A) Bar chart shows stratification among the TCGA-BRCA cohort showing (i)

$KRAS^{High}$, (ii) $SCRIB^{Low}$, (iii) $KRAS^{High}$ $SCRIB^{Low}$, (iv) Other (*neither* $KRAS^{High}$ *nor* $SCRIB^{Low}$), and (v) Normal patients. (B, C) Dot plots show KEGG pathways analysis for significantly over-represented biological processes comparing $KRAS^{High}$ $SCRIB^{Low}$ tumor samples to normal control tissues. Dot position on the X-axis represents the gene ratio, dot size represents the number of DEGs contributing to that pathway. (D) Volcano plot shows the DEGs (upregulated and downregulated) between $KRAS^{High}$ $SCRIB^{Low}$ tumor samples and normal control tissues from the TCGA-BRCA cohort. The horizontal dashed line represents an adjusted p-value threshold of $<0.05$, and the vertical dashed lines indicate a $\log_2$ Fold Change $|>1|$ threshold. DEGs are represented on the plot with red dots showing statistically significantly upregulated genes, blue dots showing statistically significantly downregulated genes, and white dots representing no statistical significance. Biologically relevant genes are labelled in green (upregulated) and orange (downregulated). (E) Oncoprint shows the direction of change of target genes from three specific pathways (YAP, WNT and JNK) for each $KRAS^{High}$ $SCRIB^{Low}$ patient (n=23) in the TCGA-BRCA cohort. Each column represents one patient and each cell is compared relative to matched normal tissue as High (red), No change (gray) or Low (blue).

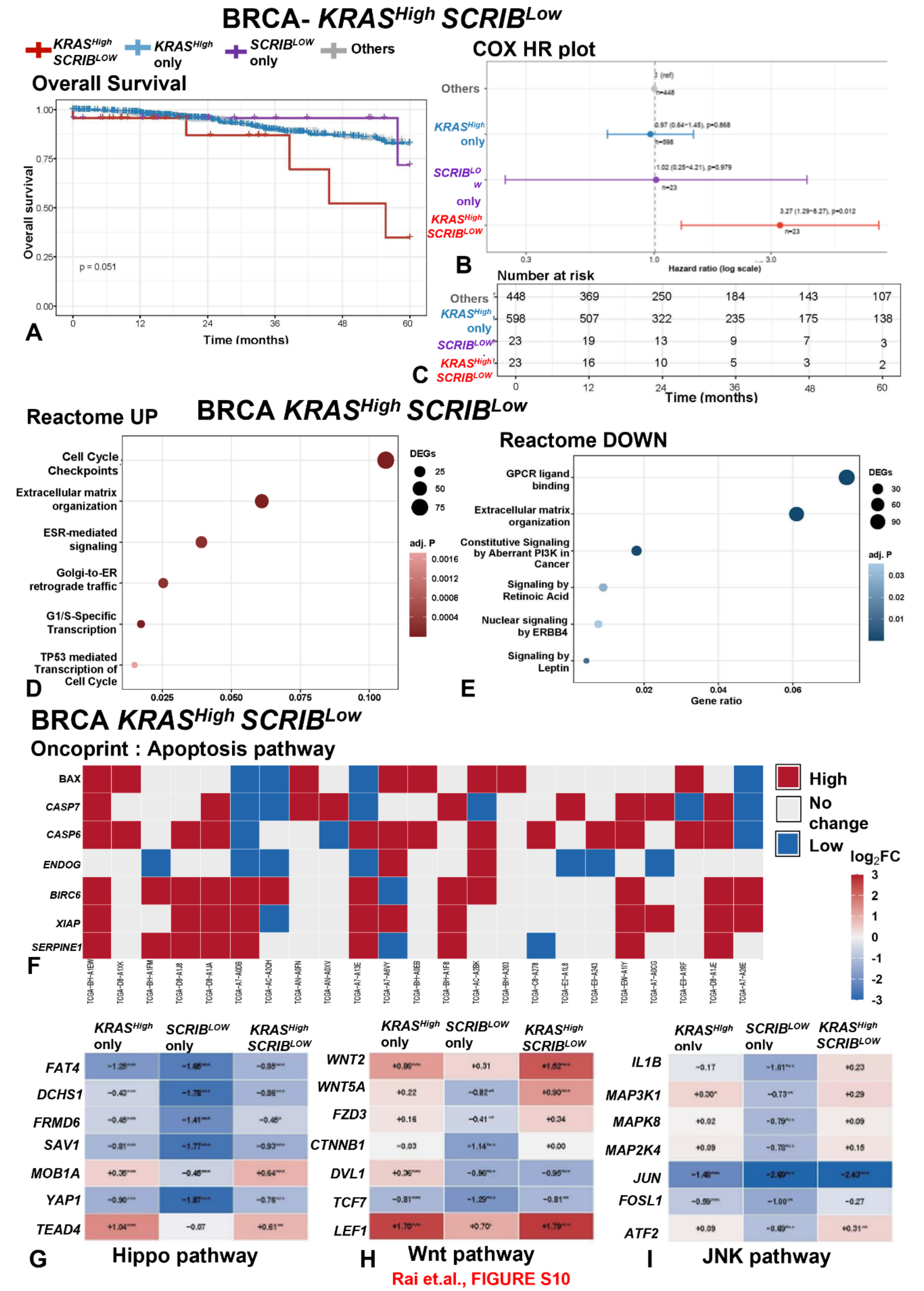



**Figure S10**: **Analysis of BRCA $KRAS^{High}$ $SCRIB^{Low}$ cohort.** (A) Kaplan–Meier plot depicts overall survival over 5 years across the stratified TCGA-BRCA patient groups, log-rank p=0.58. (B) Forest plot shows hazard ratios (HR) from a Cox proportional-hazards model with the Other group (*neither* $KRAS^{High}$ *nor* $SCRIB^{Low}$) as reference (n=247). The vertical dashed line indicates HR=1 and the X-axis is plotted on a log scale. (C) Numbers at Risk table shows the number of patients remaining at risk in each group at 12-month intervals over a five-year period. (D, E) Dot plots show Reactome pathway biological processes that are significantly over-represented in TCGA-BRCA $KRAS^{High}$ $SCRIB^{Low}$ tumor samples relative to normal control tissues. (F) Oncoprint shows the direction of change of apoptosis pathway in each $KRAS^{High}$ $SCRIB^{Low}$ patient. (G–I) Heatmaps show normalized fold change (transcriptomic expression level) across the stratified TCGA-BRCA patient groups $KRAS^{High}$ only, $SCRIB^{Low}$ only, and $KRAS^{High}$ $SCRIB^{Low}$, each relative to normal control tissue. Heatmaps show genes from specific pathways: (G) Hippo pathway, (H) WNT pathway and (I) JNK pathway. Color scales depict relative gene expression value (red is upregulated, blue is downregulated). Asterisks indicate levels of statistical significance: $*$=$p<0.05$, $**$=$p<0.01$, and $***$=$p<0.001$.

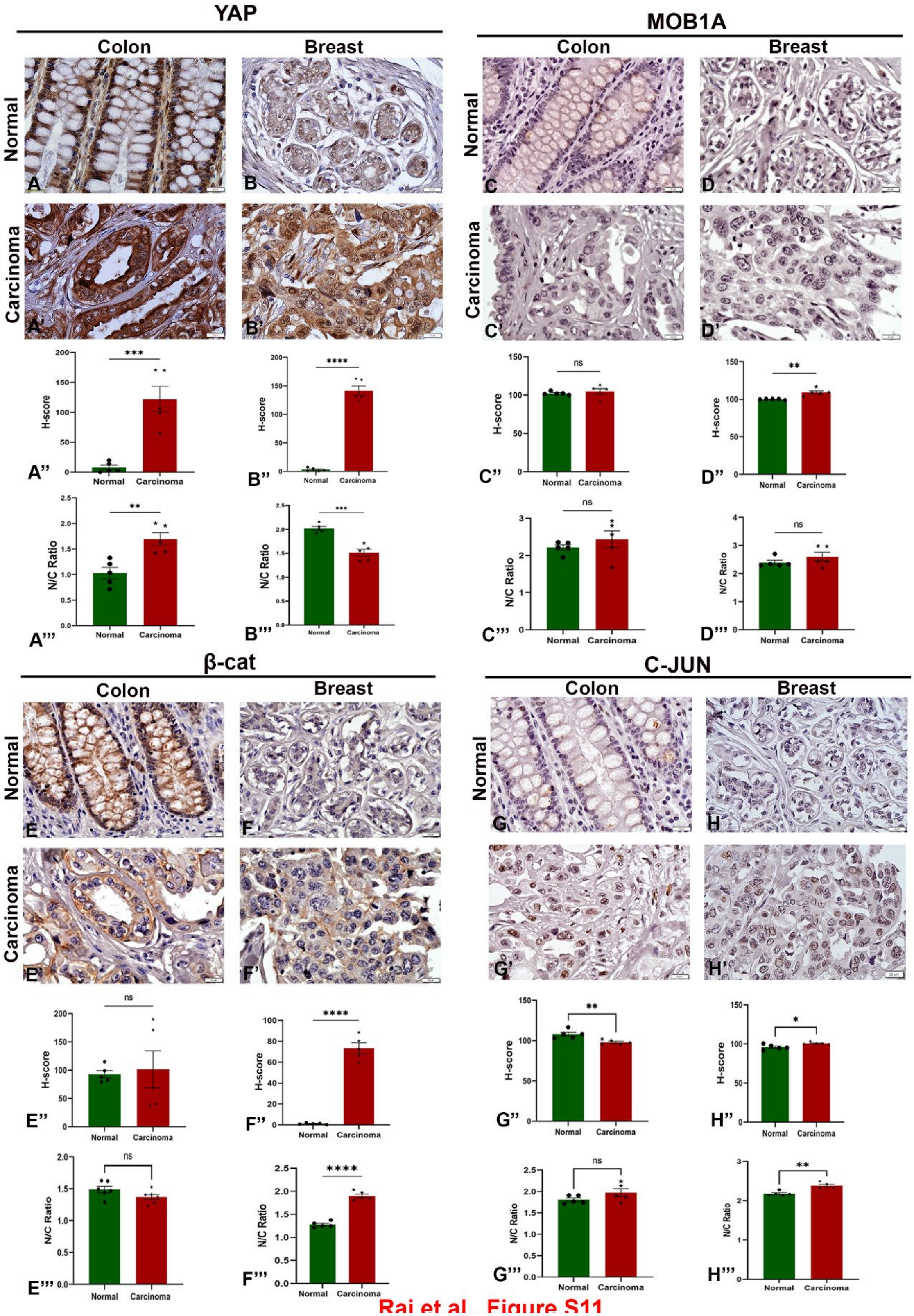


**Figure S11**: **Colon and Breast Invasive Carcinoma Biopsy Samples Show Upregulated YAP and ß-catenin expression**. Representative brightfield deconvoluted images of colon and breast cancer biopsy samples showing HRP-based IHC for indicated antibodies and counterstained with hematoxylin. (A-B) YAP expression patterns in normal and carcinoma tissues for (A–A’’’) colon adenocarcinoma and (B-B’’’) breast carcinoma. Bar graphs show comparison of total YAP expression (A’’, B’’) using histological score (H-score) between normal (green) and carcinoma (red) tissues, and (A’’’, B’’’) Nuclear-to-Cytoplasmic (N/C) YAP ratio. (C-D) Representative images showing MOB1A expression patterns in normal and carcinoma tissues for (C–C’’’) colon adenocarcinoma, and (D-D’’') breast carcinoma. Bar graphs show the analysis of total MOB1A expression using histological score (H-score) (C”, D”) between normal (green) and carcinoma (red) tissues, and (C’’’, D’’’) quantitative analysis of the Nuclear-to-Cytoplasmic (N/C) ratio. (E-F) Representative images showing β-cat expression patterns in normal and carcinoma tissues for (E-E’’’) colon adenocarcinoma, (F-F’’') and breast carcinoma. Bar graphs show the analysis of total β-cat expression using the histological score (H-score) (E”, F”) between normal (green) and carcinoma (red) tissues, and (E’’’, F’’’) quantitative analysis of the Nuclear-to-Cytoplasmic (N/C) ratio. (G-H) Representative images showing C-JUN expression patterns in normal and carcinoma tissues for (G–G’’’) colon adenocarcinoma, (H-H’’') and breast carcinoma. Bar graphs show the analysis of total C-JUN expression using the histological score (H-score) (G”, H”) between normal (green) and carcinoma (red) tissues, and (G’’’, H’’’) quantitative analysis of the Nuclear-to-Cytoplasmic (N/C) ratio. Data are presented as mean ± SEM. Statistical significance between groups was determined using Student's t-test: ns = (not significant), ∗=$p<0.05$, ∗∗=$p<0.01$, ∗∗∗=$p<0.001$, and ∗∗∗∗=$p<0.0001$.

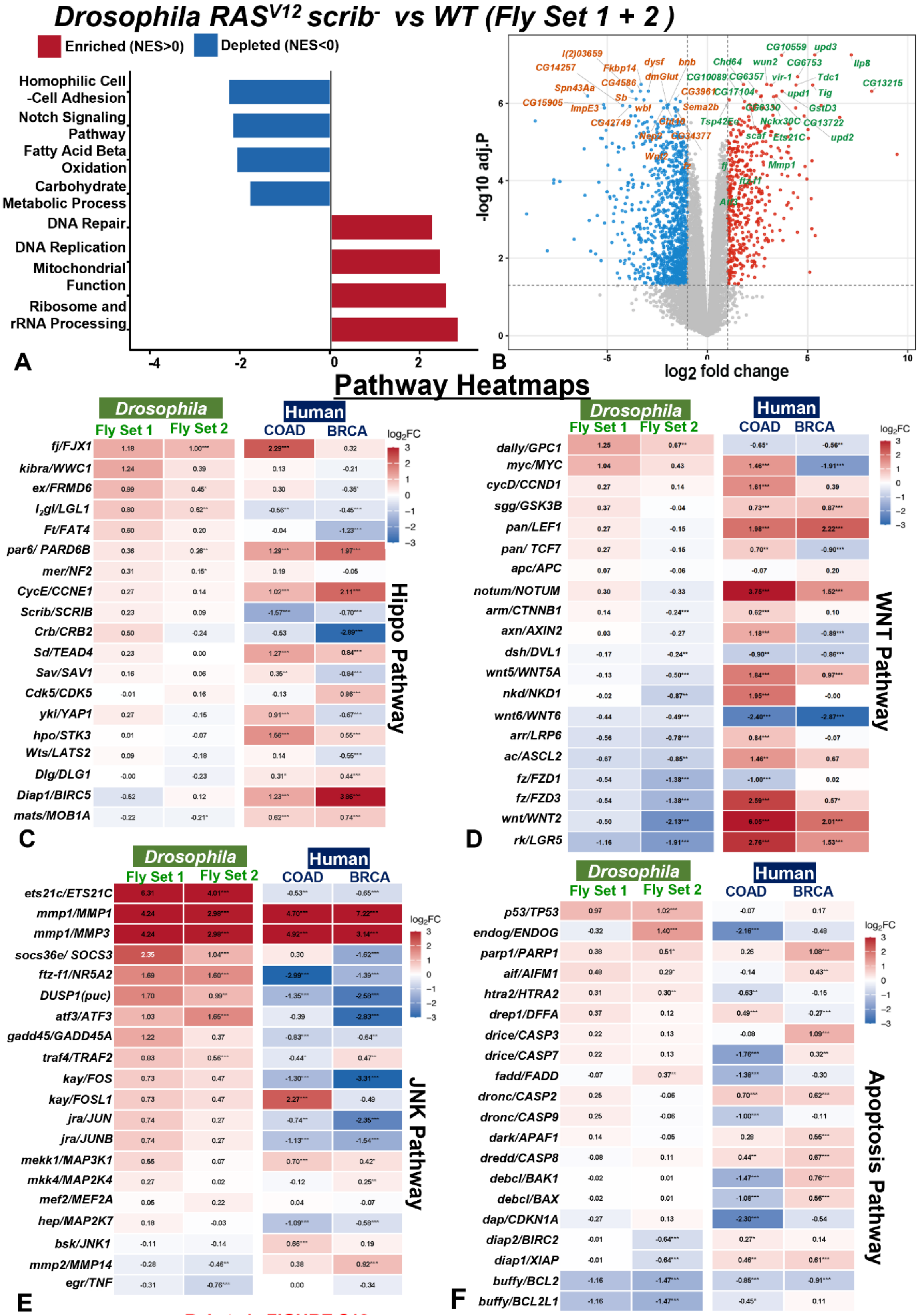


Rai et.al., FIGURE S12

**Figure S12**: ***Drosophila*** $\boldsymbol{Ras^{V12},scrib^{2}}$ **transcriptome reveals concordant signatures with TCGA-COAD and TCGA-BRCA cohort**. (A) The bar chart depicts the gene set enrichment analysis of *Drosophila* $UASRas^{V12},scrib^{-}$ tumors vs wild-type control, across both fly datasets (Fly Set 1 + Set 2) comprising GSE71354 and GSE65261 respectively. Bars represent the Normalized Enrichment Score (NES), with red indicating enriched gene sets (NES>0) and blue indicating the depleted genes (NES<0). (B) The volcano plot shows the DEG genes (upregulated and downregulated) in $UASRas^{V12},scrib^{-}$ tumors compared to wild-type control. The horizontal dashed line represents an adjusted p-value threshold of <0.05, while the vertical dashed lines reflect a $\log_2$ Fold Change |>1| threshold. DEGs are represented on the plot as red dots for statistically significantly upregulated genes, blue dots for statistically significantly downregulated genes, and grey dots for no statistical significance. (C-F) Heatmaps show normalized fold change (at the transcriptomic expression level) across four datasets (*Drosophila* set 1 (GSE71354), *Drosophila* set 2 (GSE65261), TCGA-COAD, and TCGA-BRCA) for (C) Hippo- , (D) WNT-, (E) JNK- and (E) Apoptosis pathways. Color scales represent relative gene expression value (red: upregulated, blue: downregulated). Asterisks indicate levels of statistical significance: ∗=p<0.05, ∗∗=p<0.01, and ∗∗∗=p<0.001.

#### Supplementary Tables

**Supplementary Table 1:** Fly stocks: Details about the ***Drosophila*** stocks used in this study.

**Supplementary Table 2:** List of *Drosophila* Antibodies used in this study with details included (Vendor, Cat. No., Dilution Used).

**Supplementary Table 3:** Reagents, solutions and antibodies for IHC on human biopsy samples.

**Supplementary Table 4: ST4_fly_human_orthologue_map**: Drosophila-human orthologue map used for all cross-species analysis.

**Supplementary Table 5: ST5_conserved_core_83_genes**: The 83-gene evolutionary conserved core and details about its cross-species concordance.

**Supplementary Table 6: ST6_DE_COAD_DoubleHit_vs_Normal**: List of differentially expressed genes in TCGA-COAD, double hit vs normal.

**Supplementary Table 7: ST7_DE_BRCA_DoubleHit_vs_Normal**: List of differentially expressed genes in TCGA-BRCA, double hit vs normal.

**Supplementary Table 8: ST8_DE_FlySet1_RasScrib_d7_vs_Normal**: List of differentially expressed genes in *Drosophila* Fly set 1 $Ras^{V12},scrib^{-}$ vs Wild-Type.

**Supplementary Table 9: ST9_DE_FlySet2_RasScrib_vs_Control**: List of differentially expressed genes in *Drosophila* Fly set 2 $Ras^{V12},scrib^{-}$ vs Wild-Type.

**Supplementary Table 10: ST10_GSEA_crossspecies_NES**: List of pathways in the cross-species analysis with their enrichment score.

**Supplementary Table 11: ST11_Enrichment_COAD**: List of pathways enriched in the over-representation analysis of TCGA-COAD $KRAS^{High}$ $SCRIB^{Low}$ cohort.

**Supplementary Table 12: ST12_Enrichment_BRCA**: List of pathways enriched in the over-representation analysis of TCGA-BRCA $KRAS^{High}$ $SCRIB^{Low}$ cohort.

**Supplementary Table 13: ST13_FlyGSEA_GO**: Result of the Gene Set Enrichment Analysis of the *Drosophila* $Ras^{V12},scrib^{-}$ tumor using the fly Gene Ontology Annotation.

#### Supplementary Methods:

**1. Fly strains and generation of MARCM clones**: All *Drosophila melanogaster* fly strains and transgenic lines used in this work are described in FlyBase (flybase.org) and were obtained from Bloomington *Drosophila* stock center unless specified otherwise. All flies were reared at 24°C in standard agar-yeast-cornmeal-molasses medium containing Tegosept and propionic acid. The fly stocks that were used in this study are: *y w eyFLP*; *FRT82B* (BL#5619), *UAS-*$Ras^{V12}$*/CyO* (BL#4847), *FRT82B* $scrib^{j7B3}$ (DGRC#111422), *FRT82B* $scrib^{2}$ [15], *UAS-pan.*$dTCF^{DN}$ *(II)* (BL#4784), $scrib^{dt6}$ (BL#29013), *FRT42D* $yki^{B5}$ [21], *Act>y+>GAL4* $UASGFP^{S65T}$*/Cyo* [23], *FRT82B TubGal80* [24], *FRT42D TubGal80* [24],, *w, hsFLP, UASGFP; FRT42D tubGAL80/CyO; TubGAL4 FRT82B, Tub GAL80/TM6C* (BL#86318). Appropriate genetic crosses were done to generate the fly stocks for our study (see, **Table 1**).

**Generation of MARCM clones:** Systematic genetic crosses were performed to produce GFP-marked *eyFLP*-mediated Mosaic Analysis with a Repressible Cell Marker (MARCM) clones in eye-antennal imaginal discs for (a) wild-type, (b) $Ras^{V12}$, (c) $scrib^{2}$ or (d) $Ras^{V12}$, $scrib^{2}$ or € experimental genotypes where Wg or Yki or both are blocked. Larvae were raised at 24°C in standard food and the wandering third-instar stage (120 hours AEL) larvae were dissected and processed.

| Table ST1: Fly stocks | | |
| --- | --- | --- |
| 1. | *y,w, eyFLP; +/+; FRT82B* | RRID: BDSC_5619 |
| 2. | *y,w, eyFLP;* $UASRas^{V12}$ */ CyO; FRT82B* | This study |
| 3. | *y,w,hsFLP; Sp/CyO; FRT82B* $scrib^{J7B3}$ */ TM6B* | This study |
| 4. | *w;+; UAS* $Ras^{V12}$ *FRT82B* $scrib^{2}$ */ TM6B* | This study |
| 5. | *y,w,hsFLP; Sp/CyO;* $UASRas^{V12}$ *FRT82B* $scrib^{2}$ */ TM6B* | This study |
| 6. | *y,w,hsFLP; UASpan.*$dTCF^{DN}$*/CyO;* $UASRas^{V12}$ *FRT82B* $scrib^{2}$ */ TM6B* | This study |
| 7. | *scrib[dt6] red[1] e[1]/TM3, Sb[1] Ser[1]* | RRID: BDSC_29013 |
| 8. | *w; FRT82B* $scrib^{j7b3}$ | RRID:DGRC# 111422 |
| 9. | *w; FRT82B* $scrib^{2}$ | 15 |
| 10. | *w[1118]; P{w[+mC]=UAS-Ras85D.V12}TL1* | RRID: BDSC_4847 |
| 11. | *UAS pan.*$dTCF^{DN}$ *(II)* | RRID: BDSC_4784 |
| 12. | *y,w,hsFLP; FRT42D* $yki^{B5}$*/CyO; TM3 / TM6B* | This study |
| 13. | *y,w,hsFLP; FRT42D* $yki^{B5}$*/CyO; FRT82B / TM6B* | This study |

| | | |
|---|---|---|
| 14. | *y,w,hsFLP; FRT42D* $yki^{B5}$*/CyO;* $UASRas^{V12}$ *FRT82B* $scrib^2$ */ TM6B* | This study |
| 15. | *AyGAL4, UAS-GFP*<br>*Act>y+>GAL4* $UASGFP^{S65T}$*/CyO* | 23 |
| 16. | *eyFLP; Act>y+>GAL4, UASGFP/CyO; FRT82B TubGal80 / TM6B* | This study |
| 17. | *w, hsFLP, UASGFP; FRT42D tubGAL80/CyO; TubGAL4 FRT82B, Tub GAL80/TM6C* | BL# 86318 |
| 18. | *y,w, eyFLP;* $UASpan.dTCF^{DN}$*, FRT42D* $yki^{B5}$*/CyO; FRT82B / TM6B* | This study |
| 19. | *y,w, eyFLP;* $UASpan.dTCF^{DN}$*, FRT42D* $yki^{B5}$*/CyO; TM3/TM6B* | This study |
| 20. | *y,w, eyFLP;* $UASpan.dTCF^{DN}$*, FRT42D* $yki^{B5}$*/CyO; UAS* $Ras^{V12}$ *FRT82B* $scrib^2$*/TM6B* | This study |
| 21. | *y,w,hsFLP;* $UASpan.dTCF^{DN}$*, FRT42D* $yki^{B5}$*/CyO; TM3/TM6B* | This study |

#### 2.Immunohistochemistry

**(a) IHC on *Drosophila* tissues:** Eye imaginal discs from third instar larvae at wandering stage or extended larvae stage were dissected in 1XPBS (phosphate buffered saline, pH-7.3), fixed for 20 minutes in 4% paraformaldehyde (PFA, Electron Microscopy Sciences, cat#15710) solution at room temperature (RT). The tissue was then 3 times for 10 mins each in 1XPBST (1XPBS + 0.2% Triton X-100, BP151), and blocked in PBSTN (PBST+ 2% Normal donkey serum) for 30 mins followed by incubation with primary antibody at 4 °C overnight. Next day, the samples were washed 3 times for 10 mins each in 1XPBST, incubated in appropriate secondary antibodies for 2 hours at RT, and washed 3 times for 10 mins each. The tissues were finally mounted in Vectashield Antifade Mounting medium (H-1000, LOT-ZF1104, Vector Laboratories Inc RRID:AB_2336789). The primary antibodies used in this study are listed in Table 2.

Table ST2: List of *Drosophila* Antibodies

| | Primary Antibody | Vendor, Catalogue Number | Dilution used |
|---|---|---|---|
| 1. | mouse anti-DLG | DSHB Cat# 4F3 anti-discs large, RRID:AB_528203 | 1:100 |

| | | | |
|---|---|---|---|
| 2. | mouse anti-Wingless | DSHB Cat# 4d4, RRID:AB_528512 | 1:200 |
| 3. | mouse anti-MMP1 | DSHB Cat# 5H7B11, RRID:AB_579779 | 1:200 |
| 4. | rat anti-DE-cadherin | DSHB Cat# DCAD2, RRID:AB_528120 | 1:100 |
| 5. | rabbit anti-pJNK | Cell Signaling Technology Cat# 9252, RRID:AB_2250373 | 1:250 |
| 6. | rabbit anti-Dcp1 | Cell Signaling Technology Cat# 9578, RRID:AB_2721060 | 1:100 |
| 7. | mouse anti-DIAP1 | Dr. B. Hayes | 1:250 |
| 8. | mouse anti-Armadillo | DSHB Cat# N2 7A1 ARMADILLO, RRID:AB_528089 | 1:250 |
| 9. | Rabbit anti-phophoHistone H3 | Cell Signaling Technology Cat# 3377, RRID:AB_1549592 | 1:250 |
| 10. | Rabbit anti-Yorkie | ThermoFisher (this study) | 1:1500 |
| 11. | Guinea pig anti-Scribble | Dr. David Bilder | 1:200 |
| | **Secondary Antibody** | **Vendor, Catalogue Number** | **Dilution used** |
| 12. | donkey Cy3-conjugated anti-mouse IgG | Jackson ImmunoResearch Labs Cat# 715-166-151, RRID:AB_2340817 | 1:250 |
| 13. | donkey Cy3-conjugated anti-rabbit IgG | Jackson ImmunoResearch Labs Cat# 711-165-152, RRID:AB_2307443 | 1:250 |
| 14. | donkey Cy5-conjugated anti-rabbit IgG | Jackson ImmunoResearch Labs Cat# 711-175-152, RRID:AB_2340607 | 1:250 |
| 15. | donkey Cy3-conjugated anti-guinea pig IgG | Jackson ImmunoResearch Labs Cat# 706-165-148, RRID:AB_2340460 | 1:200 |
| 15. | donkey Alexa Fluor 647-conjugated anti- rat IgG | Jackson ImmunoResearch Labs Cat# 712-606-153, RRID:AB_2340696 | 1:250 |

**(b) IHC on TissueArray:** The protocol for staining the tumor samples in the Tissue Array sections was modified from manufacturer’s recommended protocol (TissueArray.com LLC) and is described briefly below:

1. Tissue array slides were kept at room temperature for 60 min.
2. Tissue array slides were immersed in Histo-Clear for 6 min, repeat once in new Histo-Clear for 6 min.

3. Tissue array slides were immersed in 100% ethanol for 3 min then in 95% ethanol for 3 min, 70% ethanol for 3 min, 50% ethanol for 3 min (v/v in $dH_2O$).
4. The slides were immersed in the water.
5. The slides were then immersed in 1X R buffer and Heat-induced epitope retrieval (HIER) using the 2100 Antigen Retriever according to the manufacturer’s protocol.
6. The slides were incubated with peroxidase block (BLOXALL) for 10 min at RT.
7. The slides were washed in 1X PBS for 2mins and then in 1XPBST for 5mins.
8. The slides were incubated for 20 mins with Normal Horse serum, 2.5%.
9. The slides were incubated in the primary antibody at 4 °C overnight.
10. The slides were washed in 1XPBST for 5mins twice.
11. The slides were incubated for 30 mins with ImmPRESS Reagent at RT.
12. The slides were washed again in 1XPBST for 5mins twice.
13. The slides were incubated in freshly prepared HRP-ImmPACT DAB solution (1:1 Chromogen:Diluent) for 10 mins.
14. The slides were counterstained with hematoxylin for 2 mins and then rinsed in water 5 min.
15. The slides were dehydrated with a reverse gradient of ethanol: 50% EtOH 1× 2 min → 70% EtOH 1× 2 min → 95% EtOH 1x 2 min → 100% EtOH 1× 2min.
16. The slides were finally mounted using VectaMount Express Mounting medium and imaged.

The list of reagents and antibodies used for IHC studies on human cancer samples are listed in Table 3.

| Table ST3: Reagents, solutions and antibodies for IHC on human biopsy samples: | | |
| --- | --- | --- |
| 1. | Histo-Clear II (xylene substitute) | National Diagnostics, Atlanta, Georgia, USA. Order No.-HS-202 |
| 2. | Ethanol series: 100%-50% (v/v in $dH_2O$) | Thermo-Scientific-Cat No.#-61509-5000 |
| 3. | Phosphate-buffered saline (PBS; 1×) and PBST (PBS + 0.05% tritonX) | Made following standard formula for buffer reagents (Sambrook and Russell, 2001) |
| 4. | BLOXALL (Endogenous peroxidase block) | Vector Laboratories Inc. Cat no.#SP-6000-100, RRID:AB_2336257 |
| 5. | Normal Horse serum, 2.5% | Vector Laboratories Inc. Cat no.#30021, RRID:AB_2336618 |
| 6. | ImmPRESS HRP Universal polymer kit, Peroxidase (Horse Anti-Mouse/Rabbit IgG) | Vector Laboratories Inc. Cat no.#MP-7500, RRID:AB_2336534 |
| 7. | DAB substrate kit (ImmPACT DAB, EqV Chromogen, Diluent) | Vector Laboratories Inc. Cat no.#30107, 30091, RRID:AB_2336521 |

| | | |
|---|---|---|
| 8. | Vector hematoxylin | Vector Laboratories Inc. Cat no.#H-3401, RRID:AB_2336842 |
| 9. | VectaMount Express Mounting medium | Vector Laboratories Inc. Cat no.#H-5700 |
| 10. | Aqua hold2 | Scientific device Laboratory, Plaines, IL, USA. Cat no.#9804-02 |
| 11. | R Universal buffer (RU-buffer) | Electron Microscopy Sciences, PA, USA Cat No.#-62706-13 |
| 12. | 2100 Antigen Retriever buffers | Electron Microscopy Sciences, PA, USA |
| 13. | Rabbit anti-YAP (D24E4) | 1:100 (Cell Signaling Technology Cat# 8418, RRID:AB_10950494) |
| 14. | Rabbit anti-β catenin (D10A8) | 1:100 (Cell Signaling Technology Cat# 8480, RRID:AB_11127855) |
| 15. | Rabbit anti-Mob1 (E1N9D) | 1:100 (Cell Signaling Technology Cat# 13730, RRID:AB_2783010) |
| 16. | Rabbit anti-C-jun (60A8) | 1:50 (Cell Signaling Technology Cat# 9165, RRID:AB_2130165) |

#### 3. Image Acquisition and Processing

*Drosophila* samples were imaged on Olympus FluoView confocal microscope (Olympus FV3000) with Plan-Apochromat 20X and 40X and 60X objectives, and the FV10-ASW 4.0 software. All images are acquired under identical magnification, laser power, offset and gain and at 1024 x 1024 pixels. The Z-stack projections were extracted through the full depth of the clones. Scanned images were processed and quantified in ImageJ2/Fiji (RRID:SCR_002285)[26]. For tissue array samples Olympus BX53 Epifluorescence Microscope with an Olympus DP23M camera was used and normal and carcinoma samples were imaged under identical illumination and white-balance settings. Scanned tissue sample images were analyzed using QuPath (Quantitative Pathology & Bioimage Analysis; RRID:SCR_018257) software[27]. In each 40X image (n=5) regions of interest (ROIs) were selected using the brush tool manually to annotate epithelial regions in the field (to separate these from stromal and other cell types). In normal samples the ROIs were labelled as ‘Normal Epithelium’ and in carcinoma samples ROIs were labelled as ‘Tumor’. The final figures were made using Adobe Photoshop 2026.

#### 4. Image Quantification

For *Drosophila* IHC: each image was calibrated by setting pixel width and height to 0.621µm and voxel depth to 1.37µm, ensuring volumes were calculated in $µm^3$. Each Z-stack was smoothed using 3D-Gaussian blurs ($\sigma = 2$ in X, Y, Z). We used the 3D Objects Counter (3D ImageJ Suite, RRID:SCR_017066) plug-in in Fiji Image J2 (RRID:SCR_002285) (34,35) for quantifying tumor volume, and DCP1 positive cell count. GFP labeled clones were thresholded using a consistent automatic method (Otsu) and tumor volumes were measured using the 3D Objects Counter (3D ImageJ Suite; RRID:SCR_017066). For DCP1 positive cells, the DCP1 channel was used with the same calibrated Z-stacks and DCP1 objects were counted using the 3D object counter plugin. To analyze the fluorescence intensity of Wg, pJNK, Armadillo, and DIAP1, .oir files were opened in Fiji/ImageJ2 using Bio-Formats, channels were split, and full Z-stacks were transformed to 2D pictures using average intensity Z-projection. GFP-positive clones were segmented using Otsu thresholding and particle-size filtering, and the mean signal intensity was calculated by redirecting clone masks to the relevant staining channel. The intensity of the Wg inside the clones was compared to that of the neighboring tissue. The neighboring regions were created using the dilate (10pixels) function around the GFP clone mask and subtracting the original clone mask, resulting in a ring-shaped region around each clone. The mean fluorescence intensity in both GFP-positive clones and neighboring tissue was calculated and normalized using a clone-to-neighbor ratio (Fig. 1). Arm (Fig.S4), MMP1 (Fig.5), and DIAP1 (Fig.2, S1) average intensity was measured inside GFP-positive clones by redirecting the clone mask to the corresponding staining channel and the average integrated intensity within the clone region was recorded. For tissue array samples: Each individual cell in the annotated ROIs was identified using the cell detection tool available in the QuPath software based on nuclear hematoxylin staining (Fig. 7, S12). The following settings were applied for all the images: background radius (15px), median filter radius (0px), Sigma (1.5), Minimum area (20px2), Maximum Area (1000px2), cell expansion (5px). The expression of proteins (e.g., YAP, B-cat) was quantified by measuring the mean Optical Density (OD) of the DAB (brown) chromogen within each detected cell. After Cell detection cells were classified using the ‘set cell intensity classification tool’ into four categories based on cytoplasmic and nuclear DAB OD intensity using the following thresholds: Negative (0): $OD < 0.3$, Weak Positive (1+): $0.3 \leq OD < 0.5$, Moderate Positive (2+): $0.5 \leq OD < 0.7$, Strong Positive (3+): $OD \geq 0.7$. Further, H-score score was calculated for each annotated ROI in each image to analyze protein expression using the formula: {H-Score = (1X% Weak) + (2 X% Moderate) + (3 X%Strong)}. To analyze the nuclear localization of proteins (nuclear translocation), the Nucleus-to-Cytoplasm (N/C) ratio was calculated. For each cell detected in each annotated ROIs the mean Nucleus: DAB OD was divided by Cytoplasm: mean DAB OD. For each image, the average N/C ratio was calculated. A ratio more than 1.0 indicates predominant nuclear localization, while a ratio less than 1.0 indicates cytoplasmic retention. The mean of annotated ROI for each image in Normal and Carcinoma group is used to display the data.

#### 5. Quantitative reverse-transcription PCR

RNA was extracted from the eye imaginal discs of third-instar larvae of flies in cold 1XPBS and stored in Trizol at-80 °C using the ZYMO RNA Clean and Concentrator Kit (Cat No.# R1050). cDNA was synthesized from 500 ng/ul of RNA using First-strand cDNA synthesis kit (Cytiva, Danaher Corporation, Washington, DC, USA, Cat No.#27926101). Further qRT-PCR reaction was performed in triplicate per sample using the iQ SYBR Green Supermix (Bio-Rad Laboratories, Hercules, CA USA Cat No.# 1708882) on an iCycler iQ™ Real-Time PCR Detection System (Bio-Rad Laboratories, Hercules, CA USA). Three technical and three biological repeats were performed for each experiment, and the fold change was calculated using the CT method ($2^{-\Delta\Delta CT}$ method) with *GAPDH* as the internal reference gene and FRT82B as the wild type-control.

**6. Statistical analyses and quantification of data:** The immunohistochemistry data was analyzed using the GraphPad Prism 9.0 software (RRID:SCR_002798). Statistical significance was calculated using the ordinary one-way ANOVA test for DIAP1, Arm, DIAP1, pJNK and two-way ANOVA test for Wg, DCP1 and PH3 followed by Tukey’s multiple-comparisons post hoc test. A P value $< 0.05$ was considered significant. Graphs were plotted using the Graph Pad Prism 9.0 software. For tissue arrays H-score, N/C ratio, unpaired Student's t-test was used to assess the statistical significance between the Tumor and Normal groups. For 1+, 2+, 3+ and Positive and Negative cells Two-way ANOVA with Post hoc Sidák correction was used. Statistical significance was defined as a p-value of less than 0.05. For qRT-PCR, we used an unpaired t-test. A P value $< 0.05$ was considered significant.

#### 7. Bioinformatics Methods

##### 1. Data Acquisition and Processing

TCGA data: The RNA-seq (Transcriptomic profile) and clinical information metadata for cancer cohorts were downloaded from The Cancer Genome Atlas (TCGA) by using the Bioconductor package TCGAbiolinks (v2) in R program (v4.6.1). Raw read counts were retrieved through the GDC harmonized STAR-Counts workflow (GRCh38/hg38). An initial pan-cancer survey spanned all 32 TCGA cohorts (TCGA-LAML excluded as it contains no solid-tissue normal samples) ($n = 10,898$ samples). The cancer cohorts containing less than five solid-tissue samples were excluded as it cannot yield a stable normal mean and standard deviation. Ultimately, 18 cohorts were established and designated as the pan-cancer cohort ($n = 7,385$ samples), encompassing: breast invasive carcinoma (BRCA), colon adenocarcinoma (COAD), esophageal Carcinoma (ESCA), glioblastoma multiforme (GBM), head and neck squamous cell carcinoma (HNSC), cholangiocarcinoma (CHOL), bladder urothelial carcinoma (BLCA), kidney renal clear cell carcinoma (KIRC), kidney renal papillary cell carcinoma (KIRP), kidney chromophobe (KICH) liver hepatocellular carcinoma (LIHC), lung adenocarcinoma (LUAD), lung squamous cell carcinoma (LUSC), prostate adenocarcinoma (PRAD), rectum adenocarcinoma (READ), stomach adenocarcinoma (STAD), thyroid carcinoma (THCA) and uterine corpus endometrial carcinoma (UCEC). Genes with fewer than 10 counts were removed. Patient classification and the oncoprints were computed from log(TPM + 1) values obtained from the GDC tpm_unstrand assay. Each gene was evaluated per patient as a z-score relative to the normal samples of the same cohort (high at $z > +1$ SD, low at $z < -1$ SD, unchanged at $z=0$). Differential expression was performed on raw counts using TMM normalization followed by limma-voom, and the plotted effect sizes and reported adjusted P-values come from a single model. Variance-stabilizing transformation (VST; DESeq2 v1) was used to generate module-level pathway-activity scoring matrices. The survival study was performed using clinical metadata (vital status, days until death, and days to last follow-up).

*Drosophila* data: Two previously published *Drosophila* RNA-seq datasets were re-analyzed. Dataset 1 (GSE71350, a subseries of SuperSeries GSE71354) includes single libraries per condition, profiled in eye-antennal disks: FRT82B control, $Ras^{V12}$, and $Ras^{V12}$, $scrib^2$ at 7 and 11 days AEL. A total of 10,420 genes with at least 10 counts in at least one library were kept, and the fold changes between contrasts were kept the same by applying the same TMM normalization to all libraries. Due to one library per condition, within-group variance cannot be evaluated, hence adjusted P-values were set to missing and the dataset was thresh-holded on fold change alone. Cross-species studies were based on the day 7 $Ras^{V12}$, $scrib^2$ compared to control. Dataset 2 (GSE65261) includes four biological replicates for $Ras^{V12}$, $scrib^2$ and FRT82B control, in addition to two-replicate $Ras^{V12}$ samples utilized for the module-specific comparison. Raw counts from the DEE2 repository were re-quantified, filtered with edgeR's filterByExpr (11,130 of 17,559 genes remained), TMM-normalized, and fitted with limma-voom, as with the TCGA cohorts, so both species were ranked equally for cross-species analysis.

<u>2. Patient Stratification</u>: Patients were put into groups based on $\log_2(\text{TPM} + 1)$ expression and somatic mutation calls, with each group working on its own. Expression cut-offs for *KRAS* and *SCRIB* were based on solid-tissue samples from that group. Sample was considered $KRAS^{High}$ if its expression was higher than the normal mean + 1 SD and if it had any of 19 canonical activating *KRAS* substitutions at codons 12, 13, or 61 (p.G12A/C/D/F/R/S/V, p.G13A/C/D/R/S/V, p.Q61E/H/K/L/P/R). Additionally, sample was $SCRIB^{Low}$ if its expression was lower than the normal mean − 1 SD and if its expression was lower than the normal mean − 1 SD and if it had any mutated *SCRIB* variant has non-silent mutation. Each sample was then assigned to one of five groups: Normal, $KRAS^{High}$ only, $SCRIB^{Low}$ only, both $KRAS^{High}$ $SCRIB^{Low}$, or Other Tumor. One sample per patient was kept, prioritizing the most severe class and the lowest barcode. All tumor group comparisons excluded normal samples.

Polarity-module classification: The three apical–basal polarity complexes were defined as gene modules: the *Scribble module (SCRIB, DLG1–DLG5, LLGL1, LLGL2* ; 8 genes), the Crumbs module (*CRB1, CRB2, CRB3, MPP5, PATJ, MPDZ, LIN7A*; 7 genes) and the PAR module (*PARD3, PARD3B, PARD6A, PARD6B, PARD6G, PRKCI, PRKCZ, CDC42*; 8 genes). Each gene was assigned its own cut-off by the rule above (cohort normal mean − 1 SD), and a module was called low in a given tumor if at least two of its genes fell below their cut-offs. Three nested definitions of polarity loss were then carried forward: *SCRIB*-gene-low ($SCRIB^{Low}$ ; the single-gene criterion used in the primary classification), Scribble-module-low ($SCRIB\text{-}module^{Low}$; the 8-gene Scribble module low), and polarity-module-low ($\text{Polarity-module}^{\text{Low}}$; at least two of the three complexes low).These classifications were combined with $KRAS^{High}$ and is stated explicitly.

<u>3. Differential Expression</u>: Differential expression analysis was performed based on the raw STAR counts within each cohort. A gene was only kept if it had 10 or more counts in at least as many samples as it was in the smaller group. In variance-stabilized matrices, genes that had zero counts in all samples were excluded. The raw counts were then TMM-normalized with edgeR, then transformed using limma-voom under a design matrix that included a group factor. A linear model was fitted with a comparator group as the reference level. Empirical Bayes moderation was applied using eBayes. Differentially expressed genes (DEGs) were defined as those with |log2 fold change| > 1 and Benjamini-Hochberg adjusted p-value < 0.05. In each cohort $KRAS^{High}$ only, $SCRIB^{Low}$ was compared against matched normal samples. Volcano plots represent the log2 fold change (X-axis) in relation to the negative log10 corrected P-value (Y-axis) derived from these DEGs.

<u>4. Functional and gene-set enrichment analysis</u>: Genes with differential expression were categorized by direction and assessed independently to assess if the term is up- or downregulated. Gene symbols were mapped with Entrez identifiers. Enrichment analysis was performed using clusterProfiler for Gene Ontology Biological Process and KEGG, and ReactomePA for Reactome, applying Benjamini–Hochberg correction with a significance threshold of $P < 0.05$; Gene Ontology results were further refined at $q < 0.20$. To ensure that pathways with genes exhibiting small directional changes were not neglected, gene-set enrichment analysis was simultaneously performed on all evaluated genes, ranked by the limma moderated t-statistic, utilizing the gseKEGG and gsePathway functions from clusterProfiler and ReactomePA. A positive or a negative normalized enrichment value signifies synchronized upregulation and downregulation simultaneously.

Cross-Species pathway concordance: Gene set enrichment was recalculated uniformly over all four datasets with fgsea across the Hallmark and KEGG collections (236 sets) for the four-way comparison, limiting to 15 to 500 genes. The rankings for *Drosophila* dataset used the log2 fold change projected onto human orthologues (averaged over many-to-many), and the ranks for TCGA dataset used the limma moderated t-statistic. Note that normalized enrichment score magnitudes are not comparable between species, and only the direction was interpreted. A pathway was considered concordant if its normalized enrichment score had the same sign in all four columns. Since the test is direction rather than significance, no false-discovery threshold was used.

<u>5.Orthologue mapping and cross-species comparison</u>: *Drosophila* genes were mapped to human orthologues utilizing the babelgene package (v22.9), which provides a stable consensus of the HGNC Comparative Orthology Prediction (HCOP) resource. Fold changes were averaged across all pairings of fly-human gene pairs for ranking. For the curated pathway figures, a curated set of 99 fly–human pairs were used in addition, since several of the fly symbols wg, egr and puc among them are absent from babelgene. Conserved genes were identified by intersecting differentially expressed gene sets from fly and human datasets after orthologue projection. All four datasets had |log2 fold change| > 1 and Benjamini-Hochberg adjusted $P < 0.05$, the only datasets with estimable P-values.

A gene was considered concordant if the joint fly estimate agreed in sign with both human cohorts or if any orthologue of the fly gene matched the sign.

<u>6. Pathway-activity scoring</u>: Variance-stabilized expression measured module activity. To make COAD and BRCA scores comparable, they were concatenated into a single matrix and transformed in one blind VST call. Separate transformations would learn distinct mean–variance correlations and make the two cohorts incommensurable. A module score is the average value of all the genes in a module that are stable across different samples. Module scores were represented as the log2 variation from the respective solid-tissue normals of each cohort, indicating that a score of zero signifies no distinction from normal tissue, hence nullifying the baseline difference between colon and breast. Cohorts were evaluated using a two-sided Wilcoxon rank-sum test.

<u>7.Survival Analysis</u>: Kaplan-Meier overall survival graphs were generated using the survminer and survival packages and compared by log-rank test. The graphs were capped at five-years and solid-tissue normal samples were not included as they are not healthy controls but samples from the same patients with tumor samples. The patients were categorized into mutually exclusive group with the polarity criteria ($Scrib^{LOW}$ only, $SCRIB\text{-}module^{Low}$ only and $Polarity\text{-}module^{Low}$ only), $KRAS^{High}$ only, Other tumors, and both lesions ($KRAS^{High}$ $Scrib^{LOW}$, $KRAS^{High}$ $SCRIB\text{-}module^{Low}$, $KRAS^{High}$ $Polarity\text{-}module^{Low}$). Cox proportional-hazards models estimated hazard ratios (HR) for five-year time for each group. Groups with less than three patients were excluded for curve stability. Forest plots were generated using ggplot2. Groups with less than three patients were excluded for curve stability. Forest plots were generated using ggplot2. The packages used and the data availability statement is given in the main draft.
